# Geometric exclusion converts condensate size into a biochemical switch

**DOI:** 10.64898/2026.12.09.772621

**Authors:** Run-Wen Yao, Michael K. Rosen

## Abstract

Biomolecular condensates organize cellular biochemistry. Condensates span tens to thousands of nanometers, and growing evidence links their size to biochemical activity. But it remains unclear how function changes across nanometer to micrometer scales, and why. Here we show that geometric exclusion converts condensate size into a biochemical switch in surface-associated Nephrin–Nck–N-WASP actin-signaling condensates. In cells, increasing condensate size correlated with recruitment of signaling components and produced switch-like local F-actin assembly. To test whether condensate size directly controls actin signaling, we developed a templated reconstitution spanning an ∼100-fold size range at constant scaffold composition and Nck density. We found that increasing size drove switch-like increases in N-WASP recruitment and actin assembly. Single-molecule measurements traced the recruitment switch to a sharp increase in N-WASP binding frequency. Experiments and simulations support a mechanism in which an initial bound N-WASP molecule generates an effective exclusion zone, limiting simultaneous occupancy until condensates become sufficiently large relative to this exclusion scale. Lengthening the N-WASP tail increased its spatial sampling and shifted the recruitment switch to larger condensates, whereas increasing tail charge sharpened the switch. Together, we identify a finite-size regime in which geometric exclusion converts continuous changes in condensate size into switch-like biochemical outputs.

## Introduction

Biomolecular condensates are concentrated assemblies of proteins, nucleic acids, and other molecules that organize cellular biochemistry in space and time ^1–3^. Many studies have explained how molecular features such as valence, sequence grammar and conformational ensembles, as well as molecular interaction networks, specify condensate chemical properties and ultimately determine function ^4–8^. While this work has focused largely on chemical properties, condensates also vary widely in physical scale, spanning tens of nanometers to several micrometers across biological systems ^9, 10^. Size is often treated simply as a morphological readout of assembly state, although its active regulation by cells suggests that it may carry functional importance ^11–15^. Consistent with this possibility, recent studies suggest that assemblies at different scales can exhibit qualitatively different biochemical activities. Larger or more highly clustered assemblies can support greater activity, as observed for gephyrin-clustered glycine receptors and for phase-separated Nephrin–Nck–neural Wiskott–Aldrich syndrome protein (N-WASP) condensates relative to the smaller membrane assemblies surrounding them ^5, 16^. But greater size or stronger condensation is not invariably associated with greater activity: strengthening low-complexity-domain interactions or sequestering transcription factors into larger compartments can suppress transcription ^17^. Studies of higher-order transient structures further suggest that nanoscale, weakly associated assemblies are not simply smaller versions of bulk phase clusters, but can represent distinct, functional modes of membrane organization ^18, 19^. Together, these observations indicate that changes in assembly scale can accompany changes in biochemical state, but they largely compare discrete endpoints rather than quantitatively map how function changes across scales. Whether size itself determines biochemical activity, how that activity changes across intermediate scales, and what physical mechanism governs the change remain unknown.

This question becomes acute at the nanoscale. In bulk-like descriptions, a recruited client can often be approximated as a small solute sampling a much larger phase ^1, 2, 20, 21^. This view rests on an implicit separation of length scales, in which the dimensions of individual molecules are assumed to be extremely small relative to the environment that recruits them. However, access to condensed phases can also depend on local mesh size, internal organization, permeability, and the physical dimensions of the recruited species ^22, 23^. Such findings suggest that, at the nanoscale, molecular size and accessible space can become active constraints rather than negligible details. In this finite-size regime, recruitment becomes an occupancy problem as much as a partitioning problem: not only how strongly a client enters a condensate, but how much accessible space each bound client consumes. As condensates grow large relative to their clients, these constraints should diminish and recruitment should approach bulk-like partitioning behavior. Whether the crossover between these regimes is gradual or sharp has not been examined.

Actin signaling protein (ASP) condensates composed of Nephrin, Nck and N-WASP provide a tractable system to test this idea ^4, 5, 24, 25^. In this system, phosphorylated Nephrin recruits the adaptor protein Nck through SH2-phosphotyrosine interactions, which recruits N-WASP through SH3-proline-rich-motif interactions to activate actin-related protein 2/3 (Arp2/3) complex-mediated actin assembly (Figure 1A). This process is important for podocyte cytoskeletal organization and kidney filtration barrier function ^24, 26^. Multivalent Nephrin–Nck–N-WASP interactions drive ASP condensate formation ^4, 25^. On two-dimensional membranes, large ASP condensates exhibit longer N-WASP and Arp2/3 residence times and greater specific activity in assembling actin than the smaller assemblies in the surrounding membrane ^5, 27, 28^. These observations linked differences in assembly size to differences in signaling output, but compared only the small-assembly and large-condensate endpoints, leaving unresolved how function changes between them and why. ASP condensates therefore provide a reconstitutable signaling system with defined molecular inputs and a quantitative biochemical output in which the functional importance of size can be tested directly. However, in cells and conventional reconstitutions, condensate size is difficult to vary independently because it is coupled to composition, stoichiometry, and assembly history. Moreover, cellular ASP condensates often span only tens to hundreds of nanometers ^5, 24, 27^, approaching or falling below the diffraction limit of conventional fluorescence microscopy. Conventional imaging therefore cannot accurately resolve condensate size, making it difficult to relate size to N-WASP recruitment, dynamics, and actin assembly on the same individual condensates ^9^.

**Figure 1.**
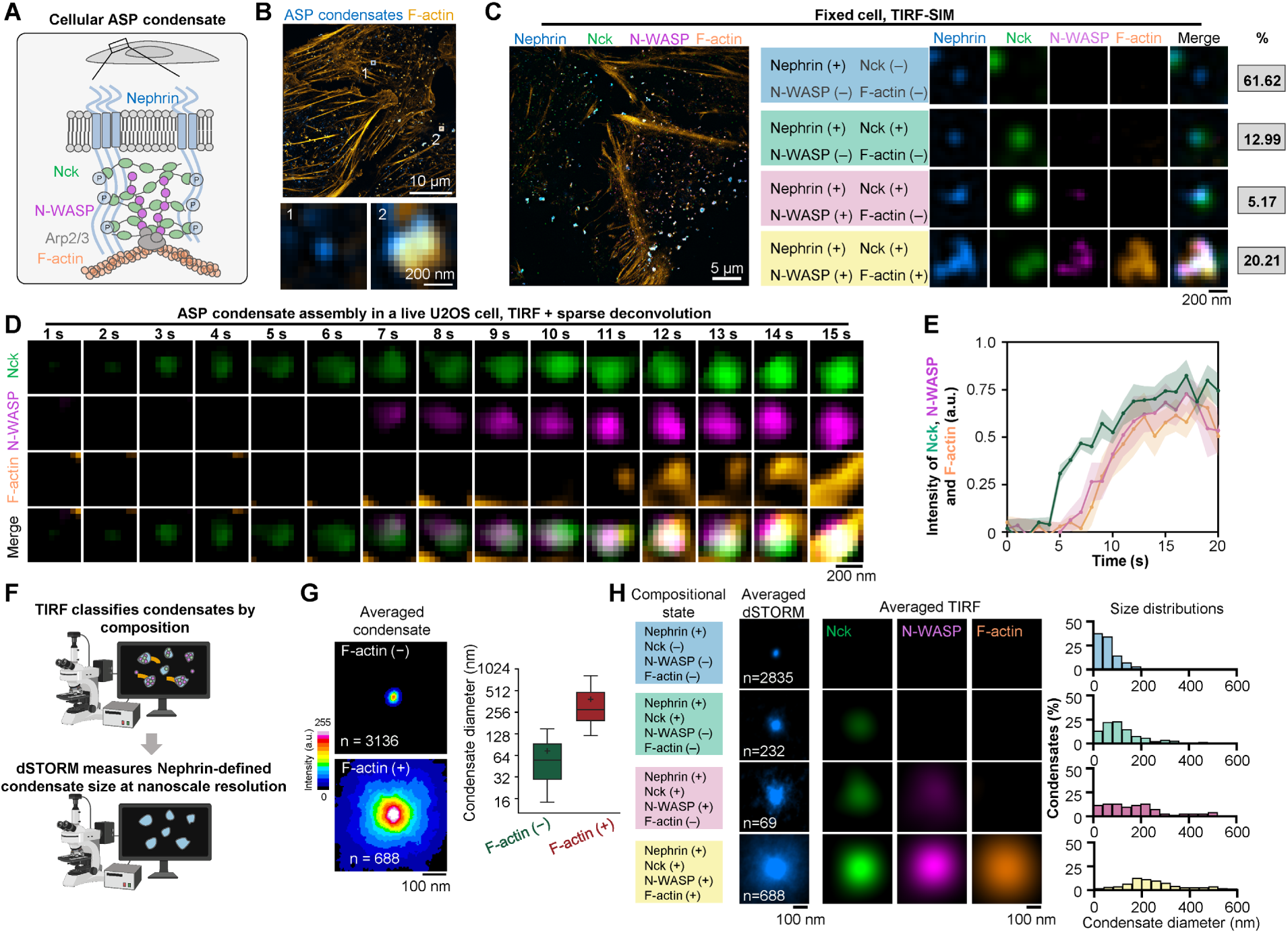
Cellular ASP condensate size correlates with assembly state. **(A)** Schematic of a cellular ASP condensate, in which clustered Nephrin recruits Nck and N-WASP to promote Arp2/3-dependent F-actin assembly. **(B)** Representative TIRF-SIM images of Nephrin-marked actin signaling protein (ASP) condensates in U2OS cells. Numbered regions are shown at higher magnification and illustrate F-actin-negative and F-actin-positive condensates. **(C)** Representative fixed-cell TIRF-SIM images showing distinct compositional states of cellular ASP condensates. Nephrin-positive condensates were classified according to the presence or absence of Nck, N-WASP, and F-actin. Percentages indicate the fraction of Nephrin-positive condensates in each state. **(D)** Representative live-cell TIRF time series of the same ASP condensate in cells expressing Nck-mNeonGreen, HaloTag-N-WASP and LifeAct-mScarlet3. Nck accumulation and condensate growth preceded N-WASP recruitment and F-actin assembly. **(E)** Mean normalized fluorescence intensities of Nck, N-WASP and F-actin across 10 live-cell ASP condensate assembly events. Nck accumulated progressively, whereas N-WASP recruitment and F-actin assembly showed delayed, switch-like increases. Shaded regions indicate SEM. **(F)** Workflow for correlative TIRF–dSTORM analysis of cellular ASP condensates. TIRF imaging was used to classify condensates by composition, and dSTORM of Nephrin was used to measure the size of the same condensates at nanoscale resolution. **(G)** Averaged dSTORM images of F-actin–negative and F-actin–positive condensates. n, number of condensates included in each average. Right, condensate-diameter distributions for the two classes. Boxes indicate the median and interquartile range; whiskers indicate the 10th and 90th percentiles, and crosses indicate means. **(H)** Classification and size quantification of cellular ASP condensates. Nephrin-positive condensates were grouped by the presence or absence of Nck, N-WASP, and F-actin. Averaged dSTORM images and averaged TIRF images are shown for each compositional state, together with the corresponding dSTORM-derived size distributions. n, number of condensates analyzed in each state. See also Figures S1 and S2 and Tables S2, S3, and S5.

To overcome these limitations, we first used multicolor super-resolution imaging and correlative dSTORM to examine the size, composition and actin association of ASP condensates in cells. We found that larger condensates were associated with progressive recruitment of Nck and N-WASP and with local F-actin enrichment. To determine whether size itself drives these changes, we developed a templated reconstitution in which condensate size could be varied while scaffold composition and Nck density remained constant. We found that increasing condensate size drove a switch-like transition in N-WASP recruitment and Arp2/3-dependent actin assembly. Single-molecule measurements traced this transition to N-WASP entry to the condensates rather than its residence time. Further experiments and a minimal physical model support a mechanism in which bound N-WASP limits subsequent recruitment through an effective exclusion zone. Changing the length and charge of the N-WASP tail tuned the size threshold or sharpness of this response, respectively. Together, these results show how geometric exclusion can convert continuous changes in condensate size into switch-like biochemical outputs.

## Results

### Cellular ASP condensates show correlations between size and function

We first asked whether ASP condensate size and actin-signaling output are coupled in cells. We induced ASP condensate formation in U2OS cells by antibody-mediated clustering of the Nephrin cytoplasmic tail ^5, 24, 27^ and imaged the resulting assemblies by total internal reflection fluorescence structured illumination microscopy (TIRF-SIM) 30 min after addition of the secondary crosslinking antibody (Figure S1A). These condensates form within minutes after crosslinking but remain dynamic, continuing to change in size, move along the membrane, and undergo endocytosis over this interval ^24, 27, 29, 30^. At 30 min, the resulting condensates spanned a broad range of sizes and had recruited Nck and N-WASP to promote local F-actin assembly (Figure S1B), consistent with previous reconstitution and cellular studies ^4, 5, 24, 25^. TIRF-SIM revealed two condensate populations (Figure S2A, see STAR Methods): F-actin–positive [actin (+)] condensates with strong local F-actin signal, and F-actin–negative [actin (–)] condensates with little or no detectable F-actin (Figure 1B). The same two classes were recovered across different F-actin reporters, Nephrin labels, channel assignments, and imaging workflows, arguing that the classification did not arise from a particular probe, color combination, or reconstruction method (Figures S2B-E). Thus, ASP condensates formed under the same induction conditions differed markedly in their association with F-actin.

The actin negative population was compositionally heterogeneous. To resolve the compositional states underlying this binary classification, we performed four-color TIRF-SIM imaging of Nephrin, Nck, N-WASP, and F-actin in fixed cells at the same 30-min time point. ASP condensates resolved into four types: Nephrin alone; Nephrin with Nck but no detectable N-WASP or F-actin; Nephrin with Nck and N-WASP but no detectable F-actin; and condensates containing all four components (Figure 1C). The two Nck-containing, actin-negative states were less abundant than the Nephrin-only and fully actin-positive states, suggesting that they may represent intermediate assembly states. To determine whether these states reflect a temporal progression, we followed individual ASP condensates during assembly in living cells. Nck-positive condensates formed and visibly enlarged before N-WASP recruitment, which increased sharply after a delay and was followed by F-actin assembly (Figure 1D). Averaging ten assembly events revealed the same sequence: Nck accumulated progressively, whereas N-WASP recruitment and F-actin assembly showed delayed, switch-like increases (Figure 1E). Together, these observations indicate that ASP condensate assembly proceeds through temporally ordered states, with condensate growth accompanying switch-like recruitment of N-WASP and assembly of F-actin.

Because live-cell TIRF imaging does not resolve condensate size at the nanoscale, we next asked whether these assembly states were associated with condensate size using correlative direct stochastic optical reconstruction microscopy (dSTORM). We classified condensates by multicolor TIRF imaging and then measured the size of the same condensates by dSTORM of the CF647-conjugated secondary crosslinking antibody, which marked the spatial distribution of clustered Nephrin (Figure 1F). For the binary actin classification, actin (+) condensates were larger than actin (–) condensates (median diameter ∼276 nm versus ∼55 nm; Figure 1G). Applying this correlative analysis to all four compositional classes further revealed a progressive association between condensate size and assembly state. Nephrin-only condensates were smallest, those bearing Nck and N-WASP were larger, and actin (+) condensates were largest (Figure 1H). Thus, live-cell and super-resolution measurements together link condensate growth and size to switch-like recruitment of N-WASP and F-actin assembly in cells. These observations left unresolved whether condensate size merely reflected progression toward more complete assembly or instead directly determined functional state. Because size, composition, and assembly state co-vary in cells, we sought a system in which size could be changed while Nck chemistry and density were held constant.

### Templated Nck condensates decouple scaffold size from composition

To experimentally decouple condensate size from composition and Nck density, we turned to a templated biochemical reconstitution strategy (Figure 2A). Our approach is based on a binary two-dimensional protein array platform whose two soluble components co-assemble into ordered hexagonal lattices and can be functionalized to display ligands at high local density ^31^. We coupled Nck to one array component through the SpyTag-SpyCatcher system. The two components were then assembled, and the resulting assemblies were immobilized on PF127-passivated glass through biotin–NeutrAvidin anchors ^32^ (Figure S3A).

**Figure 2.**
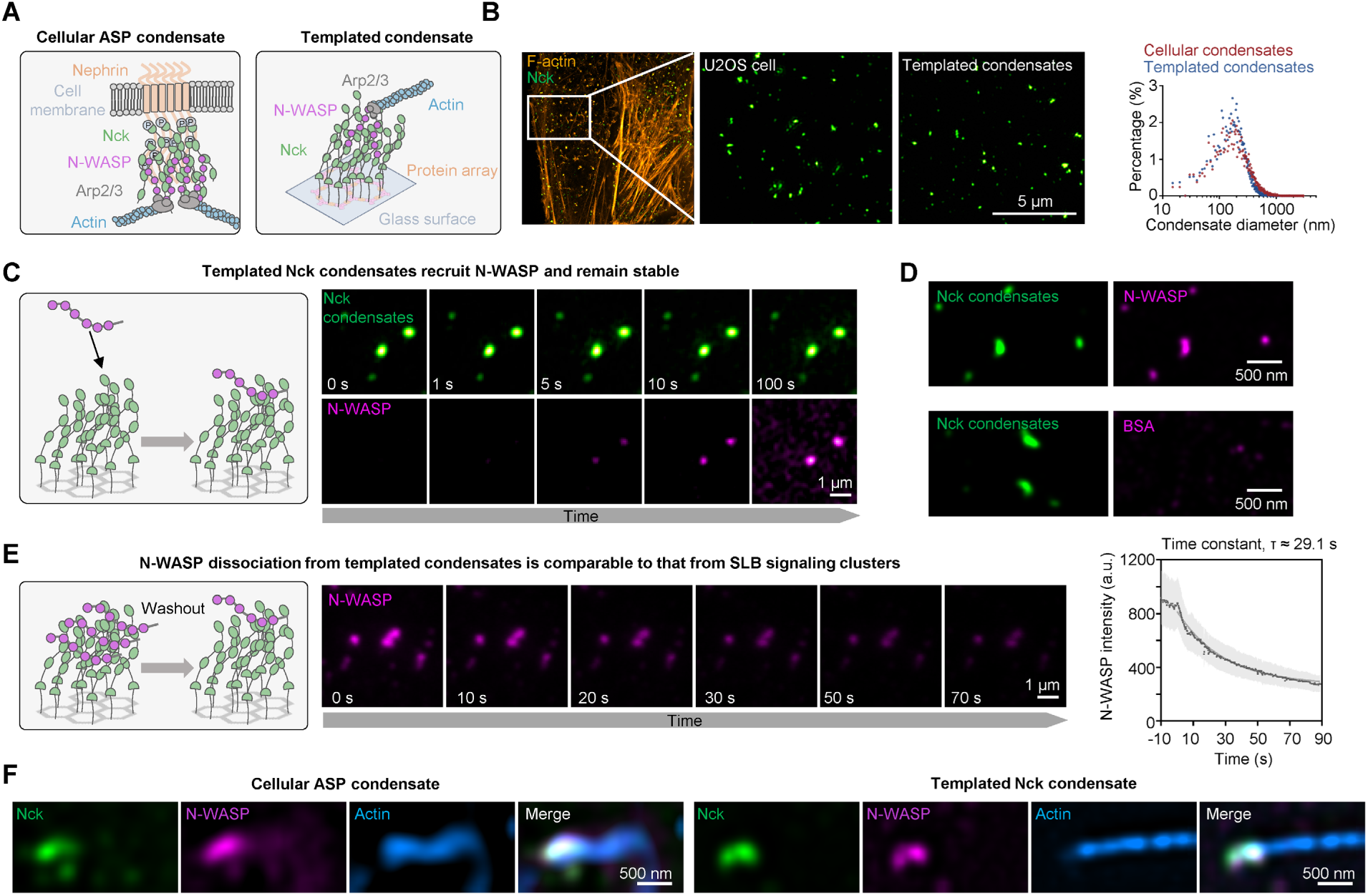
Templated Nck condensates preserve N-WASP recruitment and actin assembly. **(A)** Schematic comparison of cellular ASP condensates and templated Nck condensates. Templated condensates replace the Nephrin membrane scaffold with a surface-immobilized protein array displaying Nck while preserving N-WASP recruitment and Arp2/3-dependent actin assembly. **(B)** Comparison of cellular ASP condensates and templated Nck condensates. Left, representative images illustrating their morphology. Right, condensate-size distributions from 16,644 cellular condensates and 11,405 templated condensates, using 5-nm bins. **(C)** Time-lapse TIRF images showing N-WASP recruitment to pre-formed templated Nck condensates after flow-in of 100 nM N-WASP. N-WASP accumulated on templated Nck condensates, whereas the underlying Nck condensates remained stable in size and morphology during recruitment. **(D)** Specificity control comparing N-WASP and BSA recruitment to templated Nck condensates. Representative correlative TIRF single-molecule localization reconstruction images show templated Nck condensates after 10 min incubation with 100 nM N-WASP or BSA containing 1% Cy3B-labeled protein. N-WASP was enriched on templated Nck condensates, whereas BSA showed little detectable enrichment. **(E)** Dissociation of condensate-associated N-WASP after washout. Left, schematic and representative TIRF images of Cy3B–N-WASP on templated Nck condensates at the indicated times after exchange into N-WASP-free buffer. Right, mean N-WASP fluorescence intensity within condensate ROIs during washout. Shading indicates SD, and the solid line shows a single-exponential decay fit, yielding a decay time constant of 29.05 s. **(F)** Representative fluorescence images comparing cellular ASP condensates and templated Nck condensates. In both systems, Nck and N-WASP colocalized at condensates associated with local F-actin assembly. See also Figure S3 and Tables S1, S4, and S5.

This approach yielded “templated” Nck condensates with a wide range of sizes that overlapped those observed in cells (Figure 2B, Figures S3A-C and STAR Methods). These condensates resembled cellular ASP condensates in morphology and displayed Nck at a high, design-predicted areal (two-dimensional) density, comparable to previous estimates for tightly packed Nck assemblies in cells and on biochemically reconstituted Nephrin-based condensates on membranes ^27, 31^ (Figure 2B and STAR Methods). Templated Nck condensates rapidly and specifically recruited BPVCA, an Nck-binding and Arp2/3-activating N-WASP fragment containing the basic, PRM, and VCA regions of the protein (hereafter N-WASP) ^5^ (Figure 2C). BSA showed little association, confirming the specificity of N-WASP recruitment (Figure 2D). Following washout, condensate-associated N-WASP fluorescence decayed with a time constant of approximately 29 s, comparable to the approximately 30 s N-WASP residence time previously reported for Nephrin–Nck–N-WASP condensates on supported lipid bilayers ^5^ (Figure 2E). Templated Nck condensates also supported Arp2/3-dependent F-actin assembly (Figure 2F).

Unlike conventional Nephrin-Nck-N-WASP reconstitutions on membranes, in which Nck and N-WASP assemble from solution and condensate size changes with protein concentration and over time, the templated Nck condensates were formed before N-WASP was introduced and their size was fixed by the underlying protein array (Figure S3A and STAR Methods). That is, following immobilization and washing, N-WASP recruitment and actin assembly proceeded in the absence of soluble Nck or array-forming components, preventing further condensate growth. Consistent with this design, condensate size, morphology, and local Nck density remained unchanged over time, through buffer exchange, and upon addition of N-WASP, with minimal Nck redistribution or exchange (Figures 2C, 2E, and S3D-G). Thus, the templated Nck condensates preserved the core dynamic properties and biochemical outputs of the ASP condensate system while allowing size to be treated as a fixed experimental input rather than a changing consequence of Nck–N-WASP assembly.

### Condensate size switches N-WASP recruitment and actin assembly

We then asked whether size affects N-WASP recruitment and actin output. Because the anchored condensates remained stationary during sequential imaging and buffer exchanges, we could develop a correlative imaging workflow in which each Nck condensate was first mapped by dSTORM at nanoscale resolution and subsequent N-WASP or F-actin single-molecule measurements were registered to the same assembly (Figure 3A, Figure S4 and STAR Methods). This allowed condensate dimensions, N-WASP recruitment, F-actin assembly, and time-resolved N-WASP binding dynamics to be quantified on the same individual condensates with single-molecule sensitivity. Previous reconstitutions on supported lipid bilayers showed that condensate-associated actin fluorescence reached a plateau within approximately 2 min after polymerization was initiated ^5^. We therefore acquired N-WASP and F-actin single-molecule localization data 10 min after addition of the corresponding reaction components, when actin assembly was well established and N-WASP recruitment had stabilized. Images reconstructed from these localizations showed robust N-WASP and F-actin accumulation on larger condensates, whereas smaller condensates showed sparse and variable N-WASP localizations and little or no detectable F-actin (Figure 3B). When condensates were grouped by dSTORM-measured condensate size, averaged localization images revealed a sharp transition in N-WASP and F-actin accumulation over a narrow size range (Figure 3C). The mean localization counts of N-WASP and F-actin per condensate within each size bin showed the same switch-like dependence (Figures 3D and 3E). Thus, condensate size acted as a switch for N-WASP accumulation and Arp2/3-dependent actin assembly.

**Figure 3.**
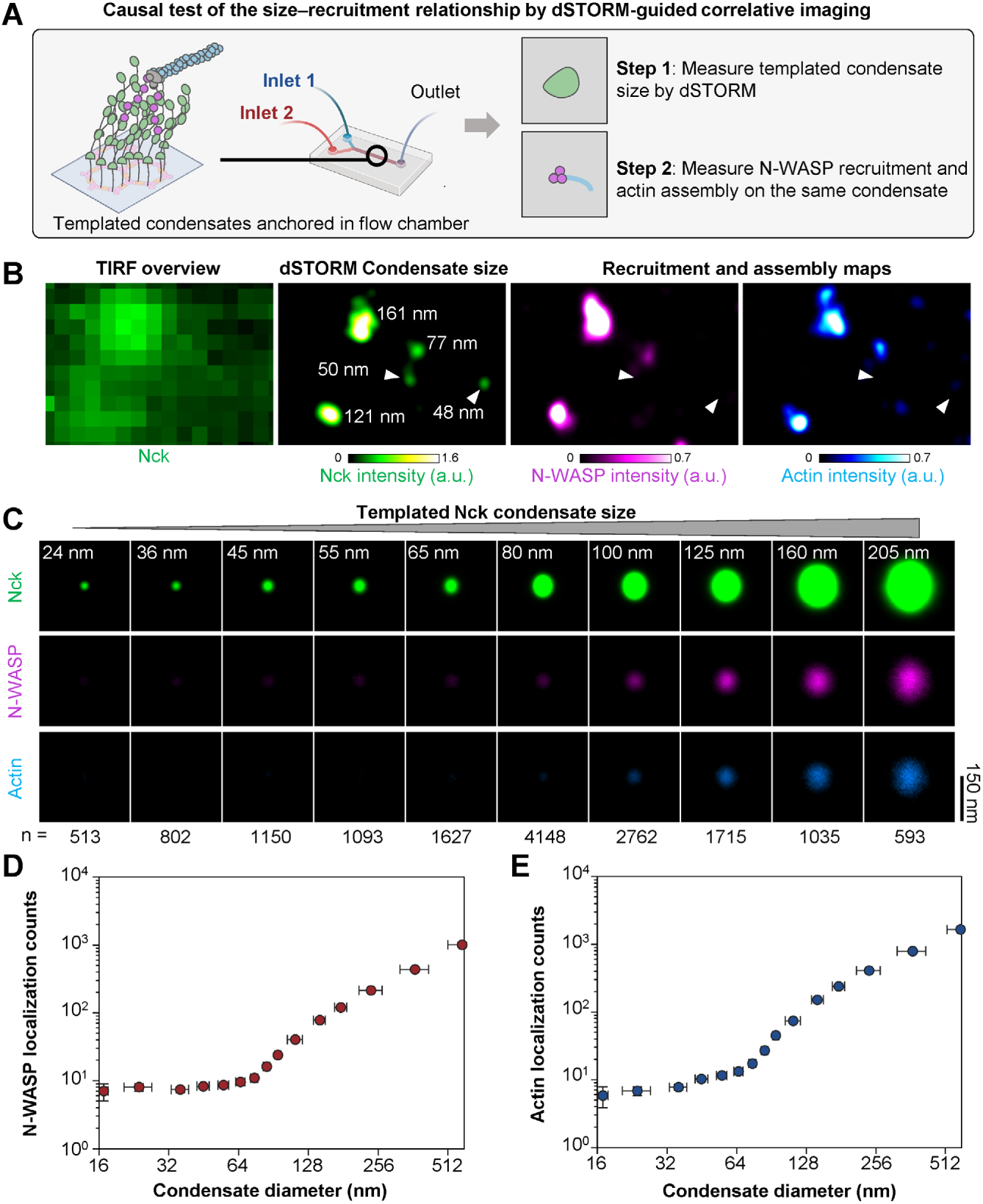
Condensate size drives a switch in N-WASP recruitment and actin assembly. **(A)** Schematic of the dSTORM-guided correlative imaging workflow used to test the size–recruitment relationship. Templated Nck condensates were preassembled before N-WASP addition, allowing condensate size to be treated as a fixed experimental input. Each condensate was first measured by dSTORM, after which N-WASP recruitment and F-actin assembly were quantified on the same condensate. **(B)** Representative correlative measurements showing nanoscale size determination together with N-WASP recruitment and actin assembly on individual templated Nck condensates. Arrowheads indicate small condensates with minimal N-WASP and actin signals. For (B)–(E), 100 nM N-WASP (1% Cy3B labeled), 6 nM Arp2/3 complex, 18 nM CapZ, and 1 μM G-actin (5% HiLyte Fluor 488 labeled) were used. **(C)** Averaged correlative images of templated Nck condensates grouped by dSTORM-measured condensate size. Numbers above the Nck images indicate the mean condensate diameter for each bin; n indicates number of condensates included in each average. **(D and E)** The total numbers of N-WASP (D) and F-actin (E) localization counts per condensate as a function of condensate diameter, plotted on log–log axes. Data points indicate means; horizontal error bars indicate SD, and vertical error bars indicate 95% confidence intervals. See also Figure S4 and Tables S4 and S5.

### N-WASP binding frequency, not dwell time, encodes the size switch

We next sought to determine which kinetic step carries the size-dependent switch in N-WASP accumulation. The switch could reflect a change in how long N-WASP remains bound to the condensate (dwell time), how often it successfully enters the bound state, or both (Figure 4A). Single-molecule tracking in condensates at equilibrium showed that N-WASP dwell time (τ) increased gradually with condensate size and remained smooth across the narrow size range where equilibrium accumulation switched (Figures 4B and 4C and Figures 3D and 3E). In contrast, monitoring single-molecule binding events revealed that binding frequency (λ) remained low on small condensates and rose sharply over the same size range in which N-WASP accumulation and actin assembly increased (Figures 4D and 4E and Figures 3C-E). The same size-dependent increase in binding frequency was observed when N-WASP binding was measured before dSTORM-based condensate sizing (Figures S5A and S5B). Consistently, during N-WASP flow-in, the initial rate of N-WASP recruitment at condensates remained low for small condensates and increased sharply with condensate size (Figures S5C-E).

**Figure 4.**
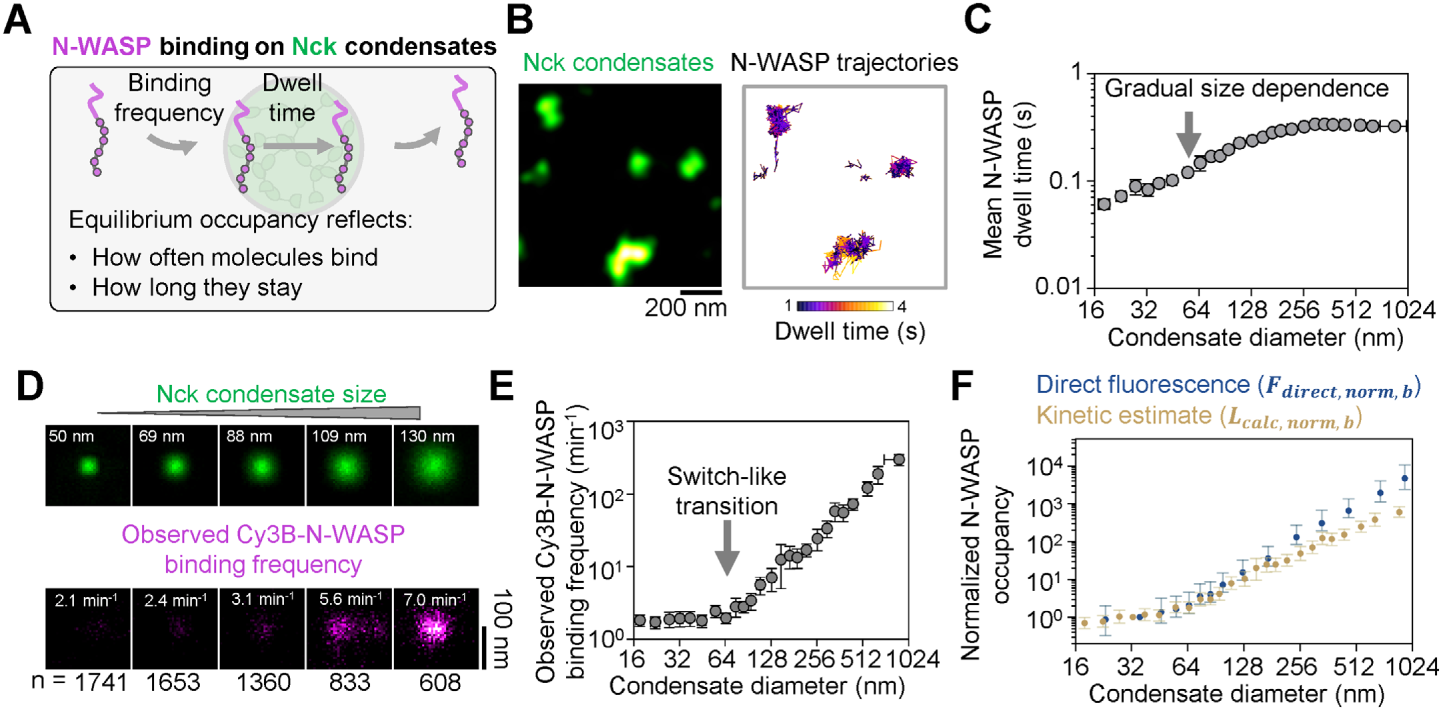
N-WASP binding frequency, not dwell time, encodes the size-dependent recruitment switch. **(A)** Schematic illustrating that equilibrium N-WASP occupancy can be decomposed into how often molecules bind and how long they remain bound. **(B)** Left, representative dSTORM image of templated Nck condensates. Right, representative single-molecule trajectories of N-WASP on condensates of different sizes after N-WASP binding had equilibrated. Trajectory colors indicate apparent dwell time. **(C)** Mean N-WASP dwell time as a function of condensate size, measured by single-molecule tracking of N-WASP on templated Nck condensates at 100 nM total N-WASP containing 1% Cy3B-labeled tracer. Data points indicate means of condensate-level mean dwell times; horizontal error bars indicate SD of condensate diameter, and vertical error bars indicate 95% confidence intervals obtained by condensate-level bootstrap resampling. **(D)** Averaged spatial maps of observed Cy3B-N-WASP binding events on templated Nck condensates grouped by size. Measurements were performed after equilibration at 100 nM total N-WASP containing 1% Cy3B-labeled tracer. Numbers above the Nck images indicate the mean condensate diameter for each bin; numbers on the N-WASP maps indicate the corresponding observed binding frequency; n, number of condensates included in each average. **(E)** Observed Cy3B–N-WASP binding frequency as a function of condensate diameter after equilibration. Binding frequency remained low on small condensates and increased sharply over the size range of the equilibrium recruitment switch. Data points indicate means; error bars on the x axis indicate SD and on the y axis indicate 95% confidence intervals. **(F)** Comparison of fluorescence-based measurement of equilibrium N-WASP amount associated with condensates (*F_direct_*_,*norm*,*b*_, blue) and kinetic estimates of equilibrium N-WASP occupancy (*L_calc_*_,*norm*,*b*_, yellow). Each measurement was normalized to its respective reference bin centered at approximately 32 nm. Error bars indicate 95% confidence intervals. See Figure S6, STAR Methods and Supplemental discussion for details. See also Figures S5 and S6 and Tables S4 and S5.

We then asked whether the measured binding frequency and dwell time were together sufficient to explain the switch-like pattern. For a macroscopic system under steady-state conditions, average occupancy depends on entry frequency and residence time ^33, 34^, analogous to the product of association-event frequency and complex lifetime in a simple macromolecular binding system (Supplemental discussion). We therefore asked whether the product of the observed binding frequency and dwell-time measurement captured the size dependence of N-WASP occupancy and compared it with an independent fluorescence-based measure of N-WASP occupancy—the total equilibrium N-WASP fluorescence within each condensate (Figure S6A, STAR Methods and Supplemental discussion). The two measurements showed similar size-dependent profiles despite their different units and absolute scale (Figures S6B-D). After each measurement was normalized to its value in the 32-nm condensate bin, the two curves closely matched through the transition but diverged at the largest condensate sizes, where the kinetic estimate increased less than the direct fluorescence measurement (Figure 4F). This deviation could reflect limitations of the single-molecule measurements of N-WASP that become more pronounced on larger condensates: their higher occupancy increases emitter overlap and can lead to undercounting of binding events ^35^, and their longer dwell times are more susceptible to truncation by photobleaching and finite acquisition length ^36^. Together, these measurements ascribe the switch primarily to how often N-WASP entered the bound state, rather than how long it remained bound.

### Geometric exclusion limits multi-N-WASP occupancy on nanoscale condensates

We next sought to understand why N-WASP binding frequency shows a sharp switch as condensate size increases. We considered four possible mechanisms. First, larger condensates might display Nck at higher local density, creating a disproportionate increase in available N-WASP binding sites and favoring recruitment. Second, the boundary-to-area ratio of templated condensates decreases with increasing size, which could make N-WASP kinetics sensitive to edge-associated binding as size changes. Third, pre-bound N-WASP molecules might promote additional recruitment, creating (size-dependent) positive feedback, as observed to underlie other biological switches ^37^. Fourth, and oppositely, initially bound N-WASP molecules might inhibit subsequent recruitment.

We next evaluated these alternatives. First, because templated condensates grew by incorporating additional copies of the same repeating protein array unit, local Nck density remained largely constant as condensate area increased (Figure 3C and Figure S3) ^31^. Total Nck abundance therefore increased continuously with condensate area rather than abruptly at the transition. Moreover, an isolated minimal hexagonal particle can display up to 24 Nck molecules ^31^, and small condensates supported sparse N-WASP binding events (Figures 4D and 4E), indicating that accessible Nck sites were already present below the transition. Thus, neither a size-dependent increase in Nck density nor the gradual increase in total Nck site number could explain the prolonged suppression of N-WASP binding followed by its sharp increase over a narrow size range. Second, radius-normalized maps of the initial positions of detected N-WASP binding events showed similar spatial distributions on small and large condensates (Figures S7A and S7B and STAR Methods), arguing against the second model. The third model was physically plausible because N-WASP contains both a highly basic region and a highly acidic VCA tail, which could in principle support electrostatic interactions between bound and incoming molecules ^38, 39^. However, a PVCA client, which lacks the basic region but retains the VCA tail, retained switch-like, size-dependent binding frequency (Figure S7C), indicating that the basic region was not required for the switch. Further, if soluble N-WASP participated directly in a concentration-dependent positive-feedback loop, increasing its concentration could shift the condensate-size threshold to lower values. To test this possibility, we varied the soluble N-WASP concentration. Higher concentrations increased binding frequencies across condensate sizes but did not detectably shift the transition size (Figure S7D). Together, these observations argued against a basic-region-dependent electrostatic feedback mechanism and provided no evidence that simple concentration-dependent amplification generated the switch.

In considering the fourth mechanism, we noted that our earlier single-molecule measurements showed that small condensates were not completely inaccessible to N-WASP, but supported only sparse binding events (Figures 3C-E and Figures 4D and 4E). To determine whether these encounters led to sustained recruitment, we monitored N-WASP fluorescence during introduction of 100 nM fully Cy3B-labeled N-WASP into chambers containing templated Nck condensates. Because all N-WASP molecules were fluorescently labeled, this assay reported total N-WASP accumulation rather than sparse tracer-binding events. Small condensates exhibited only transient N-WASP fluorescence, whereas larger condensates showed robust, sustained accumulation (Figure S7E). This behavior suggested a limitation after initial arrival. If this failure of accumulation results from inhibition by initially bound N-WASP, small condensates should frequently contain only one N-WASP molecule, whereas simultaneous occupancy of multiple molecules should emerge over the same size range as the binding-frequency switch. To test this prediction, we mixed equal amounts of Cy3B- and Atto488-labeled N-WASP and scored N-WASP-positive condensates for detection of both colors in the same frame (Figure 5A, STAR Methods and Supplemental discussion). Dual-color co-detection was rare on small condensates but increased sharply across the recruitment transition (Figures 5B and 5C), supporting the predicted shift from predominantly single-molecule occupancy on small condensates to simultaneous multi-N-WASP occupancy on larger condensates.

**Figure 5.**
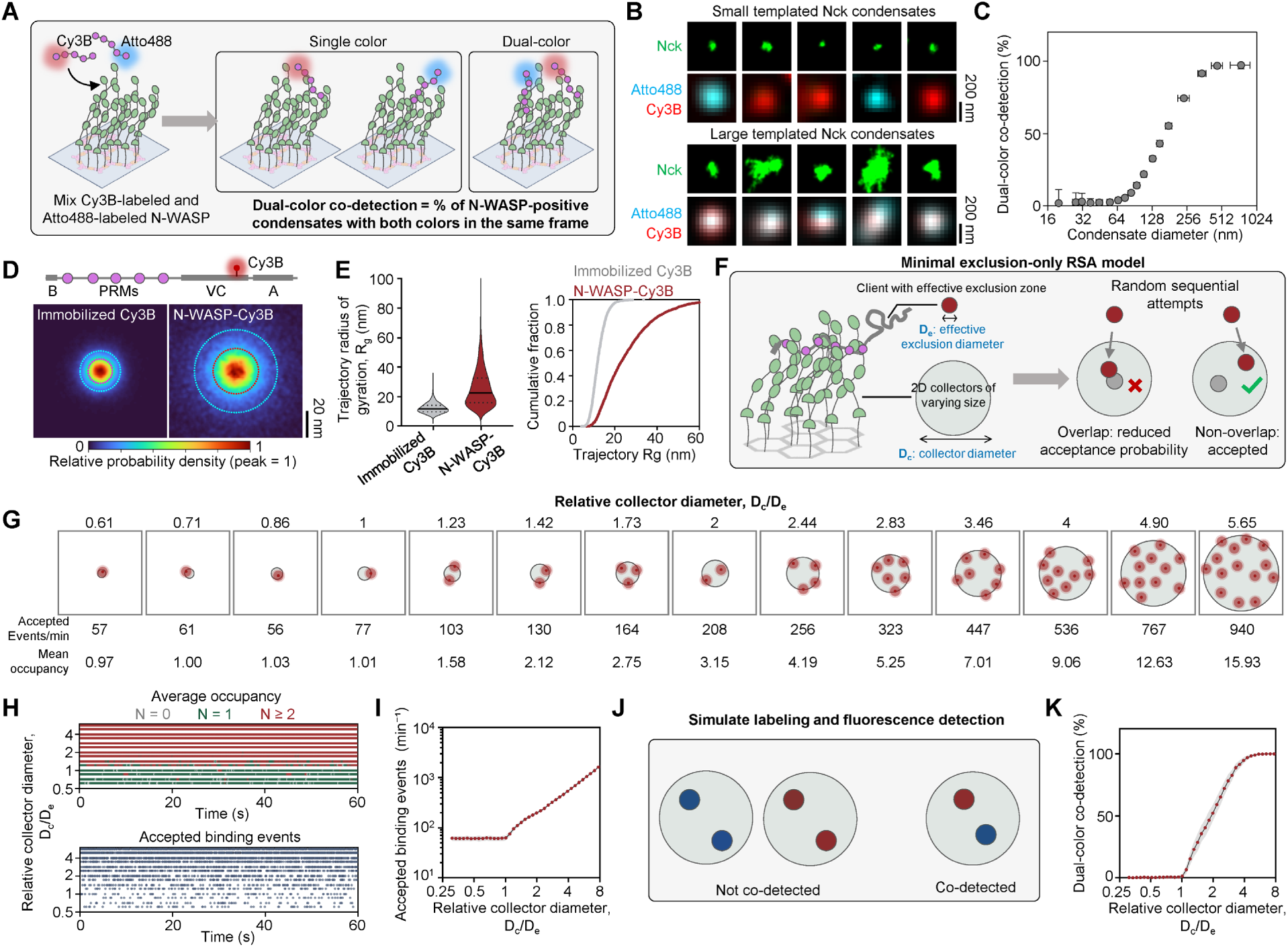
Geometric exclusion limits multi-N-WASP occupancy on nanoscale condensates. **(A)** Schematic of the dual-color co-detection assay. Equal concentrations of separately prepared Cy3B- and Atto488-labeled N-WASP were mixed at a total N-WASP concentration of 100 nM. Each preparation was approximately 70% labeled. A condensate observation was classified as single-color when N-WASP was detected in only one channel and as dual-color when both N-WASP colors were detected on the same condensate in the same frame. See STAR Methods and Supplemental discussion for details. **(B)** Representative same-frame images of small and large templated Nck condensates showing Cy3B-labeled and Atto488-labeled N-WASP. Each column shows one condensate observation. **(C)** Dual-color co-detection as a function of condensate diameter. Dual-color co-detection was calculated as the percentage of N-WASP-positive condensate observations in which both Cy3B- and Atto488-labeled N-WASP were detected in the same frame. Error bars indicate 95% confidence intervals. **(D)** Ensemble localization-probability maps for immobilized Cy3B and condensate-bound Cy3B-labeled N-WASP (BPVCA), generated by centering and pooling single-molecule trajectories. Immobilized Cy3B provides a reference for localization uncertainty. Red and cyan circles enclose 50% and 80% of the averaged localization probability, respectively. Pseudocolor indicates relative localization probability density normalized to a peak value of one. **(E)** Trajectory radius of gyration (R_g_) for immobilized Cy3B and condensate-bound Cy3B–N-WASP. For each trajectory, R_g_ was calculated as the root-mean-square distance of its localizations from the trajectory centroid. More than 3000 trajectories were analyzed per condition. Left, distributions of trajectory R_g_; violins indicate the distribution, with median and interquartile range shown. Right, cumulative distributions of the same data. **(F)** Schematic of the minimal dynamic random sequential adsorption (RSA) model. Nck condensates were represented as finite two-dimensional circular collectors with diameter D_c_, and each bound N-WASP molecule was represented as a soft exclusion zone with effective diameter D_e_. Binding attempts that overlapped an existing exclusion zone incurred an insertion penalty, whereas non-overlapping attempts were accepted. Bound clients could diffuse laterally and dissociate. See STAR Methods and Figure S8 for details. **(G)** Representative steady-state configurations from RSA simulations across increasing relative collector diameters D_c_/D_e_. Values below indicate the mean accepted binding frequency, and mean time-averaged occupancy during the 60-s measurement window. **(H)** Occupancy states and accepted binding events during the 60-s measurement window for collectors spanning a range of D_c_/D_e_. Top, occupancy state, with gray, green, and red indicating zero, one, and two or more bound clients, respectively. Bottom, times of accepted binding events. **(I)** RSA-simulated accepted binding frequency as a function of relative collector diameter, D_c_/D_e_. Data indicate means ± SD from 100 independent simulations per relative collector diameter. **(J)** Schematic of the microscope-like dual-color readout. Bound clients were assigned to two fluorophore populations, and a frame was scored as co-detected only when both colors were detected on the same collector. Single-color observations can contain one or multiple clients of the same detectable color. See STAR Methods and Figures S9E and S9F for labeling and detection parameters. **(K)** Microscope-like dual-color co-detection calculated from the simulated occupancy after incorporating two fluorophore colors and 70% labeling efficiency. Data indicate means ± SD from 100 independent simulations per relative collector diameter. See STAR Methods and Figures S9E and S9F for details. See also Figures S7–S9 and Tables S4–S6.

What limits the ability of small condensates to accommodate more than one N-WASP molecule? Condensate access and partitioning can be influenced by molecular size and microstructure ^22, 23^, raising the possibility that a bound N-WASP molecule reduces access by subsequent molecules within a finite region of the condensate surface. We therefore tracked individual Cy3B-labeled N-WASP molecules bound to templated Nck condensates and quantified lateral spatial sampling. Bound N-WASP produced a substantially broader localization-probability distribution and a larger trajectory radius of gyration than an immobilized Cy3B control (Figures 5D and 5E). This large range represents a time-averaged spatial scale rather than a static molecular diameter, consistent with the disordered nature of N-WASP and the weak, dynamic interactions between individual Nck SH3 domains and N-WASP proline-rich motifs ^40–42^ (Supplemental discussion). Together with the size-dependent onset of detectable multi-molecule occupancy (Figures 5A-C), these observations motivated a geometric model in which bound N-WASP generates a local zone that excludes subsequent binding. In this model, multi-molecule occupancy and binding frequency should depend on condensate size relative to the effective exclusion scale.

We simulated such a system using a minimal random sequential adsorption (RSA) model, which describes surface adsorption limited by excluded area ^43–45^. Condensates were represented as two-dimensional collectors, and bound N-WASP molecules as soft exclusion zones that could diffuse and unbind, with no positive feedback or explicit size-dependent change in Nck binding affinity (Figure 5F, Figure S8A and STAR Methods). Collector size relative to the client-exclusion scale was expressed by the dimensionless ratio D_c_/D_e_, where D_c_ is the collector diameter and D_e_ is the effective client-exclusion diameter. The model reproduced the central experimental behavior: collectors that were small relative to the exclusion scale were largely restricted to zero- or single-occupancy states. As D_c_/D_e_ increased, simultaneous multi-client occupancy and accepted binding frequency rose sharply (Figures 5G-I and Figures S8B-D).

The simulation also captured key experimental perturbations and readouts. Increasing the arrival rate raised accepted binding frequencies and made the transition more pronounced without substantially shifting its position, consistent with the experimental N-WASP concentration titration (Figure S9A and Figure S7D). Varying boundary width or edge-unbinding strength had only modest effects on the simulated transition, consistent with the absence of pronounced edge enrichment in the initial positions of experimental N-WASP binding events (Figure S9A and Figures S7A and S7B). The transition was also qualitatively preserved when the continuous collector was replaced by finite, mobile Nck molecules (Figures S9B-D). Converting the simulated occupancy into a microscope-like dual-color readout reproduced the observed size dependence of dual-color co-detection (Figure 5J and 5K, Figures S9E and S9F, STAR Methods and Supplemental discussion). Thus, finite collector size and local client exclusion were sufficient to generate the size dependence of multi-molecule occupancy and binding frequency, without invoking positive feedback or a size-dependent change in Nck binding affinity.

### Client tail length and charge tune distinct features of the recruitment switch

If local exclusion sets the switch, altering the exclusion generated by a bound client should alter the size-dependent response. The N-WASP construct used here contains a proline-rich Nck-binding region predicted to be intrinsically disordered and a highly negatively charged C-terminal VCA tail that is conformationally heterogeneous and largely disordered in isolation, but adopts helical structure upon binding its partners ^25, 39, 40^ (Figures S10A and S10B). These architectural features could influence the spatial range sampled by bound N-WASP or the energetic cost of accommodating another molecule nearby (Figure 6A). To test whether client architecture could thereby tune the switch, we held PRM-mediated Nck binding constant and generated a panel of N-WASP-derived clients that differed in the number and composition of their C-terminal elements (Figure 6B and Figure S10C).

**Figure 6.**
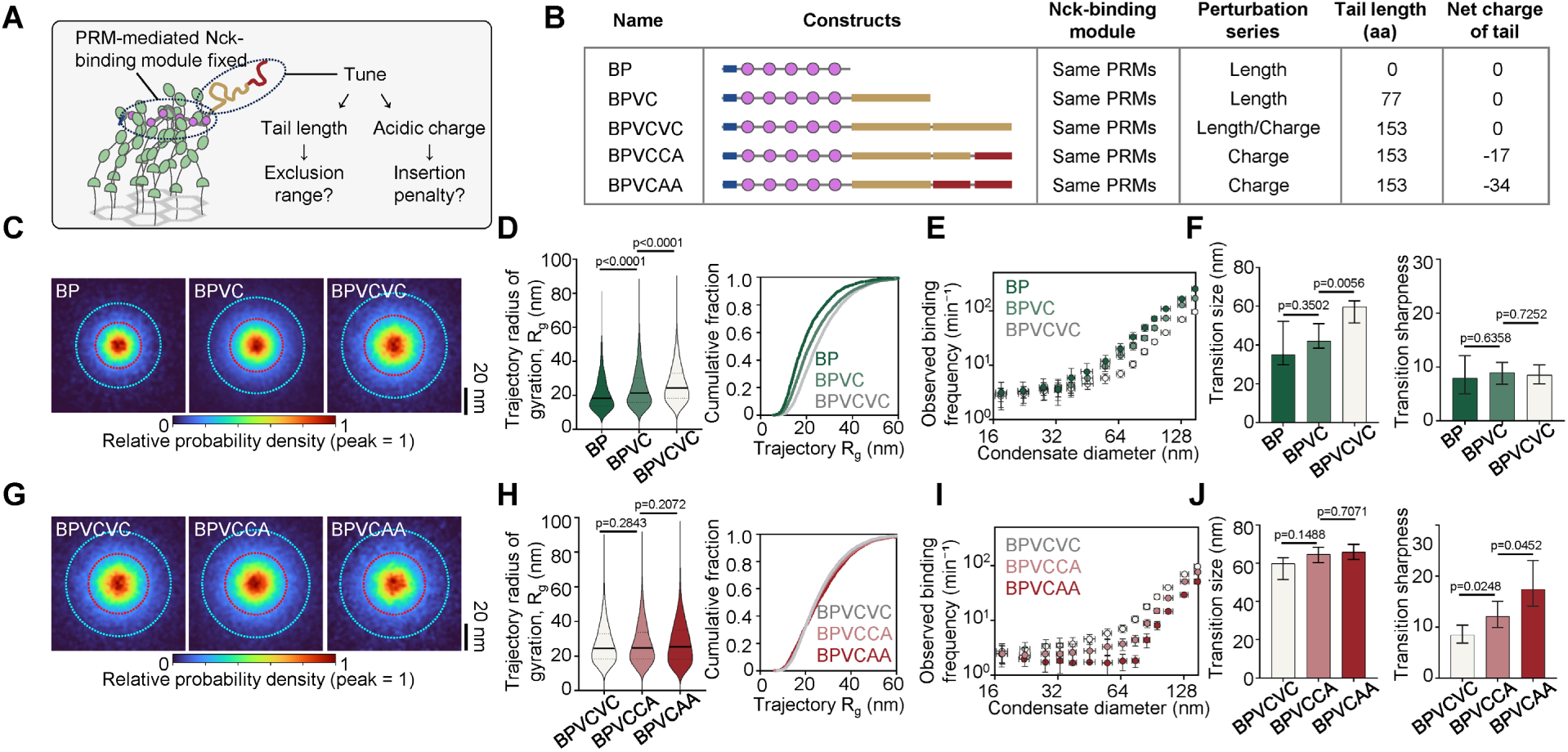
Client tail length and charge differentially tune switch position and sharpness. **(A)** Schematic of the N-WASP-derived client-design strategy. The PRM-mediated Nck-binding module was held constant, whereas the C-terminal tail was altered to vary either tail length or acidic charge. **(B)** N-WASP-derived client variants used to perturb tail length or acidic charge. BP, BPVC, and BPVCVC form the tail-length series, whereas BPVCVC, BPVCCA, and BPVCAA form the acidic-charge series. All constructs contain the same PRM-mediated Nck-binding module. Tail length and net tail charge are indicated. BPVCVC was common to both series, and the same BPVCVC dataset is therefore shown in both sets of analyses in (C)–(J). **(C and G)** Ensemble localization-probability maps for the tail-length series (C) and acidic-charge series (G), generated by centering and pooling single-molecule trajectories measured on templated Nck condensates. Red and cyan circles enclose 50% and 80% of the averaged localization probability, respectively. Pseudocolor indicates relative localization probability density normalized to a peak value of one. **(D and H)** Trajectory radius of gyration (R_g_) for the tail-length series (D) and acidic-charge series (H). For each trajectory, R_g_ was calculated as the root-mean-square distance of its localizations from the trajectory centroid. Left, distributions of trajectory R_g_; violins indicate the distribution, with median and interquartile range shown. Right, cumulative distributions of the same data. More than 1800 trajectories were analyzed per condition. P values of two-sided Mann-Whitney test for the indicated comparisons are shown. **(E and I)** Observed binding frequency per condensate as a function of condensate diameter for the tail-length series (E) and acidic-charge series (I). Increasing tail length shifted the binding-frequency transition to larger condensate sizes, whereas increasing acidic charge sharpened the transition with little change in transition size. Data points indicate bin means; horizontal error bars indicate SD of condensate diameter, and vertical error bars indicate 95% confidence intervals. **(F and J)** Transition size and transition sharpness obtained from the binding-frequency curves in (E) for the tail-length series (F) and in (I) for the acidic-charge series (J). Tail length primarily shifted transition size with little change in sharpness, whereas acidic charge primarily increased sharpness with little change in transition size. Bars indicate fitted parameter estimates; error bars indicate 95% confidence intervals obtained by parametric bootstrap. P values of two-sided centered parametric-bootstrap test for the indicated comparisons are shown. See STAR Methods for fitting and bootstrap procedures. See also Figure S10 and Tables S1, S4, and S5.

We first compared BP, BPVC, and BPVCVC. These constructs differed primarily in tail contour length while retaining near-neutral net charge (Figure 6B and Figure S10C). Longer tails showed a larger lateral sampling range, as quantified by trajectory R_g_ values (Figures 6C and 6D and Figure S10D). Consistent with the geometric-exclusion model, the transition shifted to larger condensate sizes as trajectory R_g_ increased, while the overall shape of the response remained largely unchanged (Figures 6E and 6F).

We next compared BPVCVC, BPVCCA, and BPVCAA. These constructs had similar predicted contour lengths but differed substantially in net charge (Figure 6B and Figure S10C). Increasing net negative charge produced little change in trajectory R_g_ (Figures 6G and 6H and Figure S10D). Rather than substantially shifting the transition size, however, increasing negative charge made the binding-frequency transition progressively steeper, as reflected by an increase in transition sharpness (Figures 6I and 6J). Together, these results show that client tail length and acidic charge differentially tune the position and sharpness of the recruitment switch. These separable effects raised the question of whether the recruitment responses of different clients could be understood in terms of a common molecular length scale.

### A molecular length scale organizes the recruitment switch

The distinct effects of tail length and charge suggested that the position of the recruitment switch might depend on condensate dimensions relative to the spatial range sampled by a bound client.

We therefore compared the fitted transition size with the independently measured R_g_ across the five variants. Transition size increased with trajectory R_g_, whereas transition sharpness increased with net negative charge within the equal-length charge series (Figure 7A). To test whether spatial sampling provides a common length scale for recruitment, we replotted the binding-frequency curves against condensate radius normalized by the median trajectory R_g_ of each construct. This rescaling approximately aligned the transitions of the tail-length variants, despite their different transition diameters (Figure 7B, left). In contrast, the charge variants retained distinct transition sharpness after the same rescaling (Figure 7B, right). Thus, spatial sampling provides a molecular scale that organizes the position of the recruitment switch, but does not by itself account for its charge-dependent sharpness.

**Figure 7.**
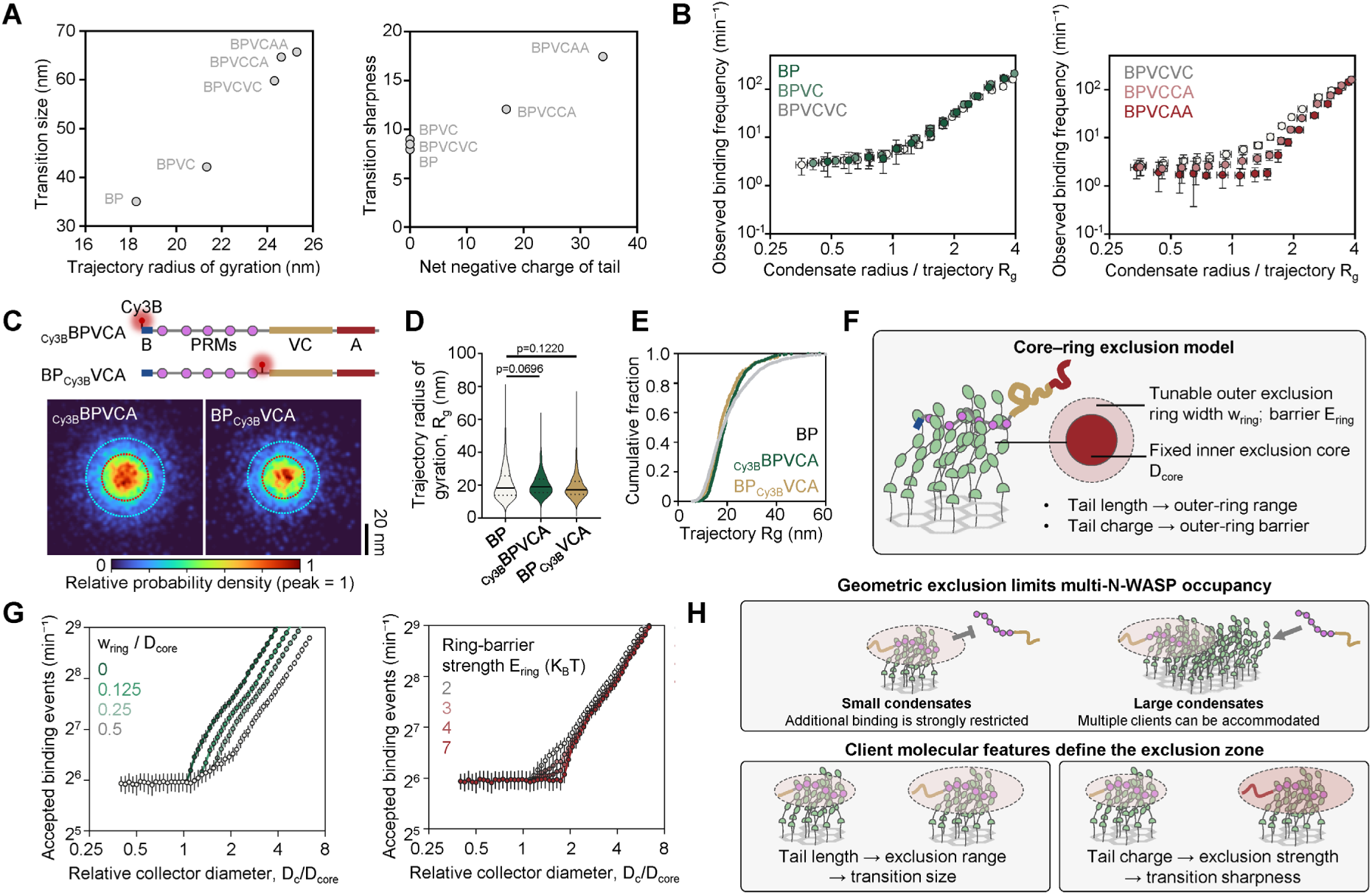
Spatial scaling and a tunable exclusion model account for distinct recruitment responses. **(A)** Relationships between client molecular properties and fitted switch parameters across all five variants. Left, transition size plotted against the median trajectory R_g_. Right, transition sharpness plotted against net negative tail charge. R_g_ values are from Figures 6D and 6H, and transition parameters are the same fitted estimates shown in Figures 6F and 6J. Each point represents one client construct. (**B**) Observed binding frequency for the tail-length series (left; BP, BPVC, and BPVCVC) and acidic-charge series (right; BPVCVC, BPVCCA, and BPVCAA), plotted against condensate radius normalized by the trajectory radius of gyration (R_g_) measured for each construct in Figures 6D and 6H. Tail-length transitions occurred at similar but not identical relative sizes, whereas charge variants retained distinct transition sharpness. BPVCVC is shared between the two series. Data points indicate bin means; horizontal error bars indicate SD of condensate radius divided by the construct-specific trajectory Rg, and vertical error bars indicate 95% confidence intervals. **(C)** Effect of fluorophore labeling position on the spatial sampling of condensate-bound BPVCA. Top, schematics of BPVCA labeled with Cy3B either at the N terminus or internally between the BP and VCA regions. Bottom, ensemble localization-probability maps generated by centering and pooling single-molecule trajectories measured on templated Nck condensates. Red and cyan circles enclose 50% and 80% of the averaged localization probability, respectively. Pseudocolor indicates relative localization probability density normalized to a peak value of one. (**D and E**) Trajectory radius of gyration (R_g_) for BPVCA labeled at the two positions shown in (C), with BP for comparison. (D) Violin distributions with median and interquartile range; (E) cumulative distributions of the same trajectories. P values were determined by two-sided Mann–Whitney U tests. Data were pooled from three independent experiments. The BP dataset is the same as that shown in Figure 6D. **(F)** Schematic of the core-ring exclusion model used to examine how client molecular properties affect size-dependent binding. Each client was represented by a fixed inner exclusion core surrounded by a tunable outer exclusion ring. The inner core provides a common basal exclusion barrier, whereas the outer ring is defined by its radial width, w_ring_, and exclusion barrier, E_ring_. Tail-length perturbations were modeled by varying w_ring_, whereas tail-charge perturbations were modeled by varying E_ring_. See Figure 7G and STAR Methods for details. **(G)** RSA-simulated accepted binding frequency as a function of relative collector diameter D_c_/D_core_ while varying normalized outer-ring thickness (G, left) or outer-ring barrier strength (G, right). In (G, left), ring thickness w_ring_/D_core_ was varied from 0 to 0.5 while the ring barrier E_ring_ was fixed at 3*k*_B_*T*. In (G, right), E_ring_ was varied from 2 to 7*k*_B_*T* while ring thickness w_ring_/D_core_ was fixed at 0.375. All other model parameters were held constant. Data indicate means ± SD from 100 independent simulations for each parameter value and relative collector diameter. **(H)** Summary model. Top, geometric exclusion limits multi-N-WASP occupancy. On condensates that are small relative to the effective exclusion scale, one bound N-WASP molecule leaves little client-sized free area for another molecule. As condensates become larger relative to this scale, sufficient free area remains to support simultaneous occupancy by multiple N-WASP molecules. Bottom, summary model illustrating how client molecular features define the geometric exclusion zone. Tail length regulates the spatial range of exclusion and thereby tunes the condensate-size threshold for recruitment. Tail charge regulates the insertion penalty or exclusion strength and thereby tunes the sharpness of the recruitment transition. Molecular dimensions in schematics are not drawn to scale. See also Figure S10 and Tables S1, S4, and S6.

We next examined how different regions of N-WASP contribute to the measured spatial sampling. We compared BPVCA labeled with Cy3B at its N terminus or internally between the BP and VCA regions (Figure 7C). Fluorophores positioned on either side of the PRM region produced trajectory R_g_ values similar to that of the tail-less BP construct, whereas a fluorophore positioned toward the VCA tail sampled a broader lateral range (Figures 7C–E, Figures 5D, 5E, 6C, 6D, 6G and 6H). These measurements suggested a basal spatial range associated with the Nck-bound BP region together with an additional tail-dependent range that could contribute to exclusion. We therefore extended the RSA model to represent each bound client as a fixed inner core plus a tunable outer ring (Figure 7F). In this coarse-grained model, the inner core represents a basal exclusion region, whereas the width and energetic penalty of the outer ring can be varied independently. Increasing ring thickness shifted the simulated binding-frequency transition to larger collectors, whereas increasing the penalty for inserting a client within the outer ring sharpened the transition, reproducing the effects of tail length and acidic charge, respectively (Figure 7G). Thus, distinct changes in the spatial range and energetic strength of exclusion were sufficient to reproduce the different responses observed experimentally.

Together, these findings define a finite-occupancy regime in which condensate size determines whether multiple client molecules can be accommodated, while client molecular properties tune the position and sharpness of this transition (Figure 7H). When condensate dimensions are comparable to or smaller than the effective exclusion scale of N-WASP, an initially bound molecule leaves little accessible area for additional clients. As condensates grow beyond this scale, simultaneous multi-N-WASP occupancy becomes more likely and binding frequency rises sharply. The spatial range sampled by bound N-WASP helps set the size at which this transition occurs. Thus, condensate geometry and client molecular properties act together to convert continuous changes in assembly size into a tunable biochemical switch.

## Discussion

Our results show that condensate size can control biochemical output by determining whether enough area remains after one client binds to accommodate additional molecules. In this finite-size regime, recruitment depends not only on Nck abundance, but also on the availability of contiguous surface outside existing exclusion zones. Thus, a single condensate type can shift from exclusion-limited occupancy at small sizes toward partitioning-like recruitment at larger sizes.

This regime provides a physical gate for actin assembly. WASP-family-mediated activation of Arp2/3 complex occurs through engagement of two VCA modules ^46–48^. A condensate that can host only one N-WASP molecule would therefore be expected to be a poor activator of Arp2/3 complex, even if N-WASP can arrive and bind transiently. Condensate size can thus regulate actin output not only by tuning molecular residence time, as shown previously ^5^, but also by controlling access to a functional multi-client occupancy state. This mechanism may provide a physical filter through which small or transient assemblies remain inactive but can grow across a threshold to switch on.

N-WASP architecture tunes this threshold, but the effective exclusion zone need not be a fixed property of N-WASP in isolation. The exclusion could emerge from both client architecture and the local condensate environment. Sequence features such as chain length, proline content, charge distribution, and residue patterning shape the conformational ensembles of disordered regions ^49^. Recent cryo-EM analyses of membrane-protein clusters similarly showed that disordered regions can enlarge molecular footprints and contribute to variation in cluster compactness and order ^50^. In our system, increasing tail length expanded the lateral range sampled by N-WASP, whereas increasing acidic charge sharpened the transition with only modest changes in that range. The exclusion range likely reflects both N-WASP conformational dimensions and how the bound client samples the Nck-coated surface. Its strength may additionally depend on electrostatic and steric or entropic penalties that arise when neighboring clients occupy overlapping conformational space ^49, 51^. Other cellular regulators could further tune these properties by altering N-WASP interactions and conformation. For example, engagement of the GBD by Cdc42 and of the basic region by PIP_2_ could further tune N-WASP membrane association and conformation ^52, 53^, potentially altering its binding frequency or effective exclusion. How these contributions combine to generate the exclusion zone remains unresolved.

The same reasoning suggests that exclusion should also depend on the organization of the Nck assembly. Condensate shape could determine how much contiguous surface is available around a bound N-WASP, whereas Nck density and spacing could influence whether N-WASP can engage multiple Nck molecules and how broadly it samples the condensate surface. Bound N-WASP may also alter the configuration or accessibility of nearby Nck molecules, extending exclusion beyond the lateral range sampled by the client. Thus, neither N-WASP dimensions nor condensate size alone defines the exclusion regime; it emerges from the spatial relationship between N-WASP, its binding sites, and the geometry of the assembly. The ordered, relatively immobile Nck scaffold of the templated system simplifies the structural and dynamic organization of native ASP condensates, but this simplification allowed assembly geometry to be varied independently of ongoing scaffold remodeling. Analogous geometric constraints should arise in other systems when the effective spatial range of a bound molecule, together with the organization of its binding sites, excludes a substantial fraction of the space available for another molecule. For such a constraint to produce a functional switch, biochemical output must additionally distinguish occupancy by one molecule from occupancy by several.

Systems containing extended, flexible, charged, or multivalent molecules are plausible candidates for such behavior ^49, 54^. WASP-family nucleation-promoting factors are a plausible class in which recruitment could be exclusion-sensitive, because their proline-rich interaction regions and acidic Arp2/3-activating VCA tails create extended, multivalent clients rather than compact point-like ligands ^55, 56^. Similar constraints may also arise when condensates recruit much larger species, including RNAs and ribonucleoprotein particles ^9^. In the membrane-proximal Nck condensates studied here, the relevant variables could be lateral sampling, binding-site organization, and accessible surface area. In three-dimensional condensates, corresponding constraints could instead involve accessible volume, internal mesh size, interfacial access, or penetration into the dense phase.

More broadly, our work extends a principle familiar from finite-size chemistry and physics to a biological system: properties that are negligible in the bulk can become controlling variables when system dimensions approach the relevant molecular length scale ^57–59^. In Nck condensates, that scale is the effective exclusion range of bound N-WASP. A condensate that accommodates only one N-WASP molecule is functionally distinct from one that accommodates several because multi-molecule occupancy enables efficient Arp2/3 activation. Thus, continuous changes in mesoscale geometry of condensates can generate a sharp biochemical transition through finite molecular occupancy. In this regime, size is not merely a descriptor. It is a physical variable that sets activity, turning physical scale into biochemical choice.

## Acknowledgments

We thank Weiwei Wang for critical insights and discussions, and Lynda K. Doolittle for providing purified Arp2/3 complex. We acknowledge the Quantitative Light Microscopy Core, a Shared Resource of the Harold C. Simmons Comprehensive Cancer Center, for assistance with microscopy, and the UT Southwestern Electron Microscopy Core for assistance with electron microscopy. This research was supported in part by computational resources provided by the BioHPC supercomputing facility in the Lyda Hill Department of Bioinformatics at UT Southwestern Medical Center.

## Author contributions

Conceptualization: R.-W.Y., M.K.R.; Funding acquisition: M.K.R.; Investigation: R.-W.Y.; Methodology: R.-W.Y., M.K.R.; Project administration: R.-W.Y., M.K.R.; Supervision: M.K.R.; Visualization: R.-W.Y.; Writing: R.-W.Y., M.K.R.

## Data, code and materials availability

All data supporting the findings of this study are available in the manuscript, supplementary materials. Additional datasets will be deposited in the Digital Repository before publication. Analysis and simulation code will be made publicly available on GitHub before publication. Plasmids are available from Addgene under a Uniform Biological Material Transfer Agreement with UT Southwestern Medical Center. Other reagents described in this study are available from the corresponding authors upon reasonable request. During the preparation of this work, the author(s) used ChatGPT (OpenAI) to improve language and readability. The authors reviewed and edited the output as needed and take full responsibility for the content of the published article.

