## Supplementary Information for "Geometric exclusion converts condensate size into a biochemical switch"

Corresponding author:
michael.rosen@utsouthwestern.edu (M.K.R.), runwen.yao@utsouthwestern.edu (R.-W.Y.)

**The Supplementary Information file includes:**

**Supplemental Figures 1-10**

**Supplemental Tables 1-6**

**Materials and Methods**

- Generation of protein and cell reagents
- Studies of cellular ASP condensates
- Preparation and characterization of templated Nck condensates
- General procedures for correlative dSTORM measurements
- Assay-specific correlative measurements on templated Nck condensates
- Modeling N-WASP binding to finite condensates
- Computational and quantitative analyses
- Statistical analysis, software, and reproducibility

**Supplementary Discussion**

**References**

### Supplemental Figures

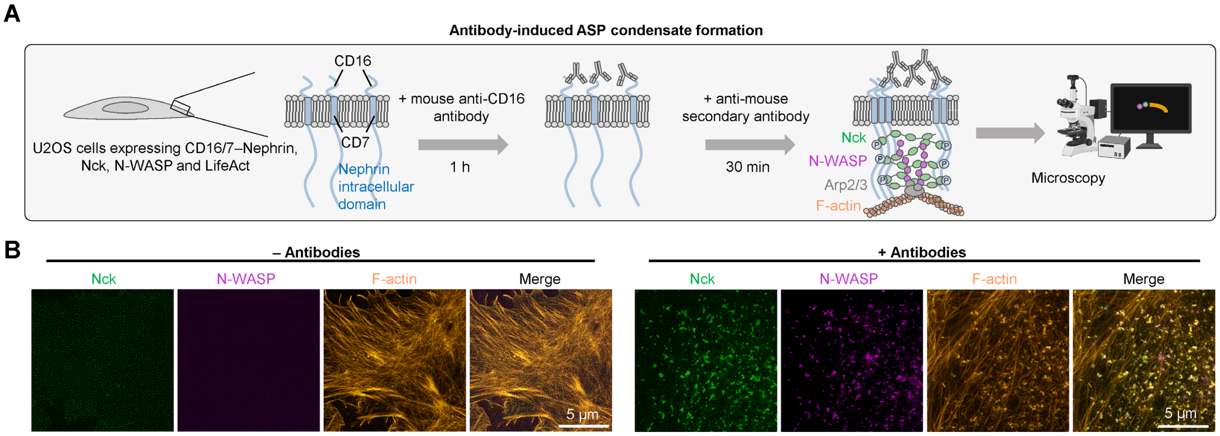

**Figure S1. Antibody-induced ASP condensate formation recruits N-WASP and promotes actin assembly, related to Figure 1**

**(A)** Schematic of antibody-induced ASP condensate formation in U2OS cells.

**(B)** Representative TIRF-SIM images of Nck, N-WASP, F-actin, and merged channels in the absence or presence of antibody-induced clustering. Without clustering antibodies, Nck, N-WASP, and F-actin signals were diffuse or weakly organized. After antibody-induced ASP condensate formation, Nck and N-WASP were recruited into condensates associated with robust F-actin assembly.

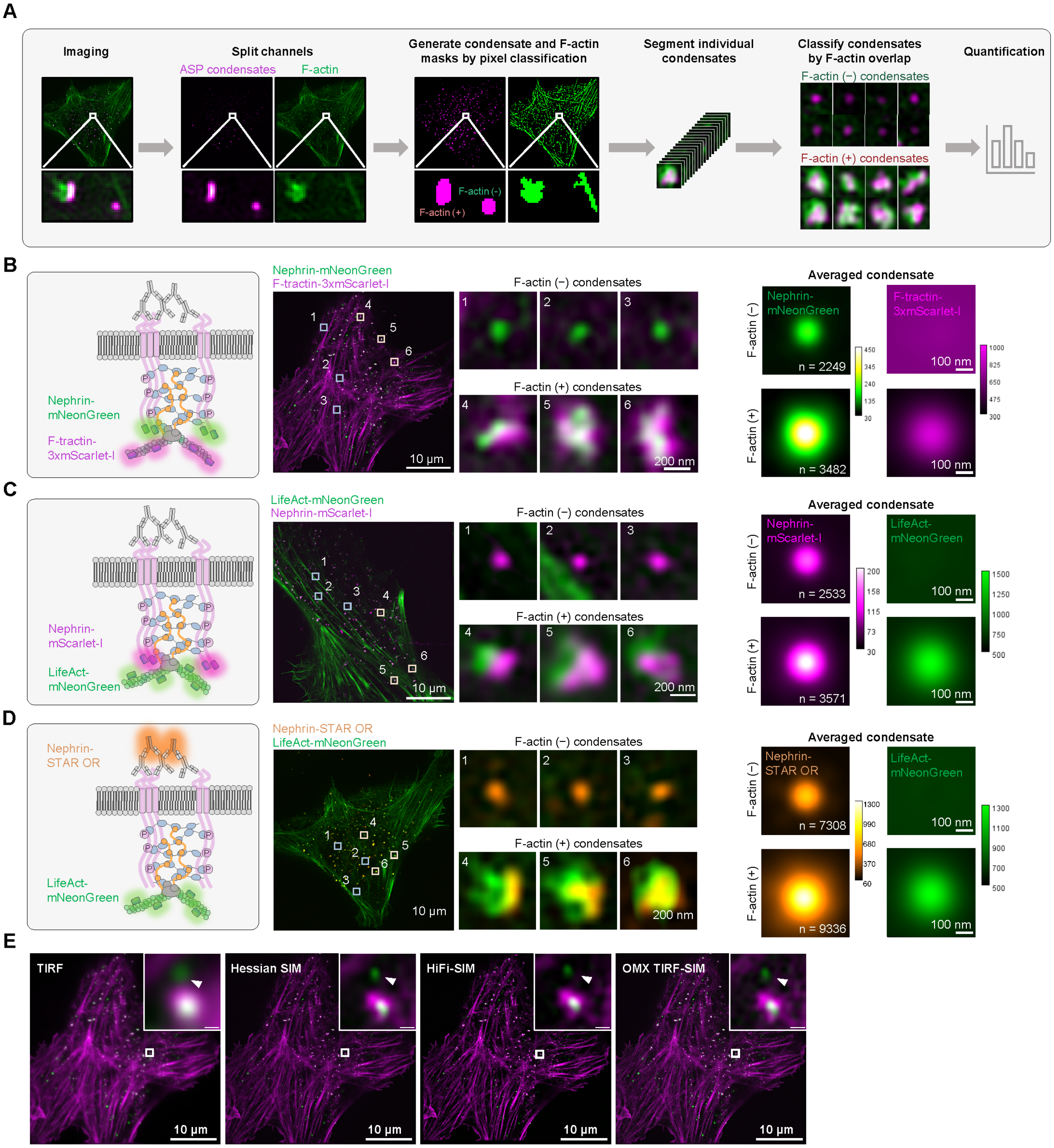

**Figure S2. Cellular ASP condensates can be robustly classified by F-actin association, related to Figure 1**

**(A)** Image-analysis workflow for classifying cellular ASP condensates by F-actin association. Multichannel images were split into condensate and F-actin channels. Condensate and F-actin masks were generated by pixel classification, individual condensates were segmented, and each condensate was classified as F-actin positive or F-actin negative on the basis of overlap with the F-actin mask. See STAR Methods for details.

**(B)** Classification of ASP condensates in cells expressing Nephrin-mNeonGreen and F-tractin-3xmScarlet-I. Left, schematic of the reporter system. Middle, representative images and examples of F-actin-positive and F-actin-negative condensates. Right, averaged condensate images for each class. n, number of condensates included in each average.

**(C)** Classification of ASP condensates in cells expressing Nephrin–mScarlet-I and Lifeact–mNeonGreen. Left, schematic of the reporter system. Middle, representative images and examples of F-actin-positive and F-actin-negative condensates. Right, averaged condensate images for each class. n, number of condensates included in each average.

**(D)** Classification of ASP condensates in cells labeled with Nephrin-STAR OR and expressing Lifeact-mNeonGreen. Left, schematic of the reporter system. Middle, representative images and examples of F-actin-positive and F-actin-negative condensates. Right, averaged condensate images for each class. n, number of condensates included in each average.

**(E)** Representative images of cellular ASP condensates and F-actin acquired by TIRF or reconstructed using different SIM-based workflows. F-actin-positive and F-actin-negative ASP condensates were detected across imaging and reconstruction methods, supporting that the two-state classification did not arise from a specific reporter, color combination, or reconstruction workflow.

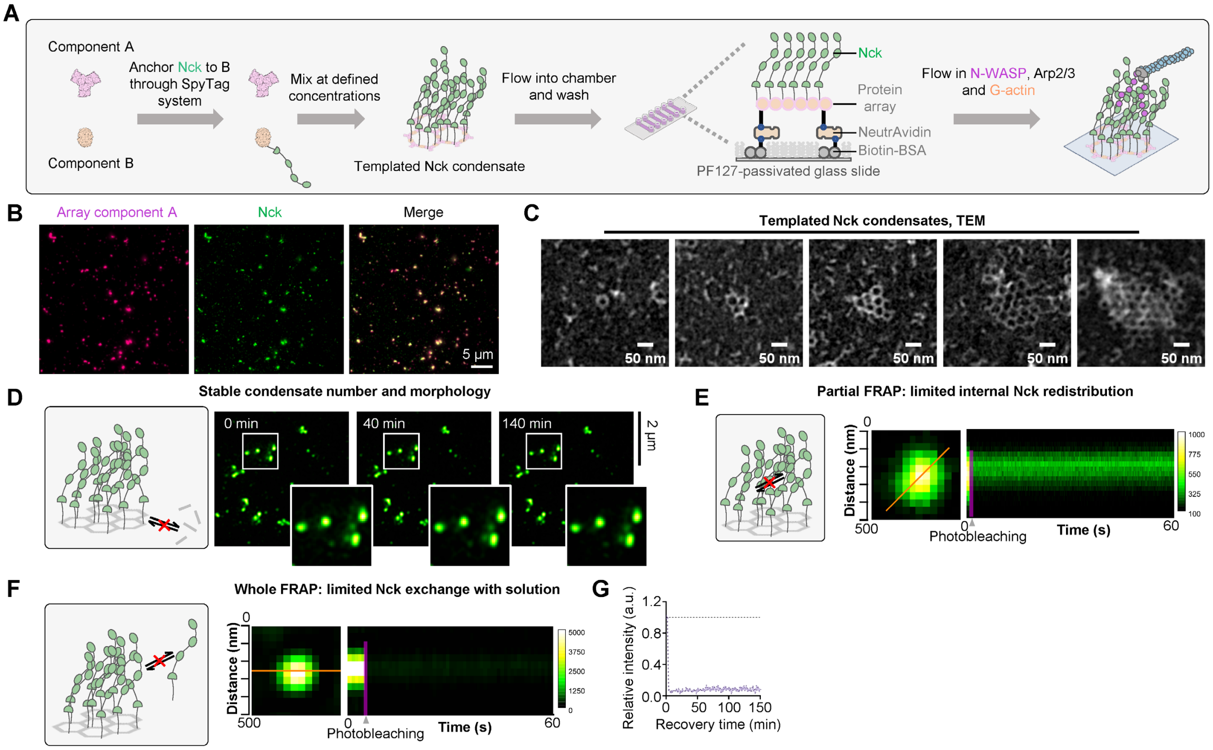

**Figure S3. Assembly and characterization of templated Nck condensates, related to Figure 2**

**(A)** Schematic of the templated Nck condensate assembly workflow. Nck was first anchored to component B through the SpyTag system, after which component A and Nck-conjugated component B were mixed under defined assembly conditions to generate templated Nck condensates spanning a broad size range. The assembled condensates were introduced into the imaging chamber, immobilized on the passivated surface, and washed before N-WASP, Arp2/3 complex, and G-actin were added for recruitment and actin-assembly measurements. For in vitro experiments, the Nck-binding and Arp2/3-activating BPVCA construct was used as the N-WASP client and is referred to as N-WASP unless otherwise indicated.

**(B)** Representative fluorescence images of protein-array-based templated Nck condensates. Images show array component A, Nck, and merged channels, demonstrating formation of surface-tethered templated Nck condensates on the passivated glass slide.

**(C)** Representative transmission electron microscopy (TEM) images of templated Nck condensates, showing nanoscale condensate structures across a range of sizes.

**(D)** Time-lapse images of templated Nck condensates. Condensate number and morphology remained stable over the experimental time window, with no apparent further assembly or disassembly.

**(E)** Partial FRAP analysis of templated Nck condensates. A region within individual condensates was photobleached, and fluorescence recovery was monitored over 60 s to assess internal Nck redistribution within the condensate.

**(F)** Whole-condensate FRAP analysis of templated Nck condensates. Entire condensates were photobleached, and fluorescence recovery was monitored over 60 s to assess short-timescale exchange of Nck with the surrounding solution.

**(G)** Long-timescale quantification of whole-condensate FRAP recovery. Fluorescence recovery was monitored in 10 photobleached templated Nck condensates over an extended time window. Data indicate mean ± SD from 10 condensates. The absence of detectable recovery indicates that Nck does not appreciably exchange with the surrounding solution after template formation.

Molecular dimensions in schematics are not drawn to scale.

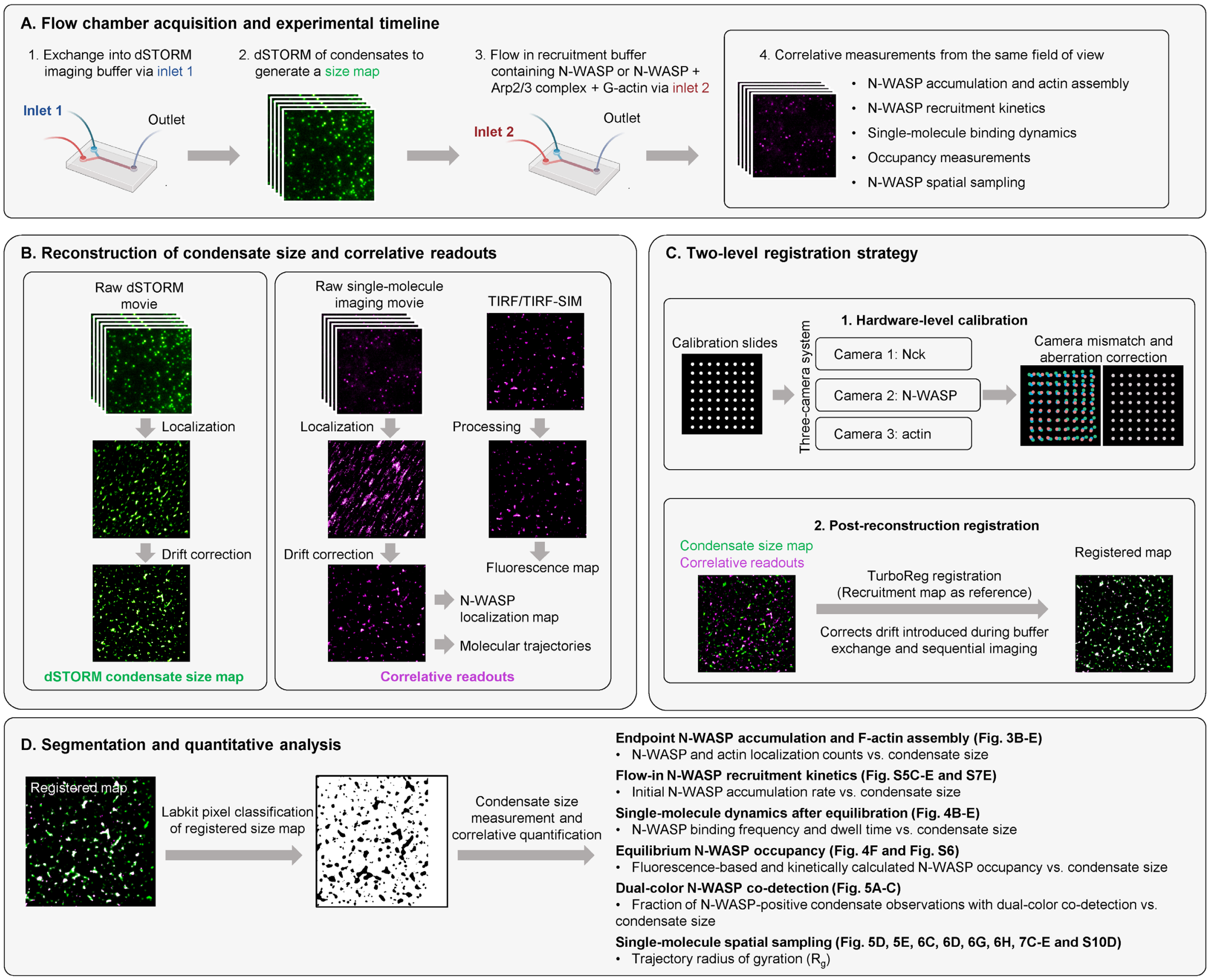

**Figure S4. dSTORM-guided correlative imaging workflow for dissecting how condensate size regulates recruitment, assembly, and dynamics, related to Figures 3–7**

**(A)** Flow-chamber acquisition and experimental timeline. Surface-tethered templated Nck condensates were first exchanged into dSTORM imaging buffer through inlet 1 and imaged by dSTORM to generate a condensate size map. Recruitment buffer containing N-WASP alone, or N-WASP together with Arp2/3 complex and G-actin, was then introduced through inlet 2. Correlative measurements were subsequently acquired from the same field of view to quantify N-WASP accumulation, recruitment kinetics, single-molecule binding dynamics, dual-color co-detection, spatial sampling, and actin assembly.

**(B)** Reconstruction workflow for condensate size and correlative readouts. Raw dSTORM movies of templated Nck condensates were localized, drift-corrected, and reconstructed to generate condensate size maps. For sparse single-molecule imaging of N-WASP, detected localizations were drift-corrected and either reconstructed to generate N-WASP localization maps or linked across consecutive frames to generate molecular trajectories for binding-dynamics and spatial-sampling analyses. TIRF and TIRF-SIM images were processed to generate fluorescence maps for flow-in recruitment, equilibrium N-WASP accumulation, and actin-assembly measurements. The underlying workflows are used throughout Figures 2, 3, 4, 5, 6, and 7, Figures S5, S6, S7, and S10.

**(C)** Two-level registration strategy. Hardware-level calibration was performed with calibration slides to correct camera mismatch and optical aberration among the Nck, N-WASP, and actin imaging channels. After image reconstruction, the dSTORM-derived condensate size map was spatially registered to the corresponding N-WASP or actin map acquired from the same field of view. TurboReg registration, using the recruitment map as the reference, corrected residual displacement introduced by buffer exchange and sequential imaging.

**(D)** Segmentation and quantitative analysis workflow. Registered dSTORM condensate size maps were segmented by Labkit pixel classification, and the resulting condensate masks were used to assign correlative fluorescence and single-molecule measurements to individual condensates and quantify each readout as a function of condensate size.

Applications of this workflow are shown for endpoint N-WASP accumulation and F-actin assembly (Figures 3B–E), flow-in N-WASP recruitment kinetics (Figures S5C–E and S7E), single-molecule binding frequency and dwell time after equilibration (Figures 4B–E), comparison of fluorescence-based and kinetically calculated N-WASP occupancy (Figure 4F and

Figure S6), dual-color N-WASP co-detection (Figures 5A–C), and single-molecule spatial sampling quantified by trajectory radius of gyration ($R_g$) (Figures 5D and 5E, Figures 6C, 6D, 6G, and 6H and Figures 7C–E). Detailed acquisition and analysis procedures are described in the corresponding STAR Methods sections.

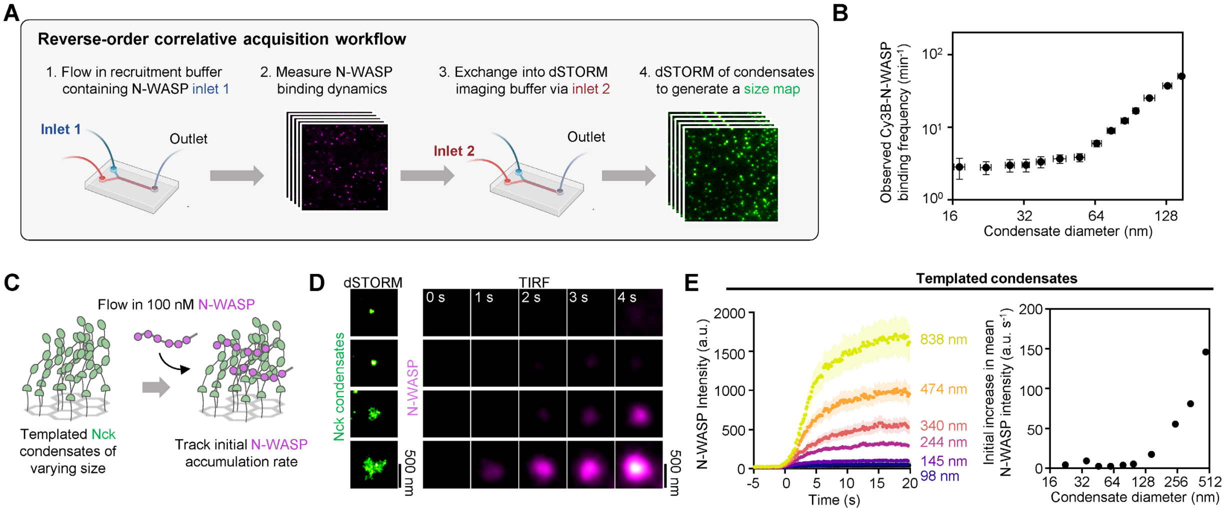

**Figure S5. Independent acquisition workflows reveal size-dependent N-WASP association, related to Figure 4**

**(A)** Reverse-order correlative acquisition workflow. N-WASP binding dynamics were first recorded in recruitment buffer containing 100 nM total N-WASP (1% Cy3B labeled). The chamber was then exchanged into dSTORM imaging buffer through a second inlet, and the same fields were imaged by dSTORM to determine condensate sizes.

**(B)** Observed N-WASP binding frequency as a function of dSTORM-measured condensate diameter using the reverse-order workflow. Binding frequency remained low on small condensates and increased sharply with condensate size. Data points indicate means; horizontal error bars indicate SD, and vertical error bars indicate 95% confidence intervals.

**(C)** Schematic of the flow-in recruitment assay. Preformed templated Nck condensates of varying size were imaged while 100 nM N-WASP was introduced into the flow chamber. The initial rate of increase in mean N-WASP fluorescence intensity within each condensate was measured.

**(D)** Representative correlative images from the flow-in assay. Templated Nck condensates were first measured by dSTORM, and N-WASP recruitment to the same condensates was monitored by TIRF during N-WASP flow-in. Larger condensates showed faster and more stable N-WASP accumulation.

**(E)** Quantification of N-WASP flow-in recruitment kinetics on templated Nck condensates. Left, N-WASP intensity traces for condensates of different diameters. Data indicate mean and shaded regions indicate 95% confidence intervals. Right, initial rate of increase in N-WASP fluorescence intensity as a function of condensate diameter. N-WASP accumulation remained low on small condensates and increased strongly on larger condensates.

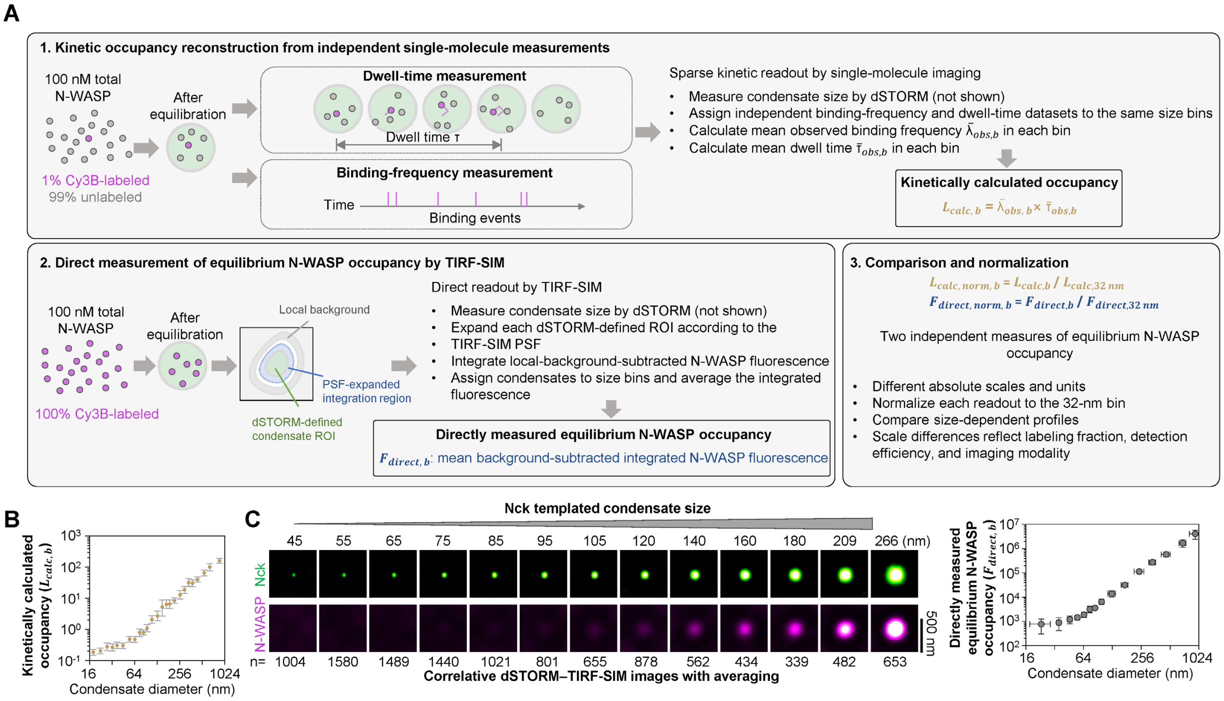

**Figure S6. Independent fluorescence-based measurement and kinetic estimates of equilibrium N-WASP occupancy, related to Figure 4**

**(A)** Workflow for determining equilibrium N-WASP occupancy by two independent approaches. 1. Sparse single-molecule imaging was performed after equilibration with 100 nM total N-WASP containing 1% Cy3B-labeled tracer. Binding frequency and mean dwell time were measured in independent experiments, assigned to the same size bins, and averaged within each bin. The mean observed binding frequency was corrected for the fluorescent labeling fraction and multiplied by the independently measured mean dwell time to obtain the kinetically calculated occupancy ($L_{\text{calc},b}$). 2. Direct fluorescence-based measurement of the amount of N-WASP associated with condensates (N-WASP occupancy) at equilibrium was obtained from TIRF-SIM snapshots acquired after equilibration with 100% labeled N-WASP. Each dSTORM-defined condensate ROI was expanded according to the TIRF-SIM point-spread function and background-subtracted N-WASP fluorescence was integrated within the expanded ROI. The integrated fluorescence was averaged within size bins to obtain ($F_{\text{direct},b}$). 3. The kinetic and fluorescence measurements were independently normalized to their respective reference bins centered at approximately 32 nm for comparison in Figure 4F.

**(B)** Unnormalized kinetically calculated N-WASP occupancy ($L_{\text{calc},b}$) as a function of condensate diameter, obtained from the product of observed binding frequency and mean dwell time measured by sparse single-molecule imaging. Data points indicate means; vertical error bars indicate 95% confidence intervals.

(**C**) Averaged correlative dSTORM–TIRF-SIM images of Nck and N-WASP grouped by condensate size. Numbers indicate mean condensate diameter (above images) and the number of condensates included in each average (below images).

(**D**) Direct TIRF-SIM measurement of equilibrium N-WASP occupancy: mean background-subtracted integrated N-WASP fluorescence as a function of condensate diameter. Data points indicate means; horizontal error bars indicate SD, and vertical error bars indicate 95% confidence intervals.

See Methods and Supplemental discussion for details.

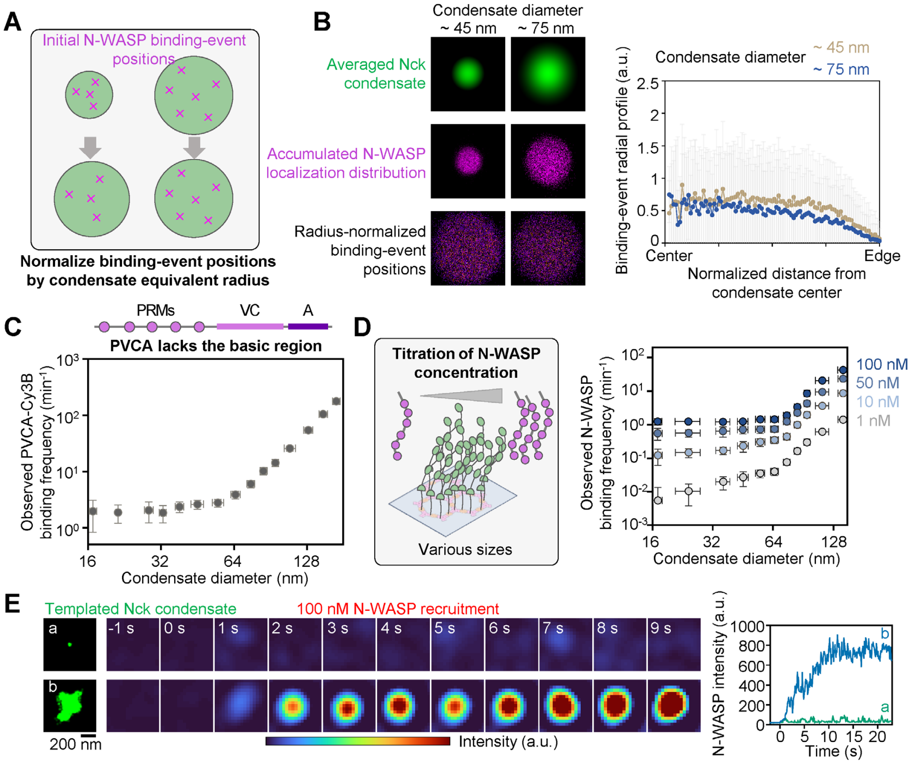

**Figure S7. N-WASP binding is not edge biased, and simple positive-feedback mechanisms do not explain the recruitment switch, related to Figure 5**

**(A)** Schematic of the radius-normalized binding-position analysis. For each N-WASP binding event, the first detected localization was used to define the binding-event position. This position was measured relative to the condensate centroid and normalized by the condensate equivalent radius determined from dSTORM, allowing radial binding-event distributions to be compared across condensate sizes.

**(B)** Radius-normalized initial N-WASP binding positions on small and large templated Nck condensates. Left, averaged Nck condensate images, accumulated N-WASP binding-event positions, and radius-normalized binding-event maps for condensates with mean diameters of approximately 45 and 75 nm, representing sizes below and above the recruitment transition. Right, radial profiles extracted directly from the radius-normalized binding-event maps by measuring mean map intensity as a function of normalized distance from the condensate center to the equivalent-radius boundary. The similar radial profiles indicate that the spatial distribution of N-WASP binding events does not substantially change across the recruitment transition. Profiles indicate means; error bars indicate SD.

**(C)** Observed Cy3B-PVCA binding frequency per condensate as a function of condensate diameter. PVCA lacks the basic region but retains the PRM-containing Nck-binding module and VCA tail. PVCA retained switch-like, size-dependent binding, indicating that the basic region is not required for the switch and arguing against a basic-region-dependent electrostatic feedback mechanism. Data points indicate bin means; horizontal error bars indicate SD of condensate diameter, and vertical error bars indicate 95% confidence intervals.

**(D)** Observed Cy3B-N-WASP binding frequency per condensate as a function of condensate diameter at the indicated total N-WASP concentrations. Measurements were performed after 10-min equilibration with 1% Cy3B-labeled N-WASP. Increasing N-WASP concentration increased binding frequency but did not detectably shift the transition size, providing no evidence that simple concentration-dependent amplification generates the switch. Data points indicate bin means; horizontal error bars indicate SD of condensate diameter, and vertical error bars indicate 95% confidence intervals.

**(E)** Representative time-lapse TIRF images and corresponding fluorescence-intensity traces showing recruitment of 100 nM fully Cy3B-labeled N-WASP to small and large templated Nck condensates during solution exchange. Because all N-WASP were fluorescently labeled, these measurements report bulk N-WASP accumulation rather than sparse tracer-binding events. Traces labeled a and b correspond to the condensates indicated in the image series.

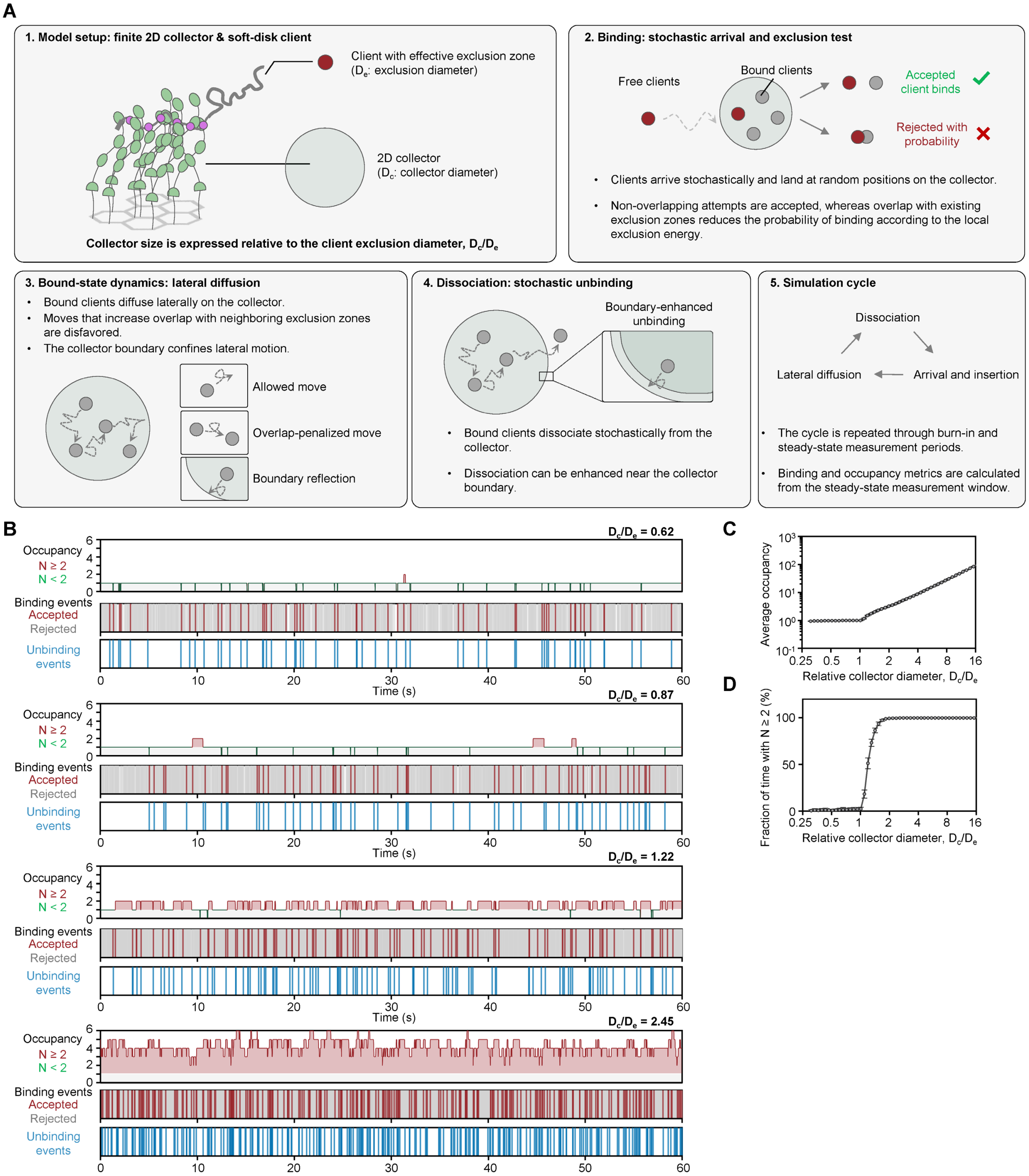

**Figure S8. Minimal RSA model for N-WASP binding on finite condensate surfaces, related to Figure 5**

**(A)** Schematic workflow of the minimal random sequential adsorption (RSA) model. The condensate surface was represented as a finite two-dimensional circular collector, and each bound N-WASP client was represented by an effective lateral exclusion zone; collector size was expressed relative to the client exclusion diameter, $D_c/D_e$ (panel 1). Clients arrived stochastically and landed at random positions on the collector. Binding attempts that did not overlap existing exclusion zones were accepted, whereas overlapping attempts were accepted with reduced probability according to the local exclusion energy (panel 2). Bound clients underwent lateral diffusion within the collector, with moves that increased overlap with neighboring exclusion zones disfavored and motion confined by the collector boundary (panel 3). Clients dissociated stochastically from the collector, with an additional boundary-associated loss process near the collector edge (panel 4). Arrival and insertion, lateral diffusion, and dissociation were repeated through an equilibration period followed by a steady-state measurement period, from which binding and occupancy metrics were calculated (panel 5). See STAR Methods for model definitions and parameters.

**(B)** Representative RSA simulation traces for collectors of different relative sizes, expressed as $D_c/D_e$. For each collector, the upper trace shows the number of bound clients over time, with multi-occupancy states highlighted in red when occupancy is greater than or equal to two. The event rasters below show accepted and rejected binding attempts and client unbinding events. Small collectors were mostly restricted to zero- or single-occupancy states, whereas larger collectors supported frequent multi-occupancy and accepted binding events.

**(C)** Mean RSA-simulated occupancy as a function of relative collector diameter, $D_c/D_e$. Mean occupancy remained low for collectors comparable to or smaller than the client exclusion diameter and increased as the collector became larger relative to $D_e$.

**(D)** Fraction of simulation time with two or more simultaneously bound clients as a function of $D_c/D_e$. Multi-client occupancy increased sharply over a narrow relative-size range. This quantity reports the underlying physical occupancy of the RSA model; its conversion to the experimentally measured dual-color N-WASP co-detection readout is shown in Figure 5K and Figure S9F.

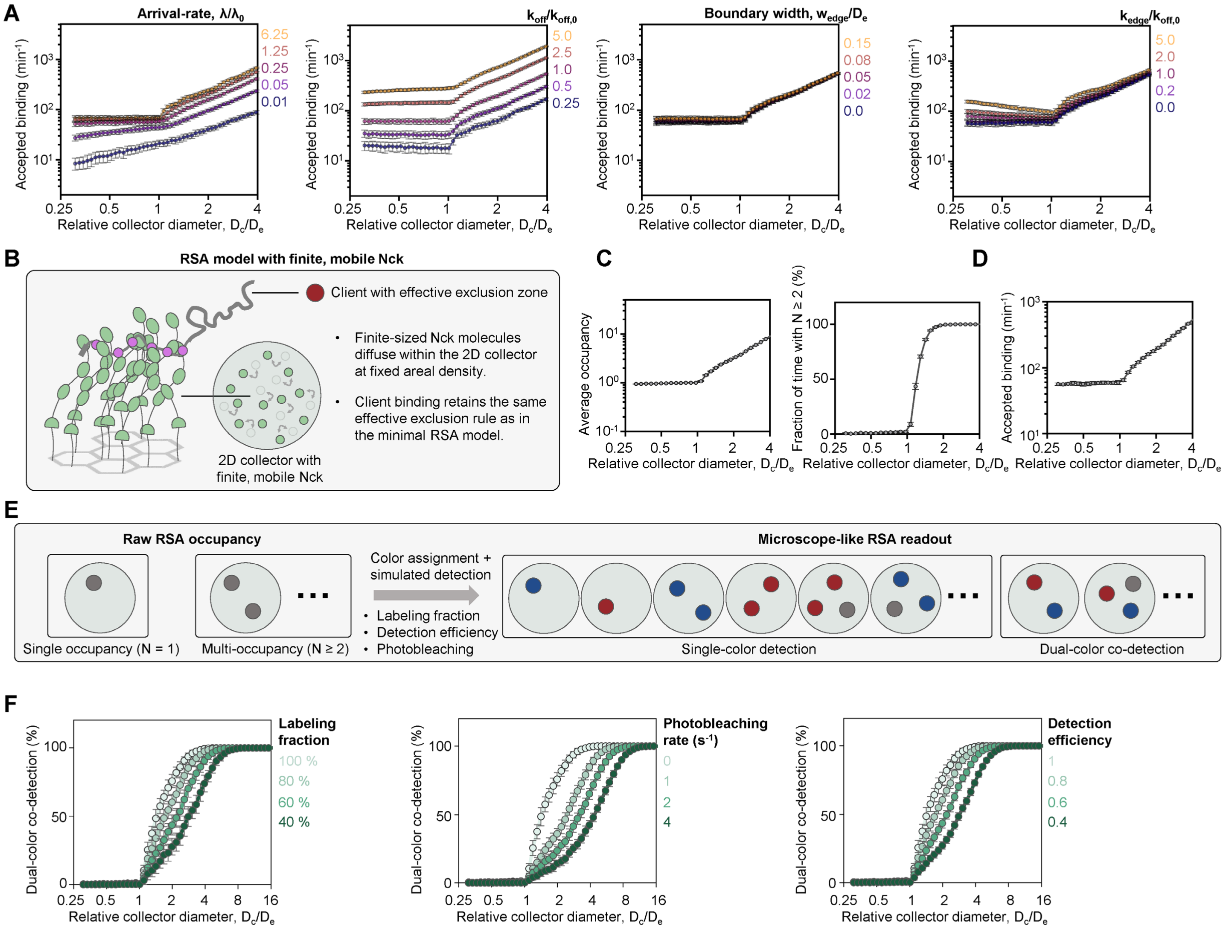

**Figure S9. Minimal RSA simulations generate size-dependent transition in occupancy and binding frequency, related to Figure 5**

**(A)** Sensitivity of RSA-simulated accepted binding frequency to model parameters. The arrival-rate, bulk dissociation rate, boundary width, and boundary-associated dissociation rate were varied independently while the remaining parameters were held at their baseline values. Arrival rate and bulk dissociation rate are shown relative to their respective baseline values, boundary width is expressed relative to $D_e$, and boundary-associated dissociation is expressed relative to the bulk dissociation rate. Increasing the arrival rate increased occupancy and made the binding-frequency transition more pronounced, similar to the experimental N-WASP concentration titration (Figure S7D). Changes in bulk dissociation altered occupancy and accepted binding frequency, whereas varying boundary width or boundary-associated dissociation had comparatively modest effects on the transition.

**(B)** Extension of the RSA model containing finite, mobile Nck molecules. The continuous collector was replaced by discrete Nck molecules that diffused within the two-dimensional collector at fixed areal density. Client binding retained the same rule as in the minimal RSA model. Nck number was fixed within each simulation and no Nck exchange with solution was included.

**(C and D)** Size-dependent behavior of the finite, mobile-Nck RSA model. Mean occupancy, the fraction of time with $N \geq 2$, and accepted binding frequency increased with $D_c/D_e$, preserving the relative-size-dependent transition observed with the continuous collector.

**(E)** Schematic illustrating the conversion of raw RSA occupancy into a microscope-like dual-color readout. Raw RSA simulations report the number of clients bound to each collector. To generate a readout comparable to the dual-color experiment, clients in RSA model were assigned as Cy3B-labeled, Atto488-labeled, or unlabeled according to the specified labeling fractions. Fluorescent clients could undergo photobleaching and were detected in each simulated frame according to the specified detection efficiency. Simulated frames were then scored as single-color or dual-color co-detection. Blue and red dots represent detectable Atto488- and Cy3B-labeled clients, respectively, and gray dots represent non-fluorescent clients resulting from incomplete labeling or photobleaching.

**(F)** Simulated dual-color N-WASP co-detection as a function of relative collector diameter, $D_c/D_e$, while independently varying labeling fraction, photobleaching rate, or detection efficiency. Incomplete labeling, faster photobleaching, and lower detection efficiency reduced the probability that underlying multi-client states were observed as dual-color co-detection and altered the apparent size-dependent transition. These simulations illustrate how microscope-side detection processes transform underlying RSA occupancy into the experimentally accessible dual-color readout. Experimental dual-color N-WASP co-detection is shown in Figure 5C.

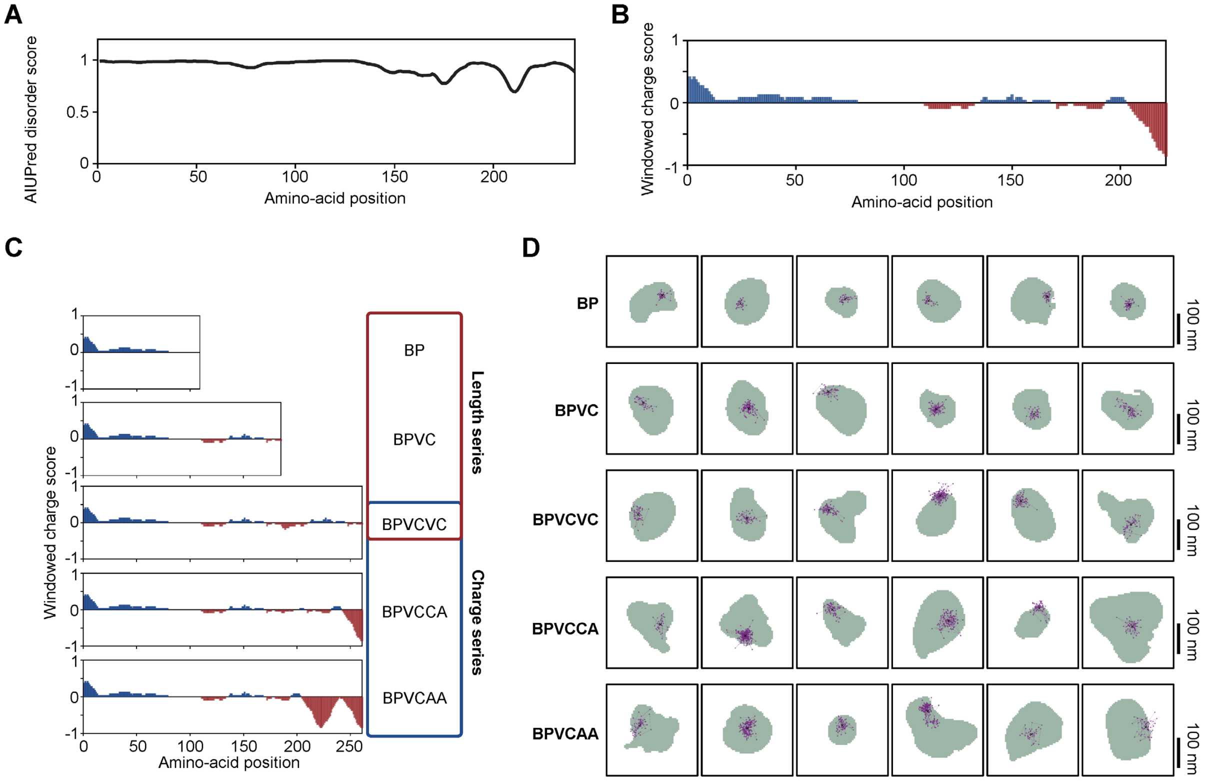

**Figure S10. Sequence properties and spatial sampling of N-WASP variants, related to Figures 6 and 7**

**(A)** Per-residue intrinsic-disorder propensity of N-WASP-derived BPVCA predicted using AIUPred v2 with default smoothing.

**(B)** Windowed net-charge profile of BPVCA calculated using Protein-Sol over a sliding 21-residue window.

**(C)** Windowed net-charge profiles of the BPVCA-derived variants BP, BPVC, BPVCVC, BPVCCA, and BPVCAA, calculated as in (B).

**(D)** Representative trajectories used to quantify the spatial range sampled by N-WASP-derived clients. Six representative trajectories are shown for each construct over the corresponding segmented templated Nck condensate. Green indicates the condensate mask and magenta indicates the single-molecule trajectory. These examples illustrate the construct-dependent lateral spatial sampling quantified by trajectory radius of gyration ($R_g$) in Figures 6D and 6H.

### Supplemental Tables

#### Table S1

Detailed information on recombinant proteins used in this study.

| Construct | Sequence | Notes |
| --- | --- | --- |
| Protein array component A | GGSLALVATGNDTTTKPDLYYLKNSEAINSLALLPPPPAVGSIAFLNDQAMYEQGRLLRNTERGKLAAEDANLSSGGVANAFSGAFGSPITEKDAPALHKLLTNMIEDAGDLATRSAKDHYMRIRPFAFYGVSTCNTTEQDKLSKNGSYPSGHTSIGWATALVLAEINPQRQNEILKRGYELGQSRVICGYHWQSDVDAARVVGSAVVATLHTNPEFQAQLIKAKIEFKQHQK | |
| Protein array component B–SpyCatcher | SGAMVTTLSGLSGEQGPSGDMTTEEDSATHIKFSKRDEDGRELAGATMELRDSSGKTISTWISDGHVKDFYLYPGKYTFVETAAPDGYEVATAITFTVNEQGQVTVNGEATKGDAHTGGGGSGGGGSAEAAAKEAAAKEAAAKEAAAKEAAAKEAAAKAGGGGSGGGGSGGGGSSLITLVELEWLEHQLIVQLSERLKGQIAKVGELLCECLKNGGKILICGNGGSAADAQHFAAELSGRYKKERKALAGIALTTDTSALSAIGNDYGFEFVFSRQVEALGNEGDVLIGISTSGKSPNVLEALKKARELNMLCIGLSGKGGGKMNDLCDHNLVVPSDDTARIQEMHILIIHTLCQIIDEAF | SpyCatcher + $(GGGGS)_2A(EAAAK)_6A(GGGGS)_3$ linker fused to N-terminus of Protein array component B |
| Nck-SpyTag | MAEEVVVVAKFDYVAQQEQELDIKKNERLWLLDDSKSWWRVRNSMNKTGFVPSNYVERKNSARKASIVKNLKDTLGIGKVKRKPSVPDSASPADDSFVDPGERLYDLNMPAYVKFNYMAEREDELSLIKGTKVIVMEKCSDGWWRGSYNGQVGWFPSNYVTEEGDSPLGDHVGSLSEKLAAVVNNLNTGQVLHVVQALYPFSSSNDEELNFEKGDVMDVIEKPENDPEWWKCRKINGMVGLVPKNYVTVMQNNPLTSGLEPSPPQCDYIRPSLTGKFAGNPWYYGKVTRHQAEMALNERGHEGDFLIRDSESSPNDFSVSLKAQGKNKHFKVQLKETVYCIGQRKFSTMEELVEHYKKAPIFTSEQGEKLYLVKHLSGGGGSGGGGSVPTIVMVDAYKRYK | (GGGGS)2 linker + SpyTag fused to C-terminus of human Nck1 residues 1–377 |
| N-WASP (BPVCA) | KEKKKGKAKKKRAPPPPPPSRGGPPPPPPPPHSSGPPPPPARGRGAPPPPPSRAPTAAPPPPPPSRPGVVVPPPPPNRMYPHPPPALPSSAPSGPPPPPPLSMAGSTAPPPPPPPPPPPGPPPPPGLPSDGDHQVPASSGNKAALLDQIREGAQLKKVEQNSRPVSCSGRDALLDQIRQGIQLKSVSDGQESTPPTPAPTSGIVGALMEVMQKRSKAIHSSDEDEDDDDEEDFEDDDEWED | Rat, residues 183-194 fused to 273-501 |
| $_{Cys}$BPVCA | MCKEKKKGKAKKKRAPPPPPPSRGGPPPPPPPPHSSGPPPPPARGRGAPPPPPSRAPTAAPPPPPPSRPGVVVPPPPPNRMYPHPPPALPSSAPSGPPPPPPLSMAGSTAPPPPPPPPPPPGPPPPPGLPSDGDHQVPASSGNKAALLDQIREGAQLKKVEQNSRPVSSSGRDALLDQIRQGIQLKSVSDGQESTPPTPAPTSGIVGALMEVMQKRSKAIHSSDEDEDDDDEEDFEDDDEWED | |
| BP$_{Cys}$VCA | MKEKKKGKAKKKRAPPPPPPSRGGPPPPPPPPHSSGPPPPPARGRGAPPPPPSRAPTAAPPPPPPSRPGVVVPPPPPNRMYPHPPPALPSSAPSGPPPPPPLSMAGSTAPPPPPPPPPPPGPPPPPGLCPSDGDHQVPASSGNKAALLDQIREGAQLKKVEQNSRPVSSSGRDALLDQIRQGIQLKSVSDGQESTPPTPAPTSGIVGALMEVMQKRSKAIHSSDEDEDDDDEEDFEDDDEWED | |
| BP | MKEKKKGKAKKKRAPPPPPPSRGGPPPPPPPPHSSGPPPPPARGRGAPPPPPSRAPTAAPPPPPPSRPGVVVPPPPPNRMYPHPPPALPSSAPSGPPPPPPLSMAGSTAPPPPPPPPPPPGPPPPPGLC | |
| BPVC | MKEKKKGKAKKKRAPPPPPPSRGGPPPPPPPPHSSGPPPPPARGRGAPPPPPSRAPTAAPPPPPPSRPGVVVPPPPPNRMYPHPPPALPSSAPSGPPPPPPLSMAGSTAPPPPPPPPPPPGPPPPPGLPSDGDHQVPASSGNKAALLDQIREGAQLKKVEQNSRPVSSSGRDALLDQIRQGIQLKSVSDGQESTPPTPAPTSGIC | |

| | | |
| --- | --- | --- |
| BPVCVC | MKEKKKGKAKKKRAPPPPPPSRGGPPPPPPPPHSSGPPPPP<br>ARGRGAPPPPPSRAPTAAPPPPPPSRPGVVVPPPPPNRMYP<br>HPPPALPSSAPSGPPPPPPLSMAGSTAPPPPPPPPPPPGPPPPP<br>GLPSDGDHQVPASSGNKAALLDQIREGAQLKKVEQNSRP<br>VSSSGRDALLDQIRQGIQLKSVSDGQESTPPTPAPTSGIPSD<br>GDHQVPASSGNKAALLDQIREGAQLKKVEQNSRPVSSSG<br>RDALLDQIRQGIQLKSVSDGQESTPPTPAPTSGIC | |
| BPVCCA | MKEKKKGKAKKKRAPPPPPPSRGGPPPPPPPPHSSGPPPPP<br>ARGRGAPPPPPSRAPTAAPPPPPPSRPGVVVPPPPPNRMYP<br>HPPPALPSSAPSGPPPPPPLSMAGSTAPPPPPPPPPPPGPPPPP<br>GLPSDGDHQVPASSGNKAALLDQIREGAQLKKVEQNSRP<br>VSSSGRDALLDQIRQGIQLKSVSDGQESTPPTPAPTSGISSS<br>GRDALLDQIRQGIQLKSVSDGQESTPPTPAPTSGIVGALME<br>VMQKRSKAIHSSDEDEDDDDEEDFEDDDEWEDC | |
| BPVCAA | MKEKKKGKAKKKRAPPPPPPSRGGPPPPPPPPHSSGPPPPP<br>ARGRGAPPPPPSRAPTAAPPPPPPSRPGVVVPPPPPNRMYP<br>HPPPALPSSAPSGPPPPPPLSMAGSTAPPPPPPPPPPPGPPPPP<br>GLPSDGDHQVPASSGNKAALLDQIREGAQLKKVEQNSRP<br>VSSSGRDALLDQIRQGIQLKSVSDGQESTPPTPAPTSGIVG<br>ALMEVMQKRSKAIHSSDEDEDDDDEEDFEDDDEWEDVG<br>ALMEVMQKRSKAIHSSDEDEDDDDEEDFEDDDEWEDC | |
| PVCA | APPPPPPSRGGPPPPPPPPHSSGPPPPPARGRGAPPPPPSRAP<br>TAAPPPPPPSRPGVVVPPPPPNRMYPHPPPALPSSAPSGPPP<br>PPPLSMAGSTAPPPPPPPPPPPGPPPPPGLPSDGDHQVPASS<br>GNKAALLDQIREGAQLKKVEQNSRPVSCSGRDALLDQIR<br>QGIQLKSVSDGQESTPPTPAPTSGIVGALMEVMQKRSKAI<br>HSSDEDEDDDDEEDFEDDDEWED | |
| CapZ-α1 | MADFEDRVSDEEKVRIAAKFITHAPPGEFNEVFNDVRLLL<br>NNDNLLREGAAHAFAQYNMDQFTPVKIEGYDDQVLITEH<br>GDLGNGRFLDPRNKISFKFDHLRKEASDPQPEDTESALKQ<br>WRDACDSALRAYVKDHYPNGFCTVYGKSIDGQQTIIACIE<br>SHQFQPKNFWNGRWRSEWKFTITPPTAQVAAVLKIQVHY<br>YEDGNVQLVSHKDIQDSVQVSSDVQTAKEFIKIIENAENE<br>YQTAISENYQTMSDTTFKALRRQLPVTRTKIDWNKILSYKI<br>GKEMQNA | Chicken, Expressed from pETDuet Vector (MCS2) |
| CapZ-β1 | GSEFMSDQQLDCALDLMRRLPPQQIEKNLSDLIDLVPSLC<br>EDLLSSVDQPLKIARDKVVGKDYLLCDYNRDGDSYRSPW<br>SNKYDPPLEDGAMPSARLRKLEVEANNAFDQYRDLYFEG<br>GVSSVYLWDLDHGFAGVILIKKAGDGSKKIKGCWDSIHV<br>VEVQEKSSGRTAHYKLTSTVMLWLQTNKTGSGTMNLGG<br>SLTRQMEKDETVSDSSPHIANIGRLVEDMENKIRSTLNEIY<br>FGKTKDIVNGLRSIDAIPDNQKYKQLQRELSQVLTQRQIYI<br>QPDN | Chicken, Expressed from pETDuet Vector (MCS2) |

#### Table S2

Detailed information on constructs used for cellular imaging.

| Construct | Sequence | Notes |
| --- | --- | --- |
| Nephrin | MWQLLLPTALLLLVSAGMRTEDLPKAVVFLEPQWYSVLE<br>KDSVTLKCQGAYSPEDNSTQWFHNESLISSQASSYFIDAA<br>TVNDSGEYRCQTNLSTLSDPVQLEVHIGWLLLQAPRWVF<br>KEEDPIHLRCHSWKNTALHKVTYLQNGKDRKYFHHNSDF<br>HIPKATLKDSGSYFCRGLVGSKNVSSETVNITITQGLAVSTI<br>SSFSPPGADPPRASALPAPPTGSALPDPQTASALPDPPAAS<br>ALPAALAVISFLLGLGLGVACVLARTHMGGSGGSGGSGG<br>SGGSHLYDEVERTFPPSGAWGPLYDEVQMGPWDLHWPE<br>DTFQDPRGIYDQVAGD | pHAGE vector containing the CD16 extracellular domain and CD7 transmembrane domain fused to human Nephrin residues 1174-1223. The Nephrin segment carries Y1183F and Y1210F mutations. |
| Nephrin-mNeonGreen | MWQLLLPTALLLLVSAGMRTEDLPKAVVFLEPQWYSVLE<br>KDSVTLKCQGAYSPEDNSTQWFHNESLISSQASSYFIDAA<br>TVNDSGEYRCQTNLSTLSDPVQLEVHIGWLLLQAPRWVF<br>KEEDPIHLRCHSWKNTALHKVTYLQNGKDRKYFHHNSDF<br>HIPKATLKDSGSYFCRGLVGSKNVSSETVNITITQGLAVSTI<br>SSFSPPGADPPRASALPAPPTGSALPDPQTASALPDPPAAS<br>ALPAALAVISFLLGLGLGVACVLARTHMGGSGGSGGSGG<br>SGGSHLYDEVERTFPPSGAWGPLYDEVQMGPWDLHWPE<br>DTFQDPRGIYDQVAGDPDPPVATMVSKGEEDNMASLPAT<br>HELHIFGSINGVDFDMVGQGTGNPNDGYEELNLKSTKGD<br>LQFSPWILVPHIGYGFHQYLPYPDGMSPFQAAMVDGSGY<br>QVHRTMQFEDGASLTVNYRYTYEGSHIKGEAQVKGTGFP<br>ADGPVMTNSLTAADWCRSKKTYPNDKTIISTFKWSYTTG<br>NGKRYRSTARTTYTFAKPMAANYLKNQPMYVFRKTELK<br>HSKTELNFKEWQKAFTDVMGMDELYK | pHAGE vector containing the CD16 extracellular domain and CD7 transmembrane domain fused to human Nephrin residues 1174-1223, followed by a C-terminal mNeonGreen tag. The Nephrin segment carries Y1183F and Y1210F mutations. |
| Nephrin-mScarlet-I | MWQLLLPTALLLLVSAGMRTEDLPKAVVFLEPQWYSVLE<br>KDSVTLKCQGAYSPEDNSTQWFHNESLISSQASSYFIDAA<br>TVNDSGEYRCQTNLSTLSDPVQLEVHIGWLLLQAPRWVF<br>KEEDPIHLRCHSWKNTALHKVTYLQNGKDRKYFHHNSDF<br>HIPKATLKDSGSYFCRGLVGSKNVSSETVNITITQGLAVSTI<br>SSFSPPGADPPRASALPAPPTGSALPDPQTASALPDPPAAS<br>ALPAALAVISFLLGLGLGVACVLARTHMGGSGGSGGSGG<br>SGGSHLYDEVERTFPPSGAWGPLYDEVQMGPWDLHWPE<br>DTFQDPRGIYDQVAGDPDPPVATMVSKGEAVIKEFMRFK<br>VHMEGSMNGHEFEIEGEGEGRPYEGTQTAKLKVTKGGPL<br>PFSWDILSPQFMYGSRAFIKHPADIPDYYKQSFPEGFKWER<br>VMNFEDGGAVTVTQDTSLEDGTLIYKVKLRGTNFPPDGP<br>VMQKKTMGWEASTERLYPEDGVLKGDIKMALRLKDGGR<br>YLADFKTTYKAKKPVQMPGAYNVDRKLDITSHNEDYTV<br>VEQYERSEGRHSTGGMDELYK | pHAGE vector containing the CD16 extracellular domain and CD7 transmembrane domain fused to human Nephrin residues 1174-1223, followed by a C-terminal mScarlet-I tag. The Nephrin segment carries Y1183F and Y1210F mutations. |
| Nck-mNeonGreen | MAEEVVVVAKFDYVAQQEQELDIKKNERLWLLDDSKSW<br>WRVRNSMNKTGFVPSNYVERKNSARKASIVKNLKDTLGI<br>GKVKRKPSVPDSASPADDSFVDPGERLYDLNMPAYVKFN<br>YMAEREDELSLIKGTKVIVMEKCSDGWWRGSYNGQVGW<br>FPSNYVTEEGDSPLGDHVGSLSEKLAAVVNNLNTGQVLH<br>VVQALYPFSSSNDEELNFEKGDVMDVIEKPENDPEWWKC<br>RKINGMVGLVPKNYVTVMQNNPLTSGLEPSPPQCDYIRPS<br>LTGKFAGNPWYYGKVTRHQAEMALNERGHEGDFLIRDSE<br>SSPNDFSVSLKAQGKNKHFKVQLKETVYCIGQRKFSTMEE<br>LVEHYKKAPIFTSEQGEKLYLVKHLSPDPPVATMVSKGEE<br>DNMASLPATHELHIFGSINGVDFDMVGQGTGNPNDGYEE<br>LNLKSTKGDLQFSPWILVPHIGYGFHQYLPYPDGMSPFQA<br>AMVDGSGYQVHRTMQFEDGASLTVNYRYTYEGSHIKGE<br>AQVKGTGFPADGPVMTNSLTAADWCRSKKTYPNDKTIIS<br>TFKWSYTTGNGKRYRSTARTTYTFAKPMAANYLKNQPM<br>YVFRKTELKHSKTELNFKEWQKAFTDVMGMDELYK | pHAGE vector containing human full length Nck1 tagged by a C-terminal mNeonGreen tag. |
| Nck-mScarlet-I | MAEEVVVVAKFDYVAQQEQELDIKKNERLWLLDDSKSW<br>WRVRNSMNKTGFVPSNYVERKNSARKASIVKNLKDTLGI<br>GKVKRKPSVPDSASPADDSFVDPGERLYDLNMPAYVKFN | pHAGE vector containing human full length Nck1 tagged by a C-terminal mScarlet-I tag. |

| | | |
| --- | --- | --- |
| | YMAEREDELSLIKGTKVIVMEKCSDGWWRGSYNGQVGW<br>FPSNYVTEEGDSPLGDHVGSLSEKLAAVVNNLNTGQVLH<br>VVQALYPFSSSNDEELNFEKGDVMDVIEKPENDPEWWKC<br>RKINGMVGLVPKNYVTVMQNNPLTSGLEPSPPQCDYIRPS<br>LTGKFAGNPWYYGKVTRHQAEMALNERGHEGDFLIRDSE<br>SSPNDFSVSLKAQGKNKHFKVQLKETVYCIGQRKFSTMEE<br>LVEHYKKAPIFTSEQGEKLYLVKHLSGGGGSGGGGSMVS<br>KGEAVIKEFMRFKVHMEGSMNGHEFEIEGEGEGRPYEGT<br>QTAKLKVTKGGPLPFSWDILSPQFMYGSRAFIKHPADIPD<br>YYKQSFPEGFKWERVMNFEDGGAVTVTQDTSLEDGTLIY<br>KVKLRGTNFPPDGPVMQKKTMGWEASTERLYPEDGVLK<br>GDIKMALRLKDGGRYLADFKTTYKAKKPVQMPGAYNVD<br>RKLDITSHNEDYTVVEQYERSEGRHSTGGMDELYK | |
| mNeonGreen-N-WASP | MVSKGEEDNMASLPATHELHIFGSINGVDFDMVGQGTGN<br>PNDGYEELNLKSTKGDLQFSPWILVPHIGYGFHQYLPYPD<br>GMSPFQAAMVDGSGYQVHRTMQFEDGASLTVNYRYTYE<br>GSHIKGEAQVKGTGFPADGPVMTNSLTAADWCRSKKTYP<br>NDKTIISTFKWSYTTGNGKRYRSTARTTYTFAKPMAANYL<br>KNQPMYVFRKTELKHSKTELNFKEWQKAFTDVMGMDEL<br>YKGGSGGSGGSGGSSSVQQQPPPPRRVTNVGSLLLTPQEN<br>ESLFTFLGKKCVTMSSAVVQLYAADRNCMWSKKCSGVA<br>CLVKDNPQRSYFLRIFDIKDGKLLWEQELYNNFVYNSPRG<br>YFHTFAGDTCQVALNFANEEEAKKFRKAVTDLLGRRQRK<br>SEKRRDPPNGPNLPMATVDIKNPEITTNRFYGPQVNNISHT<br>KEKKKGKAKKKRLTKADIGTPSNFQHIGHVGWDPNTGFD<br>LNNLDPELKNLFDMCGISEAQLKDRETSKVIYDFIEKTGG<br>VEAVKNELRRQAPPPPPPSRGGPPPPPPPPHNSGPPPPPARG<br>RGAPPPPPSRAPTAAPPPPPPSRPSVAVPPPPPNRMYPPPPP<br>ALPSSAPSGPPPPPPSVLGVGPVAPPPPPPPPPPPGPPPPPGL<br>PSDGDHQVPTTAGNKAALLDQIREGAQLKKVEQNSRPVS<br>CSGRDALLDQIRQGIQLKSVADGQESTPPTPAPTSGIVGAL<br>MEVMQKRSKAIHSSDEDEDEDDEEDFEDDDEWED | pHAGE vector containing human full-length N-WASP tagged by a N-terminal mNeonGreen tag. |
| HaloTag-N-WASP | MEIGTGFPFDPHYVEVLGERMHYVDVGPRDGTPVLFLHG<br>NPTSSYVWRNIIPHVAPTHRCIAPDLIGMGKSDKPDLGYFF<br>DDHVRFMDAFIEALGLEEVVLVIHDWGSALGFHWAKRNP<br>ERVKGIAFMEFIRPIPTWDEWPEFARETFQAFRTTDVGRKL<br>IIDQNVFIEGTLPMGVVRPLTEVEMDHYREPFLNPVDREPL<br>WRFPNELPIAGEPANIVALVEEYMDWLHQSPVPKLLFWG<br>TPGVLIPPAEAARLAKSLPNCKAVDIGPGLNLLQEDNPDLI<br>GSEIARWLSTLEISGGGSGGSGGSGGSSSVQQQPPPPRRVT<br>NVGSLLLTPQENESLFTFLGKKCVTMSSAVVQLYAADRN<br>CMWSKKCSGVACLVKDNPQRSYFLRIFDIKDGKLLWEQE<br>LYNNFVYNSPRGYFHTFAGDTCQVALNFANEEEAKKFRK<br>AVTDLLGRRQRKSEKRRDPPNGPNLPMATVDIKNPEITTN<br>RFYGPQVNNISHTKEKKKGKAKKKRLTKADIGTPSNFQHI<br>GHVGWDPNTGFDLNNLDPELKNLFDMCGISEAQLKDRET<br>SKVIYDFIEKTGGVEAVKNELRRQAPPPPPPSRGGPPPPPPP<br>PHNSGPPPPPARGRGAPPPPPSRAPTAAPPPPPPSRPSVAVP<br>PPPPNRMYPPPPPALPSSAPSGPPPPPPSVLGVGPVAPPPPPP<br>PPPPPGPPPPPGLPSDGDHQVPTTAGNKAALLDQIREGAQL<br>KKVEQNSRPVSCSGRDALLDQIRQGIQLKSVADGQESTPP<br>TPAPTSGIVGALMEVMQKRSKAIHSSDEDEDEDDEEDFED<br>DDEWED | pHAGE vector containing human full-length N-WASP tagged by a N-terminal HaloTag. |
| LifeAct-mNeonGreen | MGVADLIKKFESISKEEGDPPVATMVSKGEEDNMASLPAT<br>HELHIFGSINGVDFDMVGQGTGNPNDGYEELNLKSTKGD<br>LQFSPWILVPHIGYGFHQYLPYPDGMSPFQAAMVDGSGY<br>QVHRTMQFEDGASLTVNYRYTYEGSHIKGEAQVKGTGFP<br>ADGPVMTNSLTAADWCRSKKTYPNDKTIISTFKWSYTTG<br>NGKRYRSTARTTYTFAKPMAANYLKNQPMYVFRKTELK<br>HSKTELNFKEWQKAFTDVMGMDELYK | pEGFP-N1 vector containing LifeAct tagged by a C-terminal mNeonGreen. |
| F-tractin-3xmScarlet-I | MGMARPRGAGPCSPGLERAPRRSVGELRLLFEAGGSGSD<br>PPVATMVSKGEAVIKEFMRFKVHMEGSMNGHEFEIEGEG<br>EGRPYEGTQTAKLKVTKGGPLPFSWDILSPQFMYGSRAFI | pEGFP-N1 vector containing ITPKA tagged by a C-terminal 3xmScarlet-I. |

| | | |
| --- | --- | --- |
| | KHPADIPDYYKQSFPEGFKWERVMNFEDGGAVTVTQDTS<br>LEDGTLIYKVKLRGTNFPPDGPVMQKKTMGWEASTERLY<br>PEDGVLKGDIKMALRLKDGGRYLADFKTTYKAKKPVQM<br>PGAYNVDRKLDITSHNEDYTVVEQYERSEGRHSTGGMDE<br>LYQGGSGGMVSKGEAVIKEFMRFKVHMEGSMNGHEFEIE<br>GEGEGRPYEGTQTAKLKVTKGGPLPFSWDILSPQFMYGSR<br>AFIKHPADIPDYYKQSFPEGFKWERVMNFEDGGAVTVTQ<br>DTSLEDGTLIYKVKLRGTNFPPDGPVMQKKTMGWEASTE<br>RLYPEDGVLKGDIKMALRLKDGGRYLADFKTTYKAKKP<br>VQMPGAYNVDRKLDITSHNEDYTVVEQYERSEGRHSTGG<br>MDELYQGGSGGMVSKGEAVIKEFMRFKVHMEGSMNGHE<br>FEIEGEGEGRPYEGTQTAKLKVTKGGPLPFSWDILSPQFM<br>YGSRAFIKHPADIPDYYKQSFPEGFKWERVMNFEDGGAV<br>TVTQDTSLEDGTLIYKVKLRGTNFPPDGPVMQKKTMGWE<br>ASTERLYPEDGVLKGDIKMALRLKDGGRYLADFKTTYKA<br>KKPVQMPGAYNVDRKLDITSHNEDYTVVEQYERSEGRHS<br>TGGMDELYK | |
| LifeAct-mScarlet3 | MGVADLIKKFESISKEEGDPPVATMDSTEAVIKEFMRFKV<br>HMEGSMNGHEFEIEGEGEGRPYEGTQTAKLRVTKGGPLP<br>FSWDILSPQFMYGSRAFTKHPADIPDYWKQSFPEGFKWER<br>VMNFEDGGAVSVAQDTSLEDGTLIYKVKLRGTNFPPDGP<br>VMQKKTMGWEASTERLYPEDVVLKGDIKMALRLKDGGR<br>YLADFKTTYRAKKPVQMPGAFNIDRKLDITSHNEDYTVV<br>EQYERSVARHSTGGSGGSLYK | pEGFP-N1 vector containing LifeAct tagged by a C-terminal mScarlet3. |

### Table S3

Reporter combinations used for cellular ASP condensate imaging

| Figure | Lentiviral reporter(s) [Selection] | Transient reporter(s) | Notes |
| --- | --- | --- | --- |
| Figure 1B | Nephrin [Puro]<br>mNeonGreen-N-WASP [NeoR] | None | Nephrin was visualized by Alexa 568-labeled antibody; F-actin was stained with phalloidin-Atto647N |
| Figure 1C | Nephrin [Puro]<br>mNeonGreen-N-WASP [NeoR] | None | Nephrin was visualized by CF647-labeled antibody; Nck was detected by DyLight405 immunostaining; F-actin was stained with phalloidin-CF568. |
| Figures 1D and 1E | Nephrin [Puro]<br>Nck-mNeonGreen [BSD] | LifeAct-mScarlet3<br>HaloTag-N-WASP | N-WASP was labeled with JF646 HaloTag ligand. |
| Figure 1G | Nephrin [Puro]<br>mNeonGreen-N-WASP [NeoR] | None | Nephrin was visualized by CF647-labeled antibody; Nck was detected by DyLight405 immunostaining; F-actin was stained with phalloidin-CF568. |
| Figure 1H | Nephrin [Puro]<br>mNeonGreen-N-WASP [NeoR] | None | Nephrin was visualized by CF647-labeled antibody; Nck was detected by DyLight405 immunostaining; F-actin was stained with phalloidin-CF568. |
| Figure 2B | Nephrin [Puro]<br>mNeonGreen-N-WASP [NeoR] | Nck-mScarlet-I | F-actin was stained with phalloidin-Atto647N. |
| Figure 2F | Nephrin [Puro]<br>mNeonGreen-N-WASP [NeoR] | None | Nephrin was visualized by CF647-labeled antibody; Nck was detected by DyLight405 immunostaining; F-actin was stained with phalloidin-CF568. |
| Figure S1B | Nephrin [Puro] | HaloTag-N-WASP<br>LifeAct-mNeonGreen | Nck was detected by DyLight405 immunostaining.<br>N-WASP was labeled with JF585 HaloTag ligand. |
| Figure S2B | Nephrin-mNeonGreen [Puro] | F-tractin-3xmScarlet-I | |
| Figure S2C | Nephrin-mScarlet-I [BSD] | LifeAct-mNeonGreen | |
| Figure S2D | Nephrin [Puro] | LifeAct-mNeonGreen | Nephrin was visualized by STAR OR-labeled antibody |
| Figure S2E | Nephrin-mNeonGreen [Puro] | F-tractin-3xmScarlet-I | |

### Table S4

Biochemical conditions for dSTORM-guided measurements on templated Nck condensates and other imaging.

| Figure(s) | Assay | Client | Fluorophore and labeled fraction | Additional components | Incubation time before imaging | Buffer |
|---|---|---|---|---|---|---|
| Figure 2F | Morphology comparison | BPVCA (100 nM) | Cy3B, 1% | 1 μM G-actin with 5% HiLyte488-labeled; 6 nM Arp2/3; 6 nM CapZ | 10 min | Actin buffer |
| Figures 3C–E | Endpoint accumulation | BPVCA (100 nM) | Cy3B, 1% | 1 μM G-actin with 5% HiLyte488-labeled; 6 nM Arp2/3; 18 nM CapZ | 10 min | Actin buffer |
| Figure 2C | Flow-in recruitment | BPVCA (100 nM) | Cy3B, 100% | | Imaging started before solution exchange | Recruitment buffer |
| Figure 2D | Endpoint accumulation | BPVCA (100 nM)<br>BSA (100 nM) | Cy3B, 1% | | 10 min | Recruitment buffer |
| Figure 2E | N-WASP dissociation | BPVCA (100 nM) | Cy3B, 1% | | Imaging started before solution exchange | Recruitment buffer |
| Figures 4B and 4C | Apparent dwell time | BPVCA (100 nM) | Cy3B, 1% | | 10 min | Recruitment buffer |
| Figures 4D and 4E, Figure S7B | Binding frequency | BPVCA (100 nM) | Cy3B, 1% | | 10 min | Recruitment buffer |
| Figures S5C–E | Flow-in recruitment | BPVCA (100 nM) | Cy3B, 100% | | Imaging started before solution exchange | Recruitment buffer |
| Figures S6C and S6D | Equilibrium occupancy | BPVCA (100 nM) | Cy3B, 100% | | 10 min | Recruitment buffer |
| Figure S7C | Binding frequency | PVCA (100 nM) | Cy3B, 1% | | 10 min | Recruitment buffer |
| Figure S7D | Binding frequency | BPVCA (1, 10, 50, and 100 nM) | Cy3B, 1% | | 10 min | Recruitment buffer |
| Figure S7E | Flow-in recruitment | BPVCA (100 nM) | Cy3B, 100% | | Imaging started before solution exchange | Recruitment buffer |
| Figures 5A–C | Dual-color co-detection | Cy3B-BPVCA (50 nM)<br>Atto488-BPVCA (50 nM) | Cy3B, 70%<br>Atto488, 70% | | 10 min | Recruitment buffer |
| Figures 5D and 5E; Figures 6C, 6D, 6G, and 6H, Figures 7C–E | Trajectory-based spatial sampling | BPVCA and its variants (20 nM) | Cy3B, 1% | | 10 min | Recruitment buffer |
| Figures 6E, 6F, 6I, and 6J | Binding frequency | BPVCA variants (100 nM) | Cy3B, 1% | | 10 min | Recruitment buffer |

### Table S5

Fluorescence imaging modalities and image-processing methods.

| Figure(s) | Signal | Imaging modality | Processing / reconstruction |
| --- | --- | --- | --- |
| Figure 1B | All channels | TIRF-SIM | OMX SIM reconstruction |
| Figure 1C | All channels | TIRF-SIM | OMX SIM reconstruction; classification |
| Figure 1D | All channels | Conventional TIRF | Sparse deconvolution |
| Figure 1E | All channels | Conventional TIRF | No additional processing |
| Figure 1G | Nephrin | dSTORM | ThunderSTORM reconstruction; center-aligned condensate averaging |
| Figure 1H | Nephrin | dSTORM | ThunderSTORM reconstruction; center-aligned condensate averaging; classification |
| | Nck, N-WASP and F-actin | Conventional TIRF | SoftWoRx deconvolution; center-aligned condensate averaging; classification |
| Figure 2B | All channels | TIRF-SIM | OMX SIM reconstruction |
| Figure 2F | All channels | Conventional TIRF | SoftWoRx deconvolution |
| Figure 3B | Templated Nck condensate overview | dSTORM | Maximum-intensity projection of the raw dSTORM frames |
| | Templated Nck condensate | dSTORM | ThunderSTORM reconstruction |
| | N-WASP and F-actin | Single-molecule TIRF | ThunderSTORM reconstruction |
| Figure 3C | Templated Nck condensate | dSTORM | ThunderSTORM reconstruction; center-aligned condensate averaging |
| | N-WASP and F-actin | Single-molecule TIRF | ThunderSTORM reconstruction; center-aligned condensate averaging |
| Figures 3D and 3E | Templated Nck condensate | dSTORM | ThunderSTORM reconstruction |
| | N-WASP and F-actin | Single-molecule TIRF | Endpoint accumulation analysis |
| Figure S1B | All channels | TIRF-SIM | OMX SIM reconstruction |
| Figures S2B–D | Nephrin and F-actin | TIRF-SIM | OMX SIM reconstruction; center-aligned condensate averaging |
| Figure S2E | Nephrin and F-actin | Conventional TIRF | No additional processing |
| | Nephrin and F-actin | TIRF-SIM | OMX SIM reconstruction; Hessian SIM reconstruction; HiFi-SIM reconstruction |
| Figure S3B | All channels | Conventional TIRF | No additional processing |
| Figure 2C | All channels | Conventional TIRF | SoftWoRx deconvolution |
| Figure 2D | Templated Nck condensate | Single-molecule TIRF | ThunderSTORM reconstruction |
| | N-WASP and BSA | Single-molecule TIRF | ThunderSTORM reconstruction |
| Figure 2E | N-WASP | Conventional TIRF | No additional processing |
| Figures S3D–G | Templated Nck condensate | Conventional TIRF | No additional processing |
| Figure 4B | Templated Nck condensate | dSTORM | ThunderSTORM reconstruction |
| | N-WASP | Single-molecule TIRF | Trajectory linking and mean apparent dwell-time analysis |
| Figures 4D, 4E, 6E, and 6I, Figure S5B, Figures S7C and S7D | Templated Nck condensate | dSTORM | ThunderSTORM reconstruction |
| | N-WASP | Single-molecule TIRF | Binding-event frequency analysis |
| Figures S5D and S5E | Templated Nck condensate | dSTORM | ThunderSTORM reconstruction |
| | N-WASP | Conventional TIRF | No additional processing; N-WASP recruitment analysis |
| Figures S6C and S6D | Templated Nck condensate | dSTORM | ThunderSTORM reconstruction |
| | N-WASP | TIRF-SIM | Direct-SIM reconstruction |
| Figures 5B and 5C | Templated Nck condensate | dSTORM | ThunderSTORM reconstruction |
| | N-WASP | Single-molecule TIRF | Dual-color analysis of N-WASP co-detection |
| Figures 5D, 5E, 6C, 6D, 6G, and 6H, Figures 7C–E | N-WASP | Single-molecule TIRF | Measurement of the spatial range sampled |

| | | | |
|---|---|---|---|
| Figure S7B | Templated Nck condensate | dSTORM | ThunderSTORM reconstruction; center-aligned condensate averaging |
| | N-WASP | Single-molecule TIRF | Radius-normalized binding-event positions analysis |
| Figure S7E | Templated Nck condensate | dSTORM | ThunderSTORM reconstruction |
| | N-WASP | Single-molecule TIRF | No additional processing |

Conventional TIRF denotes intensity-based fluorescence imaging. Single-molecule TIRF denotes TIRF imaging performed with an additional beam condenser inserted into the excitation path to increase irradiance at the sample plane and enable single-molecule detection. dSTORM denotes photoswitching-based single-molecule localization microscopy of Alexa Fluor 647– or CF647-labeled condensate markers. TIRF-SIM denotes structured illumination imaging in which nine raw images acquired at three phases and three orientations are reconstructed into a single super-resolution image.

### Table S6

Parameters used in RSA modeling.

| Parameter | Symbol | Value or range | Units | Notes |
|---|---|---|---|---|
| **Minimal RSA: baseline model. Figures 5F–I and Figure S8** | | | | |
| Reference client exclusion diameter | $D_e$ | 1 | dimensionless | |
| Relative collector diameter | $D_c/D_e$ | 0.3-20 | dimensionless | 30 logarithmically spaced sizes |
| Client exclusion barrier | $E_e$ | 7 | $k_BT$ | per overlapping neighbor |
| Arrival rate | $\lambda_0$ | 52 | $\text{s}^{-1}$ | reference rate at $D_c/D_e = 1$ |
| Client lateral diffusion coefficient | $D_{2D}$ | 0.0925 | $D_e^2/s$ | |
| Bulk dissociation rate | $k_{\text{off}}$ | 1 | $\text{s}^{-1}$ | |
| Boundary-layer width | $w_{\text{edge}}/D_e$ | 0.0385 | dimensionless | |
| Additional boundary dissociation rate | $k_{\text{edge}}$ | 0.2 | $\text{s}^{-1}$ | |
| Simulation time step | $\Delta t$ | 0.02 | s | |
| Equilibration period | | 300 | s | |
| Measurement window | | 60 | s | |
| Independent simulations | | 100 | | per collector size |
| **Minimal RSA: parameter sensitivity. Figure S9A** | | | | |
| Relative collector diameter | $D_c/D_e$ | 0.3-5 | dimensionless | 50 logarithmically spaced sizes |
| Simulation time step | $\Delta t$ | 0.001 | s | |
| Relative arrival rate | $\lambda/\lambda_0$ | 0.01, 0.05, 0.25, 1.25, 6.25 | dimensionless | $\lambda_0 = 52\ \text{s}^{-1}$ |
| Relative bulk dissociation rate | $k_{\text{off}}/k_{\text{off},0}$ | 0.25, 0.5, 1, 2.5, 5 | dimensionless | $k_{\text{off},0} = 1\ \text{s}^{-1}$ |
| Boundary-layer width | $w_{\text{edge}}/D_e$ | 0, 0.0192, 0.0481, 0.0769, 0.1538 | dimensionless | $D_e = 1$ |
| Relative boundary dissociation rate | $k_{\text{edge}}/k_{\text{off}}$ | 0, 0.2, 1, 2, 5 | dimensionless | $k_{\text{off}} = 1\ \text{s}^{-1}$ |
| **Dual-color microscope readout. Figure 5K and Figures S9E and S9F** | | | | |
| Relative collector diameter | $D_c/D_e$ | 0.30-20 | | 50 logarithmically spaced sizes |
| RSA simulation time step | $\Delta t$ | 0.02 | s | |
| Simulated frame interval | $\Delta t_{\text{frame}}$ | 0.1 | s | |
| Cy3B assignment probability | | 0.35 | | |
| Atto488 assignment probability | | 0.35 | | |
| Unlabeled probability | | 0.3 | | |
| Detection probability | $P_{\text{det}}$ | 1 | | each channel |
| Photobleaching rate | $k_{\text{bleach}}$ | 0 | $\text{s}^{-1}$ | |
| Detection-efficiency scan | $P_{\text{det}}$ | 1.0, 0.8, 0.6, 0.4 | | each channel |
| Photobleaching-rate scan | $k_{\text{bleach}}$ | 0, 1, 2, 4 | $\text{s}^{-1}$ | |
| Independent simulations | | 100 | | per collector size |
| **Finite, mobile Nck model. Figures S9B–D** | | | | |
| Reference client exclusion diameter | $D_e$ | 1 | dimensionless | |
| Relative collector diameter | $D_c/D_e$ | 0.3-5 | | 30 logarithmically spaced sizes |
| Client exclusion barrier | $E_e$ | 7 | $k_BT$ | per overlapping neighbor |
| Nck areal density | $\rho_{\text{Nck}}$ | 27.04 | $D_e^{-2}$ | |
| Nck hard-core radius | $r_{\text{Nck}}$ | 0.0481 | $D_e$ | |
| Nck attraction range | $w_{\text{Nck}}$ | 0.0385 | $D_e$ | beyond hard-core contact |
| Nck attraction depth | $\varepsilon_{\text{Nck}}$ | 1 | $k_BT$ | |
| Nck diffusion coefficient | $D_{\text{Nck}}$ | 0.1849 | $D_e^2/\text{s}$ | |
| Nck-client binding reach | $r_{\text{bind}}$ | 0.1923 | $D_e$ | |
| Available SH3 sites per Nck | | 3 | | |
| Client lateral diffusion coefficient | $D_{2D}$ | 0.0925 | $D_e^2/\text{s}$ | |
| Arrival rate | $\lambda_0$ | 52 | $\text{s}^{-1}$ | reference rate at $D_c/D_e = 1$ |
| Client dissociation rate | $k_{\text{off}}$ | 1 | $\text{s}^{-1}$ | |
| Boundary-associated dissociation | $k_{\text{edge}}$ | 0 | $\text{s}^{-1}$ | |
| Reaction time step | $\Delta t$ | 0.01 | s | |
| Nck Brownian substep | $\Delta t_{\text{Nck}}$ | 0.002 | s | |

| | | | | |
|---|---|---|---|---|
| Equilibration period | | 300 | s | |
| Measurement window | | 60 | s | |
| Initial Nck relaxation | | 20 | | Monte Carlo sweeps |
| Independent Nck configurations | | 20 | | per collector size |
| Kinetic replicates | | 5 | | per Nck configuration |
| **Core-ring model. Figure 7G and Figure 7F** | | | | |
| Reference inner-core diameter | $D_{\text{core}}$ | 1 | dimensionless | |
| Relative collector diameter | $D_c/D_{\text{core}}$ | 0.4-6.4 | dimensionless | 50 logarithmically spaced sizes |
| Inner-core barrier | $E_{\text{core}}$ | 7 | $k_BT$ | |
| Reference outer-ring width | $w_{\text{ring}}/D_{\text{core}}$ | 0.375 | dimensionless | used for $E_{\text{ring}}$ scan |
| Reference outer-ring barrier | $E_{\text{ring}}$ | 3 | $k_BT$ | used for $w_{\text{ring}}$ scan |
| Outer-ring-width scan | ${}_{\text{ring}}/D_{\text{core}}$ | 0, 0.125, 0.25, 0.5 | dimensionless | $E_{\text{ring}} = 3$ |
| Outer-ring-barrier scan | $E_{\text{ring}}$ | 2, 3, 4, 7 | $k_BT$ | $w_{\text{ring}}/D_{\text{core}} = 0.375$ |
| Arrival reference rate | $\lambda_0$ | 40 | $\text{s}^{-1}$ | reference rate at $D_c/D_{core} = 1$ |
| Client lateral diffusion coefficient | $D_{2D}$ | 0.15625 | $D_{\text{core}}^2/s$ | |
| Bulk dissociation rate | $k_{\text{off}}$ | 1 | $\text{s}^{-1}$ | |
| Boundary-layer width | $w_{\text{edge}}/D_{\text{core}}$ | 0.05 | dimensionless | |
| Additional boundary dissociation rate | $k_{\text{edge}}$ | 0.2 | $\text{s}^{-1}$ | |
| Simulation time step | $\Delta t$ | 0.001 | s | |
| Equilibration period | | 300 | s | |
| Measurement window | | 60 | s | |
| Independent simulations | | 100 | | per size and parameter condition |

Values are baseline values unless otherwise indicated.

### Supplemental discussion

#### Relation between association-event frequency, complex lifetime, and occupancy

For a simple reversible macromolecular binding reaction,

$$P + S \rightleftharpoons PS$$

equilibrium occupancy can be described by the distribution of $S$ between its free and complexed states. If $\theta$ denotes the fraction of $S$ present in the $PS$complex, then

$$\theta = \frac{[PS]}{[S_{\text{free}}] + [PS]}$$

and

$$\frac{\theta}{1 - \theta} = \frac{[PS]}{[S_{\text{free}}]} = \frac{k_{\text{on}}[P]}{k_{\text{off}}} = \frac{[P]}{K_d}$$

Thus, equilibrium occupancy and $K_d$ can be determined from the relative populations of free and complexed species without separately resolving the microscopic association and dissociation rate constants.

The same occupancy can be obtained by accounting for individual binding events. Suppose that $M$ successful association events occur during an observation period $T$. The observed association-event frequency is then $\lambda = M/T$. If the $i$th complex persists for a time $\tau_i$, the total time for which the binding site is occupied is $\sum_{i=1}^{M} \tau_i$. The fractional occupancy is therefore

$$\theta = \frac{1}{T} \sum_{i=1}^{M} \tau_i = \frac{M}{T} \left( \frac{1}{M} \sum_{i=1}^{M} \tau_i \right) = \lambda \tau$$

where

$$\tau = \frac{1}{M}\sum_{i=1}^{M} \tau_i$$

is the mean complex lifetime. Thus, the equilibrium distribution between free and bound states and the product of association-event frequency and complex lifetime provide two descriptions of the same occupancy.

This accounting extends to a condensate that can contain multiple bound molecules and need not consist of independent binding sites. Let $N_{\text{bound}}(t)$ be the number of N-WASP molecules bound to a condensate at time $t$, $\lambda$ the frequency of successful entries into the condensate-bound population, and $\tau$ their mean residence time. Over a sufficiently long observation period,

$$\langle N_{\text{bound}} \rangle = \frac{1}{T}\int_0^T N_{\text{bound}}(t)\,dt = \frac{1}{T}\sum_{i=1}^{M} \tau_i = \lambda\tau$$

Here, $\lambda$ is the frequency of successful entries into the condensate-bound population and $\tau$ is their mean residence time. This relationship does not require independent binding sites, Poisson arrival, or a single elementary association reaction. In its general stationary form, it is Little’s law [33, 34]. Little’s original proof likewise relates occupancy, arrival frequency, and residence time without specifying the processes that produce them.

For N-WASP recruitment, successful entry can depend on diffusion to the condensate, access to Nck-binding configurations, multivalent engagement, and exclusion by already bound molecules. We therefore applied the stationary relationship without assigning the observed binding frequency to a single microscopic $k_{\text{on}}$. Within condensate-size bin $b$, the kinetically calculated N-WASP occupancy was

$$L_{\text{calc},b} \propto \overline{\lambda_{obs,b}} \times \overline{\tau_{\text{obs},b}}$$

where $\overline{\lambda_{obs,b}}$ and $\overline{\tau_{\text{obs},b}}$ are the observed binding frequency and apparent dwell time, respectively (see STAR Methods). An independent fluorescence-based N-WASP occupancy measurement (see STAR Methods) was calculated as

$$F_{direct,b} = \frac{1}{N_b} \sum_{i=1}^{N_b} F_i$$

Because the two measurements used different labeling fractions, detection schemes, and arbitrary scales, their absolute magnitudes were not expected to match. We therefore compared their normalized size-dependent profiles. The close agreement between these independently acquired profiles indicates that the size dependence reconstructed from single-molecule binding kinetics reflects the equilibrium N-WASP accumulation measured directly by fluorescence, rather than an assay-specific readout.

#### Interpretation of trajectory Rg and its relation to the functional exclusion zone

Trajectory $R_g$ provides an experimental measure of the lateral spatial range sampled by an individual condensate-bound N-WASP molecule over the observation window. For each trajectory, $R_g$ was calculated relative to the mean trajectory position as described above. Because these measurements were performed on condensates with equivalent diameters of at least 100 nm, the analysis substantially reduces the possibility that the measured spatial range is imposed by confinement within small condensates. The substantially smaller $R_g$ measured for immobilized Cy3B further shows that localization uncertainty alone cannot account for the spatial range sampled by bound N-WASP.

Trajectory Rg should not be interpreted as a static structural radius of N-WASP. The measured distribution can reflect conformational sampling by the disordered protein, motion among Nck-binding configurations, lateral movement on the condensate surface, and localization uncertainty. It therefore represents an operational measure of the spatial range sampled by a bound client on the timescale of the measurement rather than a rigid molecular boundary.

The spatial range measured by trajectory $R_g$ and the functional exclusion zone are related but distinct quantities. Trajectory $R_g$ describes the distribution sampled by a single bound molecule, whereas the exclusion zone describes how the presence of one bound molecule reduces access of another. For flexible polymers, such pairwise interactions are generally soft, with an effective interaction range set by, but not numerically identical to, the dimensions of the underlying conformational ensemble [60]. Likewise, exclusion by disordered chains can reflect an insertion free-energy penalty associated with restricting their conformational space rather than a hard steric boundary [51].

Consistent with a relationship between these scales, increasing N-WASP tail length increased trajectory $R_g$ and shifted the binding-frequency transition to larger condensates. However, the transition size is not expected to equal trajectory $R_g$ numerically. $R_g$ is a radius-like measure of spatial distribution sampled by a single client, whereas transition size is a diameter that reflects the emergence of multi-client occupancy in a finite condensate or collector. Across the N-WASP variants examined here, trajectory $R_g$ ranged from 18.2 to 25.3 nm, whereas the corresponding transition diameters ranged from 35.0 to 65.8 nm. When transition size is expressed as condensate radius, the transition occurs at approximately 0.96–1.32 $R_g$ across these variants (**Figure 7A and Figure 7B**). The exact quantitative relationship between these two measures is not known. Several effects could contribute to the difference between these scales. First, pairwise exclusion may reflect steric and conformational constraints involving both the bound and incoming molecules, rather than the spatial sampling of either molecule alone [60]. Second, N-WASP engages Nck through multiple SH3–PRM interactions [4, 5], and a bound molecule could thereby restrict the availability or configurations of nearby Nck-binding sites accessible to a second client. Such effects could extend functional exclusion beyond the spatial range directly captured by trajectory $R_g$. The present measurements therefore establish that spatial sampling and transition size covary, but do not define a unique quantitative mapping between the two scales.

The charge perturbations further indicate that spatial extent alone does not fully specify exclusion. Increasing tail charge altered transition sharpness with comparatively little change in trajectory $R_g$ or transition position, consistent with a change in the energetic penalty for nearby client insertion rather than a large change in exclusion range. This distinction motivated the core-ring model, in which exclusion range and exclusion strength were varied independently.

Accordingly, trajectory $R_g$ was used as an independently measured spatial scale for comparing client variants, rather than as a direct measurement of the exclusion radius. Normalization by condensate radius/$R_g$ therefore tests whether recruitment is governed by a common relative length scale; the location of the transition on this axis need not be exactly one and should not be interpreted as an exact close-packing threshold.

#### Interpretation of dual-color co-detection as a readout of multi-molecule occupancy

For each condensate-size bin $b$, dual-color co-detection was calculated as

$$P_{\text{dual},b} = \frac{N_{\text{both},b}}{N_{\text{any},b}},$$

where $N_{\text{both},b}$ is the number of condensate observations in which both colors were detected in the same frame and $N_{\text{any},b}$ is the number in which at least one color was detected. Conditioning on $N_{\text{any},b}$ excludes observations without detectable N-WASP and asks, among detectably occupied condensates, how frequently molecules from both labeled populations were simultaneously present.

Cy3B- and Atto488-labeled N-WASP were prepared as separate molecular populations and mixed at equal concentrations. Because an individual N-WASP molecule can carry only one fluorophore, simultaneous detection of both colors on the same condensate requires at least two N-WASP molecules to be present at the same time. Dual-color co-detection is therefore a sufficient indicator of multi-molecule occupancy.

However, dual-color detection nevertheless underestimates the true prevalence of multi-molecule occupancy even if every N-WASP molecule is fluorescently labeled. With equal Cy3B- and Atto488-labeled populations, two simultaneously bound N-WASP molecules have a 50% probability of carrying the same fluorophore and would therefore appear single-positive. Higher-order occupancy states are progressively more likely to contain both colors. Thus, the two-color readout preferentially misses the low-order multi-molecule states that first appear near the onset of multi-occupancy, causing the apparent co-detection transition to occur at a larger condensate size than the underlying transition into states containing two or more N-WASP molecules.

Incomplete labeling in the experiments further increases this underestimate (**Figure 5C**). Each N-WASP preparation was approximately 70% labeled, corresponding to probabilities of 0.35 for Cy3B, 0.35 for Atto488, and 0.30 for an unlabeled molecule. Unlabeled molecules can participate in multi-molecule occupancy without contributing fluorescence, further reducing the probability that a multi-N-WASP state is scored as dual-color. For example, for an underlying two-molecule state, only 24.5% of all molecular configurations contain one Cy3B-labeled and one Atto488-labeled molecule; among observations containing at least one detectable fluorophore, this corresponds to approximately 27% being scored as dual-color.

Microscope-like RSA simulations reproduced these detection effects. Conversion of the underlying simulated occupancy states into a two-color readout shifted the transition toward larger collector sizes (**Figure S9E and Figure 5K**), and reducing labeling efficiency produced an additional rightward shift without altering the underlying RSA occupancy (**Figure S9F**). Thus, both the two-color detection scheme itself and incomplete fluorescent labeling cause the experimentally observed co-detection curve to underestimate low-order multi-molecule occupancy.

Accordingly, dual-color co-detection ($P_{\mathrm{dual},b}$) does not report the absolute fraction of condensates containing two or more N-WASP molecules and does not determine molecular stoichiometry. Rather, it provides a conservative experimental readout of the emergence of multi-N-WASP occupancy. These detection effects likely contribute to the transition in Figure 5C occurring at somewhat larger condensate sizes than the recruitment and binding-frequency transitions in Figures 3D and 3E and Figure 4E.

### Materials and Methods

#### The Methods Details includes:

- Generation of protein and cell reagents
- Studies of cellular ASP condensates
- Preparation and characterization of templated Nck condensates
- General procedures for correlative dSTORM measurements
- Assay-specific correlative measurements on templated Nck condensates
- Modeling N-WASP binding to finite condensates
- Computational and quantitative analyses
- Statistical analysis, software, and reproducibility

#### Generation of protein and cell reagents

This section describes the production of recombinant proteins and cellular reagents used in this study. Purified protein constructs are summarized in **Table S1**, and constructs used for expression in cells are summarized in **Table S2**.

##### Protein expression and purification

*Protein array component A:*

The protein-array component A was derived from the binary p6m protein lattice described previously [31]. BL21(DE3) cells expressing 6xHis-MBP-A were collected by centrifugation and lysed by cell disruption (Emulsiflex-C5, Avestin) in 25 mM Tris-HCl pH 8.0, 150 mM NaCl, 5 mM β-mercaptoethanol (βME), 1 mM PMSF, 1 μg/ml antipain, 1 μg/ml benzamidine, 1 μg/ml leupeptin, and 1 μg/ml pepstatin. Clarified lysate was applied to Ni-NTA resin (Qiagen), washed with 25 mM Tris-HCl (pH 8.0), 150 mM NaCl, and 5 mM imidazole, and eluted with 25 mM Tris-HCl (pH 8.0), 150 mM NaCl, and 300 mM imidazole. The eluate was further purified using amylose resin (NEB). The 6xHis-MBP tag was removed by 6xHis-TEV protease treatment overnight at 4°C. The cleavage reaction was then passed over Ni-NTA resin to remove the 6xHis-MBP tag, uncleaved protein, and other His-tagged components. Tag-free component A was collected from the flow-through. Component A was further purified by size-exclusion chromatography using a Superdex 75 column (Cytiva) equilibrated in 25 mM Tris-HCl pH 7.4, 150 mM NaCl, and 5% glycerol. Purified protein was concentrated, flash frozen in liquid nitrogen, and stored at –80°C.

*Protein array component B–SpyCatcher:*

The protein-array component B was derived from the binary p6m protein lattice described previously [31]. BL21(DE3) cells expressing 6xHis-MBP-SUMO-SpyCatcher-B were collected by centrifugation and lysed by cell disruption (Emulsiflex-C5, Avestin) in 25 mM Tris-HCl (pH 8.0), 200 mM NaCl, 5 mM βME, 1 mM PMSF, 1 μg/ml antipain, 1 μg/ml benzamidine, 1 μg/ml leupeptin, and 1 μg/ml pepstatin. Clarified lysate was applied to Ni-NTA resin, washed with 25 mM Tris-HCl (pH 8.0), 200 mM NaCl, and 1 mM imidazole, and eluted with 25 mM Tris-HCl (pH 8.0), 150 mM NaCl, and 200 mM imidazole. The eluate was further applied to amylose affinity resin. The resin was washed with 25 mM Tris-HCl (pH 8.0) and 150 mM NaCl, and bound protein was eluted with 25 mM Tris-HCl (pH 8.0), 150 mM NaCl, 10 mM maltose, and 5 mM TCEP. The 6xHis-MBP-SUMO tag was removed by 6xHis-Ulp1 protease treatment overnight at 4°C. The cleavage reaction was then passed twice over nickel affinity resin to remove the 6xHis-MBP-SUMO tag, uncleaved protein, and other His-tagged components. Tag-free SpyCatcher-B was collected from the flow-through.

*B–SpyCatcher/SpyTag–Nck conjugate:*

BL21(DE3) cells expressing 6xHis-MBP-SUMO-Nck-SpyTag were lysed and purified by nickel affinity chromatography and amylose affinity chromatography as described above. Purified 6xHis-MBP-SUMO-Nck-SpyTag was incubated with a twofold molar excess of SpyCatcher-B overnight at 4°C to generate the B–SpyCatcher/SpyTag–Nck conjugate. Near-complete conversion of Nck-SpyTag to the conjugate was confirmed by Coomassie-stained SDS-PAGE. The reaction mixture was then applied sequentially to nickel affinity resin and amylose affinity resin to remove unreacted SpyCatcher-B and enrich the conjugated product through the 6xHis-MBP-SUMO tag on Nck. The bound conjugate was treated with 6xHis-Ulp1 protease overnight at 4°C. The cleavage reaction was then passed twice over nickel affinity resin to remove the 6xHis-MBP-SUMO tag, uncleaved protein, and other His-tagged components. Tag-free B–SpyCatcher/SpyTag–Nck conjugate was collected from the flow-through. The conjugate was further purified by size-exclusion chromatography using a Superdex 200 column (Cytiva) equilibrated in 20 mM Tris-HCl (pH 8.0), 150 mM NaCl, 1 mM DTT, and 5% glycerol. Purified protein was concentrated, flash frozen in liquid nitrogen, and stored at –80°C.

*N-WASP and N-WASP Variants:*

N-WASP-derived BPVCA and PVCA contained a single native cysteine within the VCA region, corresponding to residue 167 of the BPVCA construct and residue 155 of the PVCA construct. For site-specific labeling of the other constructs, this native cysteine was replaced, and a single cysteine was introduced at the C terminus of BP, BPVC, BPVCVC, BPVCCA and BPVCAA, at the N terminus of $_{Cys}$BPVCA, or at the junction between the BP and VCA regions of BP$_{Cys}$VCA. See **Table S1** for details.

N-WASP-derived proteins were expressed as 6xHis-MBP-SUMO fusion proteins in BL21(DE3) cells. Cells were collected by centrifugation and lysed by cell disruption (Emulsiflex-C5, Avestin) in 25 mM Tris-HCl pH 8.0, 300 mM KCl, 5 mM βME, 1 mM PMSF, 100 μM antipain, 1 mM benzamidine, 100 μM leupeptin, and 1 μM pepstatin. Clarified lysate was applied to Ni-NTA resin, washed with 25 mM Tris-HCl pH 8.0, 200 mM NaCl, and 1 mM imidazole, and eluted with 25 mM Tris-HCl pH 8.0, 150 mM NaCl, and 200 mM imidazole. The eluate was further applied to amylose affinity resin. The resin was washed with 25 mM Tris-HCl pH 8.0 and 150 mM NaCl, and bound protein was eluted with 25 mM Tris-HCl pH 8.0, 150 mM NaCl, 10 mM maltose, and 5 mM TCEP. The 6xHis-MBP-SUMO tag was removed by 6xHis-Ulp1 protease treatment overnight at 4°C. The cleavage reaction was then passed twice over Ni-NTA resin to remove the 6xHis-MBP-SUMO tag, uncleaved protein, and other His-tagged components. The tag-free N-WASP-derived protein was collected from the flow-through.

BPVCA, BPVCCA, BPVCAA, $_{Cys}$BPVCA, and BP$_{Cys}$VCA were further purified by anion-exchange chromatography using Source 15Q resin (Cytiva), followed by cation-exchange chromatography using Source 15S resin (Cytiva). BP, BPVC, and BPVCVC were further purified by cation-exchange chromatography using Source 15S resin (Cytiva). PVCA was further purified by anion-exchange chromatography using Source 15Q resin (Cytiva). In all cases, fractions containing the desired protein were pooled, concentrated, and further purified by size-exclusion chromatography using a Superdex 75 column (Cytiva) equilibrated in 25 mM HEPES (pH 7.5), 150 mM KCl, 1 mM TCEP, and 10% glycerol. Purified proteins were concentrated, flash frozen in liquid nitrogen, and stored at –80°C.

*CapZ complex:*

BL21(DE3) cells expressing 6xHis-CapZ-α1 and CapZ-β1 (from a pETDuet plasmid obtained as a gift from Jonathan Cooper) were collected by centrifugation and lysed by cell disruption (Emulsiflex-C5, Avestin) in 20 mM Tris-HCl (pH 8.0), 20 mM imidazole (pH 8.0), 300 mM NaCl, 1 μg/ml antipain, 1 μg/ml benzamidine, 1 μg/ml leupeptin, 0.01% NP-40, 10% glycerol, and 1 mM βME. Centrifugation-cleared lysate was applied to Ni-NTA agarose (Qiagen) and eluted with 20 mM Tris-HCl (pH 8.0), 400 mM imidazole (pH 8.0), 300 mM NaCl, 0.1% NP-40, 10% glycerol, and 1 mM βME. The 6xHis-tag was removed by TEV protease treatment at 4°C for 16 h. Cleaved CapZ-α1 and CapZ-β1 were then diluted and applied to a Source 15S cation exchange column and eluted using a gradient of 0 to 50 mM NaCl in 20 mM MES (pH 6.0) and 1 mM βME followed by size exclusion chromatography using a Superdex 200 prepgrade column (GE Healthcare) in 20 mM Tris-HCl (pH 8.0), 25 mM NaCl and 1 mM βME.

##### *Actin and Arp2/3 Complex:*

Actin protein was purchased from Cytoskeleton, Inc. (AKL99B).

Arp2/3 complex was purified from bovine thymus following established protocols [61]. For actin assembly assays, actin and Arp2/3 complex were diluted into assay buffer immediately before use as described below.

#### Protein labeling

Recombinant proteins containing cysteine residues for labeling were reduced with 1 mM TCEP and concentrated to ~100 μM using Amicon Ultra centrifugal filter units (Millipore). Maleimide-conjugated fluorophores or biotin were added at a 10-fold molar excess relative to protein, and labeling reactions were incubated with gentle mixing overnight at 4°C. Alexa Fluor 647 maleimide or Alexa Fluor 488 maleimide was used to label B–SpyCatcher/SpyTag–Nck conjugates, Atto488 or Cy3B maleimide was used to label N-WASP-derived proteins and variants, and biotin maleimide or Alexa Fluor 568 maleimide was used to label protein-array component A. Cy3B maleimide was used to label BSA. Free dye or biotin was removed by size-exclusion chromatography using a Sephadex G-25 column. Labeling efficiencies were calculated from absorbance measurements using the extinction coefficients and correction factors supplied by the manufacturer. Fluorescent actin was purchased directly as HiLyte Fluor 488-labeled actin and mixed with unlabeled actin at the indicated ratio for actin-assembly assays.

#### Cell culture, lentiviral expression, and transient transfection

Human HEK293FT and U2OS cells were maintained in DMEM (Gibco) supplemented with 10% fetal bovine serum (Gibco) and 2 mM GlutaMAX (Gibco) at 37°C in 5% $CO_2$. HEK293FT cells were used for lentivirus production, and U2OS cells were used for cellular ASP condensate imaging. Cell lines were routinely tested to exclude mycoplasma contamination.

Cellular ASP condensate experiments used combinations of lentiviral expression and transient transfection to accommodate different spectral configurations and reporter requirements. When stable expression was required, infected cells were selected with the corresponding antibiotic. In experiments requiring additional reporters or channel-swapped validation, plasmids were introduced transiently before imaging. Information on constructs used for cellular imaging is provided in **Table S2**. The reporter combinations, selection markers, and transiently expressed constructs used for each cellular imaging experiment are listed in **Table S3**.

For lentivirus production, HEK293FT cells at 60–70% confluence were co-transfected with the pHAGE expression plasmid, psPAX2, and pMD2.G using Lipofectamine 3000 according to the manufacturer’s protocol. Viral supernatants were collected at 48 and 72 hours after transfection, filtered through 0.45 μm filters, and used immediately. A stable N-WASP-depleted U2OS cell line was generated by lentiviral expression of an shRNA targeting WASL (target sequence, CCTGTTATTGTGTGCAAGTTT). N-WASP depletion was confirmed by immunofluorescence. These cells, which do not endogenously express Nephrin, were infected with the indicated viral supernatants in the presence of 10 μg/ml polybrene (see **Table S3**). Cells were selected with puromycin, blasticidin, G418, or hygromycin when stable expression of the corresponding reporter was required.

For transient expression, U2OS cells were transfected with plasmids encoding the indicated ASP or actin reporters using Lipofectamine 3000 (Thermo Fisher Scientific, L3000001) according to the manufacturer’s protocol. Cells were imaged 24 hours after transfection. Reporter combinations were chosen to minimize spectral overlap and to allow validation of ASP condensate classification across different fluorescent tags and channel configurations.

#### Studies of cellular ASP condensates

The methods in this section describe the assembly, live- and fixed-cell imaging, and quantitative analysis of cellular ASP condensates, including measurements of condensate composition, F-actin association, assembly dynamics, and nanoscale size (**Figure 1 and Figures S1 and S2**). The combinations of expressed constructs and fluorescent reporters used for each cellular imaging experiment are summarized in **Table S3**. The corresponding imaging modalities and image-processing procedures are summarized in **Table S5**.

##### Assembly, staining, and visualization of cellular ASP condensates

Cellular ASP condensates were assembled by antibody-mediated clustering of CD16/7–Nephrin as described previously with modifications [5]. U2OS cells expressing the indicated CD16/7–Nephrin reporter and additional ASP or actin reporters were plated on glass-bottom dishes or coverslips 12 hours before antibody-induced clustering. To assemble cellular ASP condensates, cells were incubated with culture medium containing 1 μg/ml mouse anti-CD16 antibody (clone 3G8; Santa Cruz sc-19620) for 60 min, rinsed three times with culture medium, and then incubated with 1 μg/ml anti-mouse secondary antibody for 30 min. Cells were rinsed three times before live-cell imaging or fixation.

For live-cell experiments, ASP condensates were assembled using the same antibody-clustering procedure with 1 μg/ml anti-mouse secondary antibody (Thermo Fisher Scientific, A16080). Fluorescently tagged Nck, N-WASP, and F-actin reporters were visualized directly according to the reporter combination used for each experiment (**Table S3**). For experiments using HaloTag-tagged reporters, HaloTag ligand was included during the anti-mouse secondary antibody incubation at a final concentration of 200 nM. Janelia Fluor 585 HaloTag ligand (Promega, HT1040) or Janelia Fluor 646 HaloTag ligand (Promega, HT1060) was used as indicated in **Table S3**.

For fixed-cell experiments, CD16/7-Nephrin condensates were assembled and visualized using the same antibody-clustering procedure with fluorophore-conjugated anti-mouse secondary antibodies, including CF647-conjugated anti-mouse antibody (Biotium, 20808), Alexa 568-conjugated anti-mouse antibody (Thermo Fisher Scientific, A-11004) or STAR ORANGE-conjugated anti-mouse antibody (Abberior, STORANGE-1001-500UG). In these experiments, the crosslinking antibody also provided the Nephrin-condensate signal. Cells were then fixed and permeabilized simultaneously in actin-fixation buffer containing 3.7% paraformaldehyde, 0.1% glutaraldehyde, and 0.15 mg/ml saponin for 10 min at 25°C [62]. Residual aldehydes were quenched with 2 mg/ml $NaBH_4$ in PBS before staining. Cells were blocked with 5% BSA for 30 min. Endogenous Nck was detected by immunostaining with anti-Nck antibody (Sigma, HPA030766) followed by a DyLight405-conjugated secondary antibody (Thermo Fisher Scientific, 35550). F-actin was stained with the indicated fluorescent phalloidin conjugate, including phalloidin-Atto647N (Sigma, 65906) or phalloidin-CF568 (Biotium, 00044T). Reporter and staining combinations used for each figure are listed in **Table S3**.

Fixed samples were mounted in VECTASHIELD antifade mounting medium (Vector Laboratories, H-1000) and imaged at room temperature. Live-cell imaging was performed in

FluoroBrite DMEM (Gibco) supplemented with 10% FBS at 37°C and 5% $CO_2$ using the OMX environmental control module. For direct stochastic optical reconstruction microscopy (dSTORM) experiments, stained samples were imaged in dSTORM imaging buffer, as described below.

#### TIRF and TIRF-SIM imaging of cellular ASP condensates

Cellular TIRF and TIRF-SIM imaging were performed on a DeltaVision OMX SR system (Cytiva) equipped with the third-generation Blaze structured illumination module, a Ring-TIRF/photokinetics illumination module, an UltimateFocus hardware autofocus module, a DeltaVision Localization Microscopy System, and an environmental control module. TIRF and TIRF-SIM images were acquired through a 60×/1.49 NA APON oil-immersion TIRF objective (Olympus). Excitation was provided by 405-, 488-, 568-, and 640-nm lasers, and fluorescence emission was detected using three independently aligned pco.edge sCMOS cameras (PCO; 2560 × 2160 pixels, 6.5-µm physical pixel size). With the 60× objective and 1.3× intermediate magnification, the effective pixel size in the sample plane was 80 nm. The Ring-TIRF module rapidly rotated the excitation beam in the objective back focal plane to generate spatially uniform evanescent-field illumination. Focus was maintained during acquisition using the laser-based UltimateFocus system. The system was routinely calibrated and aligned by the manufacturer.

For conventional TIRF imaging (**Figures 1D, 1E, and 1H and Figure S2E**), images were acquired using the Ring-TIRF illumination mode with the indicated excitation and emission channels. For TIRF-SIM imaging (**Figures 1B and 1C and Figures S1B and S2B–E**), structured illumination patterns were generated in the TIRF plane using three phase shifts at each of three pattern orientations, yielding nine raw images per channel for each reconstructed image.

Images were acquired using AcquireSR software and reconstructed in softWoRx with channel-specific optical transfer functions and Wiener filter values optimized for each channel. Multicolor images were registered by softWoRx using alignment parameters obtained from routine calibration of the three-camera system with the OMX image-registration slide and 100-nm TetraSpeck microspheres.

For comparison of TIRF-SIM reconstruction methods (**Figure S2E**), the same raw datasets were additionally reconstructed using HiFi-SIM and Hessian-SIM according to the published workflows, with default reconstruction settings [63, 64]. Conventional live-cell TIRF image sequences used to visualize the dynamic assembly of cellular ASP condensates (**Figures 1D and 1E**) were further processed by sparse deconvolution as described previously [65]. Unless otherwise indicated, quantitative segmentation and classification of cellular ASP condensates were performed using softWoRx-reconstructed TIRF-SIM images.

#### Correlative TIRF and single-molecule localization microscopy of cellular ASP condensates

To correlate molecular composition of cellular ASP condensates with their size at high resolution, we measured the former with TIRF microscopy and the latter with dSTORM of Nephrin, and aligned the two datasets (**Figures 1G and 1H**). Cellular ASP condensates were induced and stained as described above. Correlative TIRF and dSTORM was performed sequentially on the same DeltaVision OMX SR system and field of view. Samples were maintained throughout both acquisitions in freshly prepared dSTORM imaging buffer containing 50 mM Tris-HCl, pH 8.0, 10 mM NaCl, 10% (w/v) glucose, 0.56 mg $ml^{-1}$ glucose oxidase, 34 µg $ml^{-1}$ catalase, and 140 mM 2-mercaptoethanol. For each field, TIRF images of the indicated Nephrin, Nck, N-WASP, and F-actin channels were acquired first. Without changing the stage position or imaging buffer, the microscope was then switched to dSTORM mode, and CF647-labeled Nephrin was imaged using the dSTORM path. Images were acquired from a 256 × 256-pixel region of interest. Before dSTORM acquisition, samples were illuminated with the 640-nm laser at 100% instrument output until most CF647 fluorophores entered a dark state and spatially sparse blinking was observed. A total of 25,000 frames were acquired for each field of view with an exposure time of 15 ms per frame. The 405-nm laser power was manually and gradually increased to reactivate CF647 fluorophores from the dark state and maintain an appropriate density of emitting molecules. Axial focus was maintained using the UltimateFocus hardware autofocus system.

Single-molecule localizations were identified and fitted in Fiji using ThunderSTORM [66]. Camera calibration parameters were set to an effective pixel size of 80 nm, readout noise of 1.48, offset of 89 and a photon-to-ADU conversion factor of 0.483. Images were filtered using a B-spline wavelet filter with scale 2 and order 2. Candidate emitters were identified as local maxima within an eight-connected neighborhood using a detection threshold of five times the standard deviation of the first wavelet level. Localizations were estimated by weighted least-squares fitting of an integrated Gaussian point-spread function with an initial sigma of 1 pixel and a fitting radius of 3 pixels. Multi-emitter fitting was enabled with a maximum of five emitters per fitting region and a model-selection threshold of $P=10^{-6}$. Lateral drift was corrected by cross-correlation after dividing each 25,000-frame acquisition into 500-frame bins. Drift-corrected localizations were rendered as average-shifted histograms with a pixel size of 5 nm.

The TIRF datasets were aligned in softWoRx using calibration-derived OMX alignment parameters to correct camera-to-camera and chromatic offsets. To register the TIRF and dSTORM datasets, the OMX-aligned TIRF images were first deconvoluted in softWoRx and then upsampled to 5-nm pixels in Fiji. The Nephrin TIRF image was registered to the corresponding Nephrin dSTORM image using a rigid-body transformation in TurboReg [67]. The same transformation was applied to the aligned Nck, N-WASP, and F-actin TIRF channels. The resulting correlated datasets enabled molecular composition determined by TIRF to be related to nanoscale condensate dimensions measured from the corresponding Nephrin dSTORM image.

#### Imaging-based classification of cellular ASP condensate states

Multichannel images of cellular ASP condensates, including TIRF or TIRF-SIM datasets and correlative dSTORM-TIRF datasets, were analyzed and classified in Fiji/ImageJ (**Figure S2A**). Data were pooled from three independent experiments. Images were first split into individual channels. Before segmentation, negative pixel values were set to zero, and image intensities were normalized without saturation. A separate Labkit random-forest pixel classifier was trained for each channel and imaging/staining condition using manually annotated foreground and background annotations from representative images [68]. Foreground annotations included visually identifiable Nephrin, Nck, N-WASP, or F-actin signals, as appropriate for the channel, spanning the observed intensity range and including weak condensate-associated signals. Background annotations included regions lacking signal as well as nonspecific bright features. Using the default Labkit feature settings, classification incorporated original pixel intensity and multiscale filtered image features rather than a single predefined intensity threshold. Training was iteratively refined by annotating false-negative and false-positive regions until segmentation was visually consistent across representative images. The finalized classifier was then applied without further modification to all images acquired under the corresponding condition. Classifier outputs were converted to binary masks. For the correlative analyses, condensate boundaries were defined by Nephrin masks generated from the TIRF-SIM images

(**Figures S2B–D**) or dSTORM images (**Figures 1G and 1H**), whereas Nck, N-WASP, and F-actin masks were generated independently from the corresponding TIRF-SIM or TIRF channels. F-actin masks were processed by filling internal holes, and dSTORM-derived Nephrin masks were subjected to one binary opening operation. No additional morphological processing was applied to the Nck or N-WASP masks. Nephrin masks were converted into individual object ROIs and obvious segmentation artifacts and objects that could not be individually resolved were manually excluded. These ROIs were added to the Fiji ROI Manager, and the maximum Feret diameter of each ROI was measured.

For compositional classification, each Nephrin ROI was contracted inward by three reconstructed pixels to reduce contributions from signals immediately outside the condensate boundary. A component (Nck, N-WASP or F-actin) was scored as present when its ROI overlapped the contracted Nephrin ROI and as absent only when no overlap was detected. Thus, classification was based on spatial overlap between independently generated binary masks rather than on an additional raw-intensity threshold. For binary actin-state analysis (**Figure 1G**), condensates were classified as F-actin-positive or F-actin-negative using this criterion. For four-channel analysis (**Figure 1H**), condensates were assigned to one of four compositional states: Nephrin-positive only; Nephrin- and Nck-positive but N-WASP- and F-actin-negative; Nephrin-, Nck-, and N-WASP-positive but F-actin-negative; or positive for all four components. Condensates with other compositional combinations were not included in this analysis. Maximum Feret diameter was used as the size metric for cellular ASP condensates, and size distributions were compared across the classified compositional states. Condensate size was measured independently from the original, uncontracted dSTORM-derived Nephrin object mask.

To generate class-averaged images, a fixed $1.5 \times 1.5$ µm window was cropped from the original registered multichannel image stack and centered on the centroid of each Nephrin ROI.

For dSTORM-TIRF correlative datasets rendered at 5 nm per pixel (**Figures 1G and 1H**), each crop contained 300 × 300 pixels. For TIRF-SIM datasets rendered at 40 nm per pixel (**Figures S2B–D**), each crop contained 38 × 38 pixels. Objects for which a complete crop could not be obtained because of proximity to the image boundary were excluded. All pixels within each crop were included, and crops belonging to the same class were averaged pixel-by-pixel without per-condensate intensity normalization, rotational alignment, or intensity weighting. Because the crops were aligned only by the Nephrin centroid, the selected condensates occupied a common central position, whereas other signals within the crop were not intentionally aligned. Average images were generated for each channel and displayed using the same intensity scaling within each comparison.

#### Preparation and characterization of templated Nck condensates

The methods in this section describe the assembly and surface immobilization of templated Nck condensates, the introduction of N-WASP and actin-assembly components, and the characterization of the templated condensates. These characterization experiments include fluorescence imaging and electron microscopy of the assembled condensates, measurements of N-WASP recruitment and retention, comparison with a nonbinding protein, reconstituted actin assembly, long-term condensate stability, and Nck redistribution and exchange (**Figure 2 and Figure S3**). The protein compositions and fluorescent labeling conditions used for these assays are summarized in **Table S4**, and the corresponding imaging modalities and image-processing procedures are summarized in **Table S5**.

##### Assembly and surface immobilization of templated Nck condensates

Templated Nck condensates were assembled from a binary two-dimensional protein-array platform, following the general strategy described previously with modifications [31]. Briefly, biotin-labeled protein-array component A provided the surface-attachment handle, and Alexa Fluor 647-labeled B–SpyCatcher/SpyTag–Nck provided the Nck-displaying array component. Unless otherwise indicated, biotin-labeled component A and Alexa Fluor 647-labeled B-SpyCatcher/SpyTag-Nck were mixed at final concentrations of 0.5 μM each in assembly buffer containing 50 mM HEPES pH 7.5, 50 mM KCl, and 0.1 mM $MgCl_2$. These conditions generated condensates spanning the size range used for subsequent correlative measurements. The mixture was incubated for 30 min at room temperature to allow formation of templated Nck condensates before surface immobilization. The reported hexagonal lattice has repeat units with a center-to-center spacing of approximately 31 nm; within the lattice, the nearest B-tetramer centers are separated by 17.5 nm [27, 31] This distance specifies the spacing between neighboring Nck-displaying B tetramers rather than a fixed distance between individual Nck molecules, which are connected to the array through flexible linkers. B tetramers occupy the edges of each hexagonal repeat. Because each of the six edges is shared between adjacent repeats, each repeat contains the equivalent of three B tetramers. Near-complete conjugation generated up to four Nck molecules per B tetramer and an isolated minimal hexagonal particle can display up to 24 Nck molecules, whereas edge sharing in an extended lattice gives a nominal density equivalent to 12 Nck molecules per repeat unit. Thus, the areal density of Nck on templated condensate is approximately $1.4 \times 10^4$ molecules $\mu m^{-2}$, comparable to previous estimates for tightly packed membrane-associated Nck assemblies [27, 31]. Each Nck molecule was tethered through its C terminus to SpyTag by a 10-residue $(GGGGS)_2$ linker. SpyTag was covalently conjugated to SpyCatcher, which was connected to the N terminus of B through a 57-residue $(GGGGS)_2$-A-

$(EAAAK)_6$-A-$(GGGGS)_3$ linker. The SpyTag–SpyCatcher complex and flanking linkers therefore allowed Nck to sample positions around the lattice-defined B attachment sites.

Homemade flow chambers were prepared on the day of imaging using a PF127-based passivation and biotin-NeutrAvidin anchoring strategy described previously with modifications [32]. Sigmacote (Sigma, SL2)-treated chambers were first incubated with 100 μg/ml biotin-BSA (Sigma, A8549) for 5 min at room temperature, followed by 0.5% Pluronic F127 (Sigma, P2443) in passivation buffer containing 50 mM HEPES pH 7.5 and 150 mM KCl for 10 min at room temperature. Chambers were washed with 50 μl imaging buffer containing 50 mM HEPES pH 7.5, 50 mM KCl, and 0.1 mM $MgCl_2$, and then incubated with 100 μg/ml NeutrAvidin (Thermo Fisher Scientific, 31000) for 5 min at room temperature. Biotin-BSA and NeutrAvidin solutions were prepared fresh on the day of the experiment. Chambers were washed again with 50 μl imaging buffer before loading templated condensates.

Preassembled templated Nck condensates were diluted fivefold by adding 40 μl imaging buffer to the 10 μl assembly reaction and then introduced into the prepared flow chamber. After a 10-min incubation at room temperature to allow capture through the biotin-BSA/NeutrAvidin interface, chambers were washed with 200 μl imaging buffer to remove soluble protein and unattached assemblies. Immobilized templated Nck condensates were maintained in the same imaging buffer for subsequent measurements unless otherwise indicated.

##### Introduction of N-WASP and actin-assembly components

Flow chambers used for solution-exchange experiments were configured with two inlets and a single outlet connected to a waste reservoir (**Figure S4A**). Inlet 1 delivered the starting imaging buffer, whereas inlet 2 delivered the indicated N-WASP or actin-assembly solution.

Solutions were introduced by syringe pump at approximately 100 μl $min^{-1}$. Initial filling with the starting buffer and subsequent solution exchange were performed at the same flow rate. For each initial filling or subsequent solution exchange, 400 μl of the indicated solution was passed through the chamber, with displaced solution exiting through the outlet into the waste reservoir. For equilibrium and endpoint measurements, flow was stopped after solution exchange and the sample was incubated for 10 min at 26°C before imaging. For flow-in measurements, image acquisition was initiated before switching inlets and continued during the initial solution exchange and N-WASP accumulation.

For experiments involving N-WASP recruitment, N-WASP was diluted to the indicated concentration and fluorescent labeling fraction indicated in **Table S4** in recruitment buffer containing 50 mM HEPES, pH 7.5, 50 mM KCl, 0.1 mM $MgCl_2$, 30 mM sodium sulfite, and 2 mM Trolox prepared as described previously [69]. Unless otherwise indicated, the total N-WASP concentration was 100 nM. The N-WASP solution was introduced through inlet 2 by switching from the starting buffer.

For actin-assembly experiments, Arp2/3-dependent actin polymerization was performed as described previously with modifications [5]. The reaction mixture containing N-WASP, G-actin, Arp2/3 complex, and CapZ was diluted to the indicated concentration and fluorescent labeling fraction indicated in **Table S4** in actin buffer containing 50 mM HEPES, pH 7.5, 50 mM KCl, 0.25 mM ATP, 0.1 mM $MgCl_2$, 0.1 mM EGTA. The complete reaction mixture was prepared immediately before use, introduced through inlet 2 by switching from the starting buffer.

Assay-specific imaging and image-processing procedures are described in the corresponding sections below and summarized in **Tables S4 and S5**.

#### Characterization of templated Nck condensates

For low resolution fluorescence imaging (**Figure S3B**), condensates containing Alexa Fluor 568-labeled component A and Alexa Fluor 488-labeled B–SpyCatcher/SpyTag–Nck were imaged by TIRF microscopy. Images of component A and Nck were acquired from the same fields of view to assess their spatial colocalization within surface-immobilized assemblies.

For negative-stain transmission electron microscopy (**Figure S3C**), preassembled templated Nck condensates were applied to glow-discharged Formvar/carbon-coated 400-mesh copper grids (Electron Microscopy Sciences, FCF400-Cu-50) and incubated for 5 min at room temperature. Excess sample was removed with filter paper, and grids were stained with 2% uranyl acetate for 1 min, blotted, washed with water, blotted, and air-dried. Images were acquired on an FEI Tecnai G2 Spirit BioTWIN transmission electron microscope operated at 120 kV using a Gatan 2K × 2K CCD camera.

To determine whether templated Nck condensates recruited N-WASP (**Figure 2C**), time-lapse TIRF imaging was recorded every 200 ms for 100 s during the introduction of 100 nM Cy3B-labeled N-WASP and N-WASP accumulation. The Nck and N-WASP channels were acquired from the same fields of view to monitor N-WASP recruitment while confirming that the underlying condensates remained spatially stable.

To assess the selectivity of recruitment to templated Nck condensates (**Figure 2D**), immobilized condensates were incubated separately with 100 nM N-WASP containing 1% Cy3B-labeled protein or 100 nM Cy3B-labeled BSA containing 1% Cy3B-labeled protein for 10 min. Single-molecule TIRF movies were acquired under identical imaging conditions for the two proteins. Fluorescent molecules were localized using ThunderSTORM as described below, and the retained localizations were accumulated to generate Gaussian-rendered localization maps.

For visualization, the localization maps were rendered using a broadened Gaussian kernel with a FWHM of 40 nm.

N-WASP retention on templated condensates was measured by washout (**Figure 2E**). Immobilized condensates were first equilibrated with 100 nM Cy3B-labeled N-WASP in recruitment buffer for 30 min. Imaging was initiated before the chamber was switched to N-WASP-free recruitment buffer, and the same field of view was recorded every 165 ms for 100 s during solution exchange and dissociation. N-WASP fluorescence within each condensate ROI larger than 0.05 $\mu m^2$ was background-subtracted. The resulting fluorescence-decay curves were fit to a single-exponential function:

$$I(t) = A \times exp(-t/\tau_{off}) + C$$

where $\tau_{off}$ is the dissociation time constant. This measurement was used to compare N-WASP retention on templated condensates with previously reported N-WASP membrane-residence measurements in phase-separated ASP clusters on a supported lipid bilayer [5].

To compare the actin structures supported by templated Nck condensates with those associated with cellular ASP condensates (**Figure 2F**), Arp2/3-dependent actin polymerization was performed as described previously with modifications [5]. Immobilized templated condensates were incubated for 10 min with 100 nM N-WASP containing 1% Cy3B-labeled N-WASP, 1 μM G-actin containing 5% HiLyte Fluor 488-labeled actin, 6 nM Arp2/3 complex, and 6 nM CapZ in actin buffer containing 50 mM HEPES, pH 7.5, 50 mM KCl, 0.25 mM ATP, 0.1 mM $MgCl_2$, 0.1 mM EGTA. Nck, N-WASP, and F-actin were imaged by TIRF microscopy and compared with the corresponding distributions in antibody-induced cellular ASP condensates as described above.

To assess condensate stability after surface immobilization (**Figure S3D**), templated Nck condensates were imaged by time-lapse TIRF microscopy in imaging buffer containing 50 mM HEPES, pH 7.5, 50 mM KCl, and 0.1 mM MgCl2. Images of the Nck channel were acquired every 2 min for 140 min, and the same fields of view were followed throughout the acquisition.

Internal redistribution of Nck was measured by partial-condensate FRAP (**Figure S3E**). A subregion within each Alexa Fluor 488-labeled Nck condensate was photobleached with the 488-nm laser at 3% instrument power for 100 ms. Four prebleach frames were acquired, followed by imaging at 10 frames $s^{-1}$ for 60 s. Fluorescence redistribution was visualized from kymographs drawn across the bleached and unbleached regions of each condensate.

Exchange of Nck between immobilized templated condensates and the surrounding solution was measured by whole-condensate FRAP (**Figures S3F and S3G**). Entire Alexa Fluor 488-labeled Nck condensates were photobleached using 5% instrument power for 100 ms. Recovery was monitored for 60 s at 1 frame $s^{-1}$ and, in separate long-duration measurements, for 150 min at 2-min intervals. For the long-duration analysis, 10 condensates were measured. Fluorescence intensity within each bleached condensate ROI was background-subtracted, normalized to the mean prebleach intensity, and corrected for acquisition photobleaching as described previously [70, 71].

#### General procedures for dSTORM-guided correlative measurements

This section describes the procedures shared across the dSTORM-guided correlative measurements summarized in **Figure S4**. These procedures include acquisition and reconstruction of the Nck dSTORM size maps, alignment of images acquired through different optical paths, registration of the Nck size maps with the corresponding N-WASP or F-actin data, segmentation of individual condensates, and measurement of condensate size. Templated-condensate assembly and immobilization, together with the general procedures for solution exchange and introduction of N-WASP and actin-assembly components, are described in the section above. Acquisition, preprocessing, and quantitative analysis specific to each N-WASP or F-actin experiment are described in the following section below.

#### Acquisition of dSTORM size maps of templated Nck condensates

Flow chambers containing immobilized templated Nck condensates were mounted on a DeltaVision OMX SR microscope and maintained at 26°C using an environmental control module. The two-inlet chamber configuration and general procedure for solution exchange were as described above. For acquisition of the initial condensate-size map, dSTORM imaging buffer was introduced through inlet 1. The buffer contained 50 mM Tris-HCl, pH 8.0, 10 mM NaCl, 10% (w/v) glucose, 0.56 mg $ml^{-1}$ glucose oxidase, 34 μg $ml^{-1}$ catalase, and 140 mM 2-mercaptoethanol (1% v/v).

Alexa Fluor 647-labeled Nck condensates were imaged by dSTORM using the Ring-TIRF illumination path. Images were acquired from a 256 × 256-pixel region of interest. Before acquisition, samples were illuminated with the 640-nm laser at 100% instrument output until most fluorophores entered a dark state (~5 s) and spatially sparse blinking was observed. A total of 3,000 frames were acquired for each field of view with an exposure time of 21 ms per frame. During acquisition, the 405-nm laser power was manually and gradually increased to reactivate Alexa Fluor 647 molecules from the dark state and maintain an appropriate density of emitting molecules. Axial focus was maintained using the UltimateFocus hardware autofocus system. The stage coordinates and fields of view were retained for subsequent correlative measurements, as described in each subsection below. As a control for potential effects of the dSTORM acquisition on subsequent functional measurements, the acquisition order was reversed in a separate experiment, with N-WASP binding measured before dSTORM-based condensate sizing; the same size-dependent binding-frequency increase was observed (**Figures S5A and S5B**).

##### Reconstruction of Nck dSTORM size maps

Raw dSTORM movies of templated Nck condensates were processed in Fiji/ImageJ using ThunderSTORM [66] (**Figure S4B**). Camera-calibration parameters were set to an effective pixel size of 80 nm, a readout noise of 1.48 ADU, an offset of 89 ADU, and a photon-to-ADU conversion factor of 0.495. Images were filtered using a B-spline wavelet filter with a scale of 1.5 and order of 3. Candidate emitters were identified as local maxima within an eight-connected neighborhood using a detection threshold of twice the standard deviation of the first wavelet level. Emitters were localized using the phasor method with a fitting radius of 2 pixels [72].

Lateral drift was corrected by cross-correlation using five temporal bins, a 16-fold rendering magnification, and a cross-correlation smoothing bandwidth of 0.7. A two-dimensional local-density filter was then applied, requiring at least three neighboring localizations within a 20-nm radius. Repeated detections within 20 nm in consecutive frames were merged, allowing no intervening off-frames and a maximum of 10 frames per molecule. The resulting localizations were rendered as normalized Gaussian images at 16-fold magnification, corresponding to a reconstructed pixel size of 5 nm. These reconstructed images constituted the Nck dSTORM size maps used for subsequent registration, segmentation, and condensate-size measurements.

##### Registration, segmentation, and size measurement of templated Nck condensates

Correlative datasets were registered in two stages (**Figure S4C**). First, calibration-derived OMX alignment parameters were applied to multichannel images acquired on the three-camera system to correct camera-dependent displacement and chromatic mismatch. Second, residual displacement introduced by buffer exchange and sequential acquisition was corrected in Fiji/ImageJ using translation-only registration in TurboReg, as implemented through MultiStackReg [67].

Before registration, the N-WASP or F-actin data were prepared according to the imaging method used. Localization data were rendered as localization maps; time-series images and localization coordinates were corrected for lateral drift before an image for alignment was generated; TIRF-SIM acquisitions were reconstructed; and single-frame TIRF images were used without temporal processing. Acquisition and processing of the N-WASP and F-actin data, including the generation of the reference image used for registration, are described separately for each assay below. The resulting N-WASP or F-actin image and the Nck dSTORM map were then rendered or resampled onto a common 5-nm pixel grid. Copies of the two images were converted to 8-bit and contrast-adjusted to facilitate registration. The Nck dSTORM copy was then aligned to the N-WASP or F-actin reference copy by translation-only registration. The resulting x- and y-shifts were applied to the original Nck dSTORM map or its corresponding mask. No scaling, rotation, or nonlinear deformation was applied.

Registered Nck size maps were then segmented using a Labkit pixel classifier trained on representative Nck condensates [68]. Classifier outputs were converted to binary masks, internal holes were filled, and the masks were processed by two iterations of binary opening followed by an additional hole-filling step. Individual condensates were identified using particle analysis in Fiji/ImageJ. Objects intersecting the image boundary, objects that could not be unambiguously separated from neighboring condensates, and datasets with obvious movement, fluorescent artifacts, poor registration, or unclear segmentation were excluded. Each retained Nck mask was converted into an individual condensate region of interest. Condensate area and the maximum and minimum Feret diameters were measured from the original mask. A characteristic condensate diameter was calculated as:

$$D_{condensate} = \frac{(D_{Feret,max} + D_{Feret,min})}{2}$$

This measure incorporated both the long and short dimensions of each condensate and reduced the sensitivity of the size estimate to modest elongation or isolated boundary protrusions. The characteristic diameter was used for subsequent size assignment and binning. Condensate size was always measured from the original Nck mask before any assay-specific expansion or modification of the corresponding measurement ROI.

#### Assay-specific correlative measurements on templated Nck condensates

The subsections below describe the acquisition, assay-specific image processing, and quantitative analysis of the individual N-WASP and F-actin measurements. These experiments include endpoint N-WASP accumulation and actin assembly (**Figures 3B–E**), flow-in N-WASP recruitment kinetics (**Figures S5C–E and Figure S7E**), N-WASP dwell time after equilibration (**Figures 4B and 4C**), equilibrium N-WASP binding frequency (**Figures 4D and 4E, Figures 6E and 6I, Figure S5B and Figures S7C and S7D**), comparison of fluorescence-based and kinetically calculated N-WASP occupancy (**Figure 4F and Figures S6C and S6D**), the spatial distribution of N-WASP binding events (**Figure S7B**), dual-color N-WASP co-detection (**Figures 5A–C**), and trajectory-based lateral sampling (**Figures 5D and 5E, Figures 6C, 6D, 6G, and 6H and Figures S10D and 7C–E**). Each dataset was registered to the corresponding Nck dSTORM size map and assigned to individual condensates using the common procedures described above. Assay-specific protein compositions and fluorescent labeling conditions are summarized in **Table S4**, and imaging modalities and image-processing procedures are summarized in **Table S5**.

##### Endpoint N-WASP accumulation and F-actin assembly

Endpoint N-WASP accumulation and F-actin assembly **(Figures 3B–E**) were measured on the same individual templated Nck condensates. After acquisition of the Nck dSTORM size map, an actin-assembly mixture containing 100 nM N-WASP (BPVCA; 1% Cy3B labeled), 1 μM G-actin (5% HiLyte Fluor 488 labeled), 6 nM Arp2/3 complex, and 18 nM CapZ was introduced through inlet 2 using the solution-exchange procedure described above. Flow was then stopped, and the reaction was incubated for 10 min at 26°C before imaging.

Single-molecule movies were acquired using Ring-TIRF illumination with an additional beam condenser in the excitation path to increase irradiance at the sample plane. HiLyte Fluor 488-labeled F-actin was imaged first using the 488-nm laser at 50% instrument output, with an exposure time of 50 ms for 2,500 frames. Cy3B-labeled N-WASP was then imaged in the same field of view, without changing the stage position, using the 568-nm laser at 50% instrument output, with an exposure time of 25 ms for 3,000 frames. A maximum-intensity projection of the raw Nck dSTORM frames was used for the Nck overview image in **Figure 3B**.

N-WASP and F-actin movies were processed separately in Fiji/ImageJ using ThunderSTORM. Camera-calibration parameters were set to an effective pixel size of 80 nm, a readout noise of 1.4 ADU, an offset of 89 ADU, a quantum efficiency of 1.0, and a photon-to-ADU conversion factor of 0.459. For N-WASP, images were filtered using a B-spline wavelet filter with a scale of 1.2 and order of 2. Candidate emitters were identified as local maxima within an eight-connected neighborhood using a threshold of four times the standard deviation of the first wavelet level. For F-actin, images were filtered using a B-spline wavelet filter with a scale of 1.2 and order of 3, and candidate emitters were identified within a four-connected neighborhood using a threshold of three times the standard deviation of the first wavelet level. Emitters in both channels were localized using the phasor method with a fitting radius of 2 pixels. Lateral drift was corrected by cross-correlation using five temporal bins, a 16-fold rendering magnification, and a cross-correlation smoothing bandwidth of 0.7. Localizations with fitted intensity values greater than 100 were retained.

For visualization, registration, and condensate averaging, the retained N-WASP and F-actin localizations were rendered as normalized Gaussian images at 16-fold magnification, corresponding to a reconstructed pixel size of 5 nm. For each channel, the Gaussian-rendered localization map was used to align the corresponding Nck dSTORM size map by the translation-only registration procedure described above. These Gaussian-rendered maps were used for the representative and averaged images in **Figures 3B and 3C**. For Figure 3C, condensates were grouped by their characteristic diameters, and registered images within each size bin were centered on the corresponding Nck-mask centroids and averaged separately for the Nck, N-WASP, and F-actin channels.

For localization-count measurements, the retained N-WASP and F-actin localizations were further filtered by requiring at least three neighboring localizations within a 10-nm radius. Repeated detections within 80 nm in consecutive frames were merged, allowing no intervening off-frames and imposing no maximum number of consecutive frames. The resulting localizations were rendered as two-dimensional histograms with 5-nm pixels. Each registered Nck mask was isotropically enlarged by 10 reconstructed pixels to define the measurement ROI for the N-WASP and F-actin channels. This expansion was used to accommodate residual local registration uncertainty between sequentially acquired Nck, N-WASP, and F-actin maps and to avoid loss of localizations positioned near condensate boundaries. The enlarged ROIs were used only for signal measurement to accommodate residual local registration offsets; condensate size was always measured from the original, unexpanded Nck mask. The raw integrated density within each expanded ROI was recorded as the N-WASP or F-actin localization count for that condensate. Measurements from three independent experiments were pooled and grouped using the characteristic-diameter bins defined for Figures 3D and 3E. Each condensate contributed one N-WASP localization count and one F-actin localization count. Within each size bin, the plotted diameter represents the mean characteristic diameter, and the N-WASP and F-actin values represent the mean localization count per condensate. Horizontal error bars indicate the SD of condensate diameter, and vertical error bars indicate 95% confidence intervals calculated as the mean ± 1.96 × SEM.

#### Flow-in measurements of N-WASP recruitment

N-WASP recruitment was measured using fully Cy3B-labeled N-WASP at a total concentration of 100 nM (**Figures S5C–E and Figure S7E**). After acquisition of the Nck dSTORM size map, imaging was initiated before N-WASP was introduced using the solution-exchange procedure described above.

For the flow-in measurements in **Figures S5C–E**, N-WASP was imaged by conventional TIRF microscopy at 200-ms intervals for 35 s. Acquisition began before solution exchange and continued during N-WASP entry and accumulation. For the representative single-condensate measurements in **Figure S7E**, N-WASP was imaged in single-molecule TIRF mode at 100-ms intervals for 30 s with the additional beam condenser in the excitation path. Acquisition likewise began before solution exchange and continued as N-WASP entered the chamber and accumulated on the condensates.

Each TIRF time series was corrected for lateral movement by translation-only registration using TurboReg. The final frame of the corrected time series was used to align the corresponding Nck dSTORM size map using the registration procedure described above. The resulting registered Nck masks were then applied to all frames of the corrected time series. The N-WASP images were analyzed directly as fluorescence-intensity images without localization reconstruction.

For the analysis in **Figure S5E**, N-WASP fluorescence intensity was measured within each registered condensate ROI at every time point. Condensates were grouped by their characteristic diameters, and the fluorescence traces from condensates within each size bin were averaged. The initial N-WASP accumulation rate for each size bin was determined by linear regression of the fluorescence increase during the first 1 s after N-WASP addition. The fitted slope was reported as the initial N-WASP accumulation rate.

For **Figure S7E**, N-WASP fluorescence intensity was measured within the registered ROI of each selected condensate at every time point. The resulting traces were plotted.

##### Measurement of N-WASP dwell time at equilibrium

N-WASP dwell time was measured on individual templated Nck condensates after binding had equilibrated (**Figures 4B and 4C**). After acquisition of the Nck dSTORM size map, 100 nM total N-WASP containing 1% Cy3B-labeled N-WASP was introduced through inlet 2 using the solution-exchange procedure described above. The sample was incubated for 10 min at 26°C before imaging.

Single-molecule movies were acquired using Ring-TIRF illumination with the additional beam condenser in the excitation path. Cy3B-labeled N-WASP was imaged using the 568-nm laser at 25% instrument output, with an exposure time of 40 ms for 25,000 frames. Movies were processed in Fiji/ImageJ using ThunderSTORM with the camera-calibration, B-spline filtering, emitter-detection, phasor-localization, intensity-filtering, and cross-correlation drift-correction settings described above for Cy3B-labeled N-WASP. The drift-corrected localization coordinates were rendered as a temporary localization map with 5-nm pixels for registration. This temporary N-WASP map was used as the reference, and the corresponding Nck condensate mask was translated to align with it using the translation-only registration procedure described above. The original N-WASP localization coordinates were not transformed. The registered Nck mask was then used to assign N-WASP localizations to individual condensates.

N-WASP localizations assigned to each registered Nck condensate ROI were linked into trajectories in TrackMate using a linear assignment problem (LAP) tracker with a maximum frame-to-frame linking distance of 80 nm and gap closing disabled [73]. Each retained trajectory therefore consisted of localizations detected in consecutive frames. Trajectories containing fewer than two localizations were excluded. The dwell time of each trajectory was calculated as the elapsed time between its first and last detected localizations using the frame timing recorded in the image metadata. No photobleaching correction was applied.

For each condensate, the mean apparent dwell time was calculated across all retained trajectories assigned to that condensate. Condensates containing at least one retained trajectory were included, and each condensate contributed one mean dwell-time value to the size-dependent analysis. Data from three independent experiments were pooled, and condensates were grouped by their characteristic diameters. Within each size bin, the plotted value was the mean of the condensate-level dwell times. To estimate its 95% confidence interval, 10,000 datasets of the same size were generated by randomly drawing condensates from that bin; individual condensates could be drawn more than once. The confidence limits were the 2.5th and 97.5th percentiles of the resulting mean values.

#### Measurement of N-WASP binding frequency at equilibrium

N-WASP binding frequency was measured on individual templated Nck condensates after binding had equilibrated (**Figures 4D and 4E, Figures 6E and 6I, Figure S5B and Figures S7C and S7D**). After acquisition of the Nck dSTORM size map, the indicated N-WASP construct protein was introduced through inlet 2 using the solution-exchange procedure described above. Assay-specific N-WASP constructs, total concentrations, and Cy3B labeling fractions are summarized in **Table S4**. Samples were incubated for 10 min at 26°C before imaging.

Single-molecule movies were acquired using Ring-TIRF illumination with the additional beam condenser in the excitation path. Cy3B-labeled proteins were imaged using the 568-nm laser at 100% instrument output, with an exposure time of 20 ms for 3,500 frames. Movies were localized and processed in Fiji/ImageJ using ThunderSTORM settings described above for Cy3B-labeled N-WASP. The drift-corrected and filtered N-WASP localizations were first rendered as a normalized Gaussian image at 16-fold magnification, corresponding to a reconstructed pixel size of 5 nm. This Gaussian-rendered N-WASP map was used as the reference for registration, and the corresponding Nck condensate mask was translated to align with it using the translation-only registration procedure described above. The original N-WASP localization coordinates were not transformed.

For binding-event quantification, localizations detected in consecutive frames and separated laterally by no more than 80 nm were treated as repeated detections from the same continuous binding episode and merged into a single binding event. This prevents a molecule that remained bound for multiple consecutive frames from being counted repeatedly. No intervening off-frames were allowed, and no maximum event duration was imposed. Thus, consecutive detections from one sustained binding episode were counted once, whereas detections separated by one or more frames without a localization were counted as distinct events. Persistent bright spots and obvious localization artifacts were excluded by visual inspection before binding events were counted. Exclusion was based solely on technical imaging or tracking artifacts. Quantitative analysis was restricted to a 60-s interval.

The merged binding events were rendered as a two-dimensional histogram with 5-nm pixels. Each registered Nck mask was enlarged by 10 reconstructed pixels to accommodate residual registration uncertainty and retain localizations near condensate boundaries. The raw integrated density of N-WASP within each expanded ROI was measured in Fiji/ImageJ. Because each count in the histogram represented one binding event, the resulting value was reported as the number of observed N-WASP binding events per minute for that condensate. Condensate size was always measured from the original, unexpanded Nck mask. Data from three independent experiments were pooled for each condition, and condensates were grouped by their characteristic diameters. Each condensate contributed one binding-frequency value to the size-dependent analysis. Within each condensate-size bin, the plotted value represents the mean of the condensate-level measurements. The 95% confidence intervals were estimated as the mean $\pm$ $1.96 \times$ SEM.

#### Comparison of fluorescence-based and kinetically calculated N-WASP occupancy

The amount of N-WASP associated with condensates (N-WASP occupancy) at equilibrium was measured directly by TIRF-SIM and independently estimated from single-molecule binding and dissociation kinetics (**Figure 4F and Figure S6**).

##### *N-WASP occupancy by fluorescence intensity measured by TIRF-SIM*

For the direct measurement, 100 nM fully Cy3B-labeled N-WASP was introduced through inlet 2 after acquisition of the Nck dSTORM size map. The sample was incubated for 10 min at 26°C before imaging. The N-WASP channel was acquired by TIRF-SIM and reconstructed using direct-SIM [74]. The TIRF-SIM image was used as the reference, and the corresponding Nck dSTORM map was registered to it using the translation-only procedure described above.

To account for the broader point-spread function of TIRF-SIM relative to dSTORM, each dSTORM-defined condensate ROI was expanded outward by approximately 104 nm for fluorescence measurement. This distance corresponds to the radius enclosing 95% of a circular two-dimensional Gaussian point-spread function, assuming a full width at half maximum of TIRF-SIM resolution at 100 nm. Local background was estimated as the median intensity within a 150-nm-wide annulus beginning 50 nm outside the expanded ROI. For each condensate, the local background was subtracted from every pixel within the expanded ROI, and the resulting intensities were integrated to obtain the total N-WASP fluorescence, $F_i$.

Condensates were excluded if the expanded ROI reached the image boundary, contained fewer than 50 pixels in the background annulus, or overlapped the expanded ROI of another condensate. Each retained condensate was assigned to a size bin according to its dSTORM-measured characteristic diameter. The direct fluorescence measurement for each size bin (b) was calculated as the mean of the background-subtracted integrated-fluorescence values within that bin:

$$F_{direct,b} = \frac{1}{N_b} \sum_{i=1}^{N_b} F_i$$

where $N_b$ is the number of condensates in that bin. To account for variation among fields of view, 10,000 datasets were generated in two steps. Each dataset contained the same number of fields as the original dataset, drawn at random with individual fields allowed to appear more than once. Condensates were then drawn in the same manner from each selected field and size bin. The 2.5th and 97.5th percentiles of the resulting mean fluorescence values were used as the 95% confidence limits.

##### *N-WASP occupancy by kinetic measurements*

An independent kinetic estimate of N-WASP occupancy was calculated from the binding-frequency and mean dwell-time measurements described above. Because these measurements were obtained from different condensates, they were not paired condensate by condensate. Instead, the mean observed binding frequency and mean dwell time were calculated independently within each size bin and then multiplied:

$$L_{calc,b} = \left(\frac{100}{60}\right) \times \overline{\lambda_{obs,b}} \times \overline{\tau_{obs,b}}$$

where $\overline{\lambda_{obs,b}}$ is the mean observed Cy3B–N-WASP binding frequency in events per minute within size bin (b), obtained from the analysis shown in Figure 4E, and $\overline{\tau_{obs,b}}$ is the mean dwell time in seconds within size bin (b), obtained from the analysis shown in Figure 4C. The factor of

100 corrects for the 1% fluorescent labeling fraction, and division by 60 converts the binding frequency from events per minute to events per second.

Confidence intervals for $L_{calc,b}$ were estimated from 10,000 independently generated pairs of binding-frequency and dwell-time datasets. Within each size bin, each generated dataset contained the same number of condensates as the corresponding original dataset, drawn at random with individual condensates allowed to appear more than once. The mean binding frequency and mean dwell time were calculated for each pair and combined using the equation above. The 2.5th and 97.5th percentiles of the resulting kinetic occupancy estimates were used as the 95% confidence limits.

For the comparison in Figure 4F, $F_{direct,b}$ and $L_{calc,b}$ were normalized separately to their respective reference bins centered at approximately 32 nm. This normalization was performed for each of the 10,000 generated datasets by dividing the value in every size bin by the reference-bin value from the same dataset. Variation in the reference-bin value was therefore included in the confidence intervals. The two normalized datasets were plotted at the observed mean condensate diameter of each bin and compared without interpolation.

#### Spatial distribution of N-WASP binding-event positions

The spatial distribution of N-WASP binding events was compared between small and large templated Nck condensates (**Figures S7A and S7B**). The N-WASP single-molecule movies and registered dSTORM condensate masks were obtained as described above. For this analysis, N-WASP localizations detected in consecutive frames and separated by no more than 15 nm were assigned to the same binding event. The first detected localization in each event was retained as its binding position and assigned to the corresponding Nck condensate.

For each condensate, the equivalent radius was calculated from its dSTORM-segmented area as $R_{\text{eq}} = \sqrt{A/\pi}$, where A is the condensate area. The radial position of each binding event was calculated relative to the condensate centroid and normalized by the equivalent radius:

$$r_{\text{norm}} = \frac{\sqrt{(x - x_c)^2 + (y - y_c)^2}}{R_{\text{eq}}}$$

where (x,y) is the binding-event position and $(x_c, y_c)$ is the condensate centroid. Only events with $r_{\text{norm}} \leq 1$ were included.

Condensates were classified as small or large using equivalent-diameter ($2*R_{eq}$) ranges of 35–50 nm and 75–77 nm, respectively. These ranges selected condensates below and above the recruitment transition while yielding comparable total numbers of binding events despite the uneven condensate-size distribution. For each binding event, the x- and y-coordinates relative to the condensate centroid were divided by $R_{\text{eq}}$. The normalized positions were pooled within each size group and rendered on a common coordinate grid to generate the radius-normalized binding-event maps. Radial profiles were extracted from these maps in Fiji/ImageJ using Clock Scan, which measured the mean image intensity around the condensate center as a function of normalized radial distance. Profiles were plotted from the condensate center to its equivalent-radius boundary.

#### Dual-color analysis of N-WASP co-detection

Dual-color N-WASP co-detection was measured on individual templated Nck condensates after N-WASP binding had equilibrated (**Figures 5A–C**). After acquisition of the Nck dSTORM size map, 50 nM Cy3B-labeled N-WASP and 50 nM Atto488-labeled N-WASP were introduced through inlet 2 using the solution-exchange procedure described above. Each N-WASP preparation was approximately 70% labeled, giving a total N-WASP concentration of 100 nM. The sample was incubated for 10 min at 26°C before imaging.

Atto488- and Cy3B-labeled N-WASP were imaged simultaneously on two cameras using the 488- and 568-nm lasers at 100% instrument output. The two cameras were triggered simultaneously at the start of each acquisition, with exposure times of 250 ms and 50 ms for the two channels, respectively. One pair of simultaneous images was acquired every 10 s, for a total of four image pairs. The Atto488 channel was first aligned to the Cy3B channel using the calibration-derived OMX parameters described above. The Cy3B channel was then used as the reference for translation-only registration of the Nck dSTORM map. Because the Atto488 channel had already been aligned to the Cy3B channel, the registered Nck mask could be applied directly to both N-WASP channels. ThunderSTORM was used to identify and localize discrete fluorescent spots in each raw image. The resulting coordinates were used only to determine whether a given condensate contained a detected molecule in each color, rather than classifying the condensate by an intensity threshold.

Each condensate in each image pair was treated as one observation. An observation was classified as Cy3B-positive or Atto488-positive when the condensate mask contained at least one localization in the corresponding channel. It was classified as dual-positive when both colors were detected in the same image pair. Because Cy3B and Atto488 were attached to separately prepared N-WASP populations, a dual-positive observation required the simultaneous presence of at least two N-WASP molecules (**Figure 5A**).

Condensates were grouped by their characteristic diameters. For each size bin (b), dual-color co-detection was calculated as

$$P_{dual,b} = \frac{N_{both,b}}{N_{any,b}}$$

where $N_{both,b}$ is the number of condensates in which both colors were detected at the same time point, and $N_{any,b}$ is the number in which at least one color was detected. Counts for $N_{both,b}$ and $N_{any,b}$ were summed across all analyzed fields of view from three independent experiments before the ratio was calculated. The 95% confidence intervals were calculated directly from these two counts using the Wilson method.

No numerical correction for the 70% labeling efficiency was applied to the experimental co-detection values. Incomplete labeling can cause a condensate containing multiple N-WASP molecules to appear single-positive; $P_{dual,b}$ therefore reports observed dual-color co-detection rather than the absolute frequency of multi-molecule occupancy. Labeling efficiency was incorporated into the microscope-like simulations described below by assigning each N-WASP molecule a probability of 0.35 of carrying Cy3B, 0.35 of carrying Atto488, and 0.30 of being unlabeled. The consequences of the two-color detection scheme and incomplete labeling for interpretation of the apparent co-detection transition are discussed in the Supplemental discussion.

##### Measurement of the spatial range sampled by condensate-bound N-WASP

To quantify the lateral spatial range sampled by individual condensate-bound N-WASP molecules and variants, we tracked sparsely labeled molecules and used the trajectory radius of gyration (Rg), defined as the root-mean-square distance of localizations in a trajectory from its mean position, as an operational measure of spatial sampling (**Figures 5D and 5E, Figures 6C, 6D, 6G, and 6H; and Figures 7C–E**). After acquisition of the Nck dSTORM size map, 20 nM total N-WASP protein (1% Cy3B-labeled) was introduced through inlet 2 using the solution-exchange procedure described above. The sample was incubated for 10 min at 26 °C before imaging. Cy3B-labeled molecules were imaged by Ring-TIRF using the 568-nm laser at 50% instrument output and an additional beam condenser in the excitation path to increase irradiance at the sample plane. Movies were acquired for 3,000 frames with an exposure time of 25 ms per frame. The first 200 frames were excluded to allow the microscope and sample to reach a stable imaging state.

Movies were processed as described above for Cy3B-labeled N-WASP. The drift-corrected localizations were rendered as a temporary Gaussian map with 5-nm pixels and used as the registration reference; the corresponding Nck dSTORM mask was translated into the N-WASP coordinate system using the translation-only procedure described above.

Localizations were linked only between consecutive frames using a custom, distance-gated one-to-one procedure. Candidate links were limited to localization pairs separated by no more than 100 nm. This cutoff was selected by repeating the tracking analysis with maximum linking distances from 20 to 150 nm. Median trajectory Rg increased as the linking distance was increased at smaller cutoffs and approached a plateau by 100 nm, changing by less than 2% between 100 and 150 nm. Trajectory recovery remained near maximal at 100 nm but decreased at larger linking distances as ambiguous assignments increased. At the 100-nm cutoff, 95% of accepted frame-to-frame displacements were below 66.7 nm.

A link was accepted only when the two localizations were each other’s sole candidate within this distance. If a localization had more than one candidate in an adjacent frame, the entire trajectory containing that ambiguous association was excluded from quantitative analysis. Localizations separated by one or more frames without a detection were treated as belonging to separate trajectories.

A track was assigned to a condensate only when its mean position fell within the corresponding segmented Nck mask. Analysis was restricted to condensates with equivalent diameters of at least 100 nm, solidity of at least 0.75 (excluding highly concave or perforated masks), principal-axis aspect ratios of no more than 2.5, and no contact with the image boundary. To minimize contributions from trajectories that could sample more than one condensate, the distance from the track mean position to the boundary of the nearest neighboring condensate was required to exceed the maximum radial extent of the track by at least 20 nm. Retained tracks were visually inspected, and trajectories associated with persistent bright spots or showing obvious localization or linking errors were excluded.

To limit the effects of prematurely truncated trajectories, the minimum trajectory length was evaluated by sensitivity analysis. Median trajectory Rg increased with minimum trajectory length and approached a plateau at approximately 10 localizations. Thus, only trajectories containing at least 10 localizations were retained for quantitative analysis. For each retained trajectory, all localizations in the trajectory were used to calculate

$$R_g = \sqrt{\frac{1}{N}\sum_{i=1}^{N}[(x_i - \bar{x})^2 + (y_i - \bar{y})^2]}$$

where N is the total number of localizations in the trajectory, $(x_i, y_i)$ is the position in frame (i), and $(\bar{x}, \bar{y})$ is the mean trajectory position. Distributions of trajectory Rg were displayed as violin plots with the median and interquartile range and as cumulative distributions of the same trajectories. Data from three independent experiments were combined. The indicated pairs of constructs were compared using two-sided Mann–Whitney U tests.

Cy3B was nonspecifically adsorbed to the glass surface as control. Because some adsorbed molecules remained mobile, stationary control trajectories were selected by MSD analysis. MSD values at time intervals of one to four frames, corresponding to 25 to 100 ms, were fitted as

$$\mathrm{MSD}(\tau) = \mathrm{intercept} + 4D_{\mathrm{app}}\tau$$

Tracks with $D_{\mathrm{app}} \leq 0.001\ \mu\mathrm{m}^2, \mathrm{s}^{-1}$ were retained. Fits with negative slopes were assigned $D_{\mathrm{app}} = 0$. Surface-immobilized Cy3B was analyzed using the same localization, linking, and $R_g$ calculation procedures.

For localization-probability maps, each retained full trajectory was centered at its mean position. Localizations were pooled by construct or control condition and binned onto a 100 nm by 100 nm field with 1-nm pixels. The resulting histogram was smoothed with a Gaussian kernel with a standard deviation of 1 nm. Each trajectory map was normalized to a total probability of one before averaging across trajectories, so that each trajectory contributed equal weight regardless of its length. The averaged probability map was normalized to a total probability of one. The circles indicate the radius enclosing 50% and 80% of the pooled localization probability.

#### Modeling N-WASP binding to finite condensates

The minimal random sequential adsorption (RSA) model was used for **Figures 5F–I, Figures S8B–D and Figure S9A**. An extension containing discrete, mobile Nck molecules was used for **Figures S9B–D**. Steady-state RSA occupancies were converted to the dual-color readout shown in **Figure 5K and Figures S9E and S9F**. The core–ring model was used to examine the effects of N-WASP length and charge in **Figure 7G and Figure 7F**. Model parameters are summarized in **Table S6**.

#### Dynamic random sequential adsorption model

A dynamic RSA model was implemented in Python to test whether finite condensate area and lateral exclusion of client molecules were sufficient to generate size-dependent binding and multi-molecule occupancy (**Figure S8A**). The Nck condensate surface was represented as a circular two-dimensional collector ($D_c$), and each bound N-WASP molecule was represented as a client with an effective lateral exclusion diameter ($D_e$). All spatial quantities were expressed relative to $D_e$, which was set to one, such that relative collector size was specified by the ratio as $D_c/D_e$. In the simulation, $D_c/D_e$ spanned from 0.25 to 8.

Client arrival attempts followed a Poisson process with rate:

$$\lambda(D_c/D_e) = \lambda_0 \frac{D_c}{D_e}$$

where $\lambda_0 = 52\ \text{s}^{-1}$ was the arrival-attempt rate at $D_c/D_e = 1$. Each attempted landing position was sampled independently and randomly over the area of the circular collector and considered as diffusion-limited disk capture.

Insertion at the sampled position was determined by overlap with the exclusion zones of already bound clients. For two clients separated by a center-to-center distance (d), the pairwise exclusion energy was

$$E_{\text{pair}}(d) = \begin{cases} E_e, & d < D_e \\ 0, & d \geq D_e \end{cases}$$

where $E_e = 7k_BT$. If an attempted client overlapped the exclusion zones of N bound clients, contributions from all overlapping neighbors were summed,

$$E_{\text{ins}} = \sum_j E_{\text{pair}}\left(d_j\right) = nE_e$$

and the insertion was accepted with probability

$$P_{\text{ins}} = \exp\left(-\frac{E_{\text{ins}}}{k_BT}\right)$$

An attempted insertion with no overlap was therefore accepted with probability one.

Collector-bound clients underwent two-dimensional Brownian motion with a lateral diffusion coefficient $D_{2\text{D}} = 0.0925\ D_e^2/\text{s}$. At each diffusion update, displacements in each direction were sampled from a Gaussian distribution with standard deviation $\sqrt{2D_{2\text{D}}\Delta t}$. Proposed displacements extending beyond the collector boundary were reflected back into the collector. Interactions between already bound clients were evaluated using the same pairwise exclusion energy as for insertion. For a client at position ($\mathbf{x}$), the local exclusion energy was

$$E(\mathbf{x}) = \sum_j E_{\text{pair}}\left(d_j\right)$$

where the sum was over all other bound clients. For a proposed displacement, the change in local exclusion energy was

$$\Delta E = E_{\text{new}} - E_{\text{old}}$$

Moves with $\Delta E \leq 0$ were accepted, whereas moves that increased overlap were accepted with probability

$$P_{\text{move}} = \exp\left(-\frac{\Delta E}{k_BT}\right)$$

Thus, bound clients could move freely into configurations of equal or lower exclusion energy, whereas motions that increased overlap with neighboring exclusion zones were disfavored.

Bound clients dissociated from the collector with a size-independent first-order rate constant $k_{\text{off}} = 1\ \text{s}^{-1}$. At each simulation step of duration $\Delta t$, the corresponding dissociation probability was

$$P_{\text{off}} = 1 - \exp(-k_{\text{off}} \Delta t)$$

Clients within a boundary layer of width $w_{\text{edge}} = 0.0385 D_e$ were subject to an additional first-order dissociation rate $k_{\text{edge}} = 0.2\ \text{s}^{-1}$, with probability

$$P_{\text{edge}} = 1 - \exp(-k_{\text{edge}} \Delta t)$$

The bulk and boundary-associated loss processes were applied independently, such that clients within the boundary layer experienced both processes.

Simulations were performed with a time step of 0.02 s and consisted of a 300-s equilibration period followed by a 60-s measurement window. One hundred independent simulations were performed for each relative collector size. Successful binding frequency was calculated from the number of accepted arrival events during the measurement window. Steady-state occupancy was calculated as the time-averaged number of bound clients, and multi-molecule occupancy was quantified as the fraction of the measurement window with $N \geq 2$ bound clients.

Model sensitivity was evaluated by independently varying the arrival-rate prefactor, bulk unbinding rate, boundary-layer width, and boundary-associated unbinding rate while holding the exclusion geometry and remaining parameters constant. The arrival-rate prefactor was varied relative to its baseline value, ($\lambda/\lambda_0$ = 0.01, 0.05, 0.25, 1.25, 6.25), where $\lambda_0 = 52\ \mathrm{s}^{-1}$. The bulk unbinding rate was varied as ($k_{\mathrm{off}}/k_{\mathrm{off},0}$ = 0.25, 0.5, 1, 2.5, 5), where $k_{\mathrm{off},0} = 1\ \mathrm{s}^{-1}$. Boundary-layer widths were ($w_{\mathrm{edge}}/D_e$ = 0, 0.0192, 0.0481, 0.0769, 0.1538). Boundary-associated unbinding was varied as ($k_{\mathrm{edge}}/k_{\mathrm{off},0}$ = 0, 0.2, 1, 2, 5).

#### Simulation of the dual-color microscope readout

To convert the underlying RSA occupancy into a readout directly comparable to the dual-color co-detection experiment, the RSA model was coupled to a simulated two-color imaging scheme (**Figure S9E**). The RSA trajectory was generated as described above, and labeling, photobleaching, and fluorescence detection were applied only to the simulated microscope readout and did not alter client binding, diffusion, or dissociation. During the final 60 s measurement window, the state of the collector was sampled every 0.1 s, yielding 600 simulated imaging frames per trajectory.

When a client successfully bound to the collector, it was randomly assigned as Cy3B-labeled, Atto488-labeled, or unlabeled. The experimental assay used a 1:1 mixture of two separately prepared N-WASP populations, each approximately 70% fluorescently labeled. The corresponding probabilities in the baseline simulation were therefore 0.35 for Cy3B, 0.35 for Atto488, and 0.30 for unlabeled clients. Fluorescent identity did not affect the physical behavior of the client.

Bound fluorescent clients could undergo irreversible photobleaching with a first-order rate constant ($k_{\mathrm{bleach}}$). At each simulation step of duration ($\Delta t$), the bleaching probability was $P_{bleach} = 1 - \exp(-k_{\mathrm{bleach}}\Delta t)$. Once bleached, a client remained bound and continued to participate in the RSA dynamics but was no longer detectable in subsequent simulated frames.

Photobleaching was absent $(k_{\text{bleach}} = 0)$ in the baseline simulation (**Figure 5K**) and was introduced only in sensitivity analyses (**Figure S9F**).

For each simulated frame, every labeled and unbleached molecule was detected independently with a probability ($P_{\text{det}}$) in its corresponding channel. The baseline simulation used ($P_{\text{det}} = 1$) for both channels. A frame was classified as Cy3B-positive if at least one Cy3B-labeled client was detected, Atto488-positive if at least one Atto488-labeled client was detected, and dual-positive if both conditions were satisfied in the same frame.

To match the experimental analysis, simulated dual-color co-detection was calculated only among frames in which at least one fluorescent channel was positive,

$$P_{dual} = \frac{N_{both}}{N_{any}}$$

where $N_{both}$ is the number of frames positive in both channels and $N_{any}$ is the number positive in either or both channels. Thus, the simulated quantity corresponds directly to the experimentally measured fraction of N-WASP-positive condensate observations showing both colors in Figures 5A–C.

One hundred independent simulations were performed for each relative collector size. Sensitivity of the simulated microscope readout was evaluated by independently varying labeling efficiency, fluorescence-detection efficiency, and photobleaching rate while holding the underlying RSA parameters constant. The labeling efficiency of each separately prepared fluorescent N-WASP population was varied from 1.0 to 0.4; because the two populations were mixed 1:1, these values corresponded to probabilities of 0.50, 0.40, 0.30, and 0.20, respectively, for assignment to each fluorescent channel. Detection efficiency was varied as ($P_{\text{det}} = 1.0$, 0.8, 0.6, 0.4), and the photobleaching rate was varied as ($k_{\text{bleach}} = 0$, 1, 2, 4 $s^{-1}$).

#### RSA model with finite, mobile Nck

To test whether the size-dependent transition persisted when the continuous collector was replaced by explicit scaffold molecules, we extended the minimal RSA model to contain finite, mobile Nck molecules (**Figures S9B–D**). The client-client exclusion diameter and pairwise exclusion potential, arrival-rate scaling, client diffusion coefficient, and effective molecular dissociation rate were retained from the minimal RSA model. The principal modification was that the collector now contained discrete Nck molecules at fixed areal density, and successful client binding required access to an available Nck binding site.

The number of Nck molecules in a collector of diameter $D_c$ was set by a constant areal density:

$$N_{\mathrm{Nck}} = \mathrm{round}\left[\rho_{\mathrm{Nck}}\pi\left(\frac{D_c}{2}\right)^2\right]$$

where $\rho_{\mathrm{Nck}} = 27.04\ D_e^{-2}$. This density was chosen to correspond approximately to the design-predicted Nck areal density of the templated condensates when expressed on the experimental length scale. Each Nck molecule was represented as a finite disk with effective hard-core radius $r_{\mathrm{Nck}} = 0.0481D_e$. In addition to hard-core exclusion, Nck molecules experienced a weak short-range attraction extending a distance $w_{\mathrm{Nck}} = 0.0385D_e$ beyond hard-core contact. Thus, for two Nck molecules separated by a center-to-center distance (d), the interaction energy was

$$E_{\mathrm{Nck}}(d) = \begin{cases} \infty, & d < 2r_{\mathrm{Nck}} \\ -\varepsilon_{\mathrm{Nck}}, & 2r_{\mathrm{Nck}} \leq d < 2r_{\mathrm{Nck}} + w_{\mathrm{Nck}} \\ 0, & d \geq 2r_{\mathrm{Nck}} + w_{\mathrm{Nck}} \end{cases}$$

where $r_{\text{Nck}}$ is the effective hard-core radius of an Nck molecule, $w_{\text{Nck}}$ is the additional range of the short-range Nck–Nck attraction, and $\varepsilon_{\text{Nck}} = 1k_BT$ is the attraction depth. Initial Nck positions were sampled within the circular collector without hard-core overlap and relaxed for 20 Monte Carlo sweeps using the same Nck-Nck interaction potential before the dynamic simulation.

Nck molecules underwent two-dimensional Brownian motion within the collector with diffusion coefficient ($D_{\text{Nck}} = 0.1849\ D_e^2/s$). Nck diffusion was advanced in 0.002 s substeps, and proposed displacements that crossed the collector boundary were reflected back into the collector. For each proposed displacement, the Nck-Nck interaction energy was calculated before and after the move. If the moving Nck carried a bound client, the corresponding change in client–client exclusion energy was also included. The total energy change was

$$\Delta E = E_{\text{new}} - E_{\text{old}}$$

Moves with ($\Delta E \leq 0$) were accepted, whereas moves that increased the total interaction energy were accepted with probability

$$P_{\text{move}} = \exp\left(-\frac{\Delta E}{k_BT}\right)$$

Thus, Nck molecules remained laterally mobile while preserving both their weak Nck-Nck interactions and the client–client exclusion energetics of the minimal RSA model.

Client arrival attempts followed the same diameter-scaled Poisson process as in the minimal RSA model:

$$\lambda\left(\frac{D_c}{D_e}\right) = \lambda_0 \frac{D_c}{D_e}$$

where ($\lambda_0 = 52 \text{ s}^{-1}$) was the total arrival-attempt rate at ($D_c/D_e = 1$). Each attempted landing position was sampled uniformly at random over the entire collector area.

Unlike the continuous-collector model, however, an attempted arrival could bind only if at least one Nck molecule with an available SH3 binding site was within ($r_{\text{bind}} = 0.1923D_e$) of the sampled landing position. Each Nck contained three available SH3 sites. If multiple sites were accessible, one was selected at random. The attempted client was then subjected to the same client–client exclusion test used in the minimal RSA model, with exclusion diameter $D_e$ and exclusion barrier $7k_BT$. Thus, successful binding required both an accessible Nck binding site and acceptance by the client-exclusion criterion.

Each accepted client formed a single effective attachment to one Nck molecule. Bound clients underwent lateral diffusion with ($D_{2\text{D}} = 0.0925D_e^2/s$). Client-client exclusion during diffusion was evaluated using the same energy function as in the minimal RSA model. A client remained tethered within $r_{\text{bind}}$ of its Nck anchor; if a proposed displacement moved it beyond this range, the client could transfer to another Nck molecule with an available binding site within reach. Nck molecules did not exchange with an external pool, so their total number remained fixed throughout each simulation. Clients dissociated with a size-independent first-order rate constant ($k_{\text{off}} = 1 \text{ s}^{-1}$).

Collector diameters spanned $D_c/D_e$ from 0.308 to 4.92 using 30 logarithmically spaced sizes. Each simulation consisted of a 300-s equilibration period followed by a 60-s measurement window. For each collector size, 20 independently generated Nck configurations were simulated, with five independent kinetic trajectories per configuration. Kinetic replicates were first averaged within each Nck configuration, and statistics were then calculated across the independent Nck configurations. Binding frequency, mean occupancy, and the fraction of time with $(N \geq 2)$ bound clients were calculated as described for the minimal RSA model.

#### Core-ring RSA modeling of N-WASP length and charge

To test whether changes in the spatial range and strength of client exclusion could account for the distinct effects of N-WASP tail length and charge, the minimal RSA model was extended to a core-ring representation (**Figure 7G and Figure 7F**). All stochastic binding, lateral diffusion, dissociation, boundary, and analysis rules were unchanged from the minimal RSA model described above. The modification was restricted to the client-client exclusion potential. Spatial quantities in this model were expressed relative to a fixed inner-core diameter, $(D_{\text{core}})$, which was set to one.

Each bound client was represented by a fixed inner exclusion core of diameter $(D_{\text{core}})$ surrounded by an outer exclusion ring of radial thickness $(w_{\text{ring}})$. For two clients separated by a center-to-center distance (d), the pairwise exclusion energy was

$$E_{\text{pair}}(d) = \begin{cases} E_{core}, & d < D_{core} \\ E_{ring}, & D_{\text{core}} \leq d < D_{\text{core}} + 2w_{\text{ring}} \\ 0, & d \geq D_{\text{core}} + 2w_{\text{ring}} \end{cases}$$

where $E_{\text{core}}$ is the inner-core exclusion barrier and $E_{\text{ring}}$ is the outer-ring exclusion barrier. The factor of two in the outer cutoff reflects the radial ring thickness contributed by each of the two interacting clients.

The inner-core barrier was fixed at $E_{\text{core}} = 7k_BT$. To model changes in exclusion range associated with N-WASP tail length, $w_{\text{ring}}/D_{\text{core}}$ was varied through 0, 0.125, 0.25, and 0.5 while $E_{\text{ring}}$ was held at $3k_BT$. To model changes in exclusion strength associated with tail charge, $E_{\text{ring}}$ was varied through 2, 3, 4, and 7 $k_BT$ while $w_{\text{ring}}/D_{\text{core}}$ was held at 0.375. The inner-core geometry and barrier were unchanged in both scans.

Collector diameters were logarithmically distributed over $D_c/D_{\text{core}} = 0.4$ to 6.4 using 50 size points. Client arrival attempts followed the same diameter-scaled Poisson process as in the minimal RSA model, expressed in the new spatial coordinates as

$$\lambda(D_c/D_{core}) = \lambda_0 \frac{D_c}{D_{\text{core}}}$$

where ($\lambda_0 = 40\ \text{s}^{-1}$) was the total arrival-attempt rate for a collector with $\text{D}_{\text{c}}/\text{D}_{\text{core}} = 1$. Each attempted landing position was sampled uniformly at random over the entire collector area. The lateral diffusion coefficient was $0.15625, D_{\text{core}}^2/s$, the bulk dissociation rate was $1\ \text{s}^{-1}$, and clients within $0.05D_{\text{core}}$ of the collector boundary experienced an additional dissociation rate of $0.2\ \text{s}^{-1}$. These values correspond to the same parameters used in the underlying RSA framework after expressing spatial quantities relative to $D_{\text{core}}$.

Simulations were performed with a time step of 0.001 s and consisted of a 300-s equilibration period followed by a 60-s measurement window. One hundred independent simulations were performed for each collector size and parameter condition. Successful binding frequency, steady-state occupancy, and the fraction of time with multi-molecule occupancy were calculated as described for the minimal RSA model.

#### Computational and quantitative analyses

This section describes the computational and quantitative analyses used in this study, including characterization of N-WASP sequence features (**Figures S10A–C**) and extraction of transition position and sharpness from size-dependent recruitment curves (**Figures 6F, 6J, and 7A**).

#### Sequence-based analysis of N-WASP-derived proteins

Per-residue intrinsic-disorder propensity was predicted from amino acid sequence using AIUPred v2 (version 1.2.2; https://iupred.elte.hu/) in the “AIUPred – Only disorder” mode with default smoothing. The default smoothing applies a Savitzky–Golay filter with an 11-residue window and a fifth-order polynomial. Windowed net-charge profiles were calculated using Protein-Sol (https://protein-sol.manchester.ac.uk/) over a sliding, overlapping 21-residue window. The charge score at each position was calculated as the net charge per residue within the window, $[N(K) + N(R) - N(D) - N(E)]/21$. The total net charge of each engineered tail reported in Figure 6B was calculated from its amino acid sequence as $N(K) + N(R) - N(D) - N(E)$.

#### Quantification of transition size and sharpness

Transition-size and sharpness analyses were performed using the same binned values shown in Figures 6E and 6I without additional rebinning. Size-dependent binding-frequency curves were analyzed in log–log space using custom Python scripts. Condensate diameter $D_i$ and mean binding frequency $F_i$ for each size bin were transformed as

$$u_i = \log_{10} D_i$$

$$v_i = \log_{10} F_i$$

**Transition size**. Transition size was determined by segmented linear regression. Each curve was split at every measured position that retained at least three size bins on each side, and the two regions were fitted independently as

$$v = a_1 + b_1 u$$

and

$$v = a_2 + b_2 u$$

The split that minimized the summed weighted residual error of the two regressions was selected. No fixed condensate-diameter range was imposed. The transition position $u_t$ was defined as the intersection of the two fitted lines,

$$u_t = \frac{a_2 - a_1}{b_1 - b_2}$$

and the corresponding transition size was

$$D_t = 10^{u_t}$$

**Transition sharpness**. Transition sharpness was quantified from how rapidly the local log–log slope changed through the transition. Direct numerical differentiation of slopes calculated from adjacent size bins would strongly amplify bin-to-bin measurement noise. We therefore estimated a smooth local slope profile,

$$s(u) = \frac{dv}{du}$$

using local linear regression. At each position, nearby measurements contributed more strongly than distant measurements according to a Gaussian distance weighting, while retaining the measurement-uncertainty weighting described below. The Gaussian weighting therefore provided a smooth estimate of local slope without directly differencing adjacent noisy measurements. The local regression was evaluated on a 400-point grid in u, with a Gaussian bandwidth of 0.12 $\log_{10}$ units.

To identify the central region over which the change in slope was evaluated without imposing an arbitrary diameter window, the local slope profile was normalized between the fitted pre-transition slope $b_1$ to the post-transition slope $b_2$,

$$p(u) = \frac{s(u) - b_1}{b_2 - b_1}$$

The normalized profile was constrained to progress from 0 to 1, suppressing small reversals arising from measurement noise. The positions at which this progression reached 10% and 90% defined $u_{10}$ and $u_{90}$, respectively. These values were used only to delimit the central transition region; they did not themselves contribute to the sharpness value.

Transition sharpness was then defined as the maximum absolute rate of change of the local slope within this interval,

$$TSI = \max_{u_{10} \le u \le u_{90}} \left| \frac{ds(u)}{du} \right|$$

The derivative was evaluated numerically on the same 400-point grid. Larger TSI values therefore indicate a more rapid change in slope and a sharper size-dependent transition.

**Propagation of measurement uncertainty**. The weighted fits described above incorporated the uncertainty of the measured mean binding frequency in each size bin. The standard error was calculated as

$$SE_i = \frac{SD_i}{\sqrt{N_i}}$$

where $N_i$ is the number of condensates contributing to bin i. Because the analysis was performed after transforming binding frequency to $v_i = \log_{10} F_i$, its uncertainty was approximated by first-order error propagation,

$$\sigma_{v,i} \approx \frac{SE_i}{F_i \ln(10)}$$

The regressions and local slope estimates were then weighted by the inverse variance,

$$w_i = \frac{1}{\sigma_{v,i}^2}$$

such that measurements with smaller propagated uncertainty contributed more strongly to the fits.

**Confidence intervals**. Uncertainty in transition size and TSI was estimated by parametric bootstrap resampling. For each of 5,000 iterations, the mean binding frequency in each size bin was independently sampled according to its measured standard error,

$$F_i^* \sim \mathcal{N}(F_i, SE_i^2)$$

and the complete transition-size and sharpness analyses were repeated. Parameter values shown in the figures were obtained from the observed data, and error bars indicate the 2.5th and 97.5th percentiles of the bootstrap estimates.

For transition-size estimates, rare bootstrap iterations in which the two fitted lines were nearly parallel could produce an intersection far outside the range supported by the measured data. Such intersections were treated as non-identifiable rather than as extreme transition sizes. The data-supported range was defined using the same requirement of at least three measured size bins on either side of a possible transition. Non-identifiable intersections were excluded from transition-size confidence intervals. The corresponding TSI estimates were retained because TSI was determined independently from the local-slope profile.

**Pairwise comparisons**. Pairwise differences in transition size and TSI were evaluated using two-sided centered parametric-bootstrap tests. In other words, the test asked whether the observed difference between two constructs was larger than the difference expected from their measurement uncertainties alone. For each construct, bootstrap estimates were centered on the parameter value obtained from the observed data, yielding the distribution of estimation error expected from measurement uncertainty. For each pair of constructs, differences between these centered bootstrap errors were used as the null distribution for the between-construct difference. The P value was calculated as the fraction of null differences whose absolute magnitude was at least as large as the observed difference. Comparisons were made between adjacent constructs within each perturbation series. Bootstrap iteration number was used only to approximate the sampling distribution and was not treated as an experimental sample size.

#### Analysis, software, and reproducibility

Statistical tests, summary statistics, confidence intervals, and analysis procedures specific to individual measurements are described in the corresponding Methods sections and figure legends. Sample sizes and the units represented by n are provided in the corresponding figures, figure legends, and source data. Image processing, and quantitative-analysis software are specified in the corresponding Methods sections. Statistical analyses were performed using GraphPad Prism and Python. OpenAI ChatGPT 6 was used to assist with code development and debugging. All AI-assisted text and code were reviewed and revised by the authors, and all code was independently tested.

22. Kelley FM, Ani A, Pinlac EG, Linders B, Favetta B, Barai M, Ma Y, Singh A, Dignon GL, Gu Y, Schuster BS. Controlled and orthogonal partitioning of large particles into

biomolecular condensates. Nat Commun. 2025;16(1):3521. Epub 20250414. doi: 10.1038/s41467-025-58900-5. PubMed PMID: 40229261; PMCID: PMC11997106.

46. Padrick SB, Cheng HC, Ismail AM, Panchal SC, Doolittle LK, Kim S, Skehan BM, Umetani J, Brautigam CA, Leong JM, Rosen MK. Hierarchical regulation of WASP/WAVE

proteins. Mol Cell. 2008;32(3):426–38. doi: 10.1016/j.molcel.2008.10.012. PubMed PMID: 18995840; PMCID: PMC2680354.
